# The small RNA GssA and its encoded microprotein GssP constitute a regulatory module controlling biofilm formation in *Pseudomonas aeruginosa*

**DOI:** 10.64898/2026.12.10.772878

**Authors:** Tarcisio Brignoli, Eloise Mastrangelo, Giovanni Bertoni, Silvia Ferrara

## Abstract

Small regulatory RNAs (sRNAs) are central regulators of bacterial adaptation, yet the prevalence and significance of dual-function sRNAs combining base-pairing and protein-coding activities remain poorly understood. Here, we show that the *Pseudomonas aeruginosa* sRNA GssA is a dual-function sRNA encoding GssP, a 34-amino-acid microprotein. GssP production is controlled by multiple regulatory inputs, including the second messenger c-di-GMP, which stimulates translation and accounts for elevated expression in biofilm-grown cells. Moreover, interaction of the GssA 5′ untranslated region with the target *ptxR* mRNA relieves translational inhibition and promotes GssP synthesis, revealing an unexpected interplay between target recognition and microprotein production. We further show that GssP expression increases in the absence of the RNA chaperone Hfq, uncovering a previously unrecognized role for Hfq as a translational repressor of protein-coding sRNAs. Genetic uncoupling of base-pairing and coding activities demonstrated that GssP negatively regulates GssA accumulation, establishing a feedback loop between the microprotein and its encoding transcript. Finally, GssA and GssP act cooperatively to promote biofilm formation. Together, these findings establish GssA-GssP as an integrated regulatory module with mechanistically coupled RNA- and protein-mediated activities, expanding our understanding of how dual-function sRNAs coordinate bacterial adaptation to biofilms.

## Introduction

Successful bacterial adaptation to changing environmental cues depends on sophisticated multilayered regulatory circuits that coordinate responses at the transcriptional, post-transcriptional, and post-translational levels^1^. Regulatory RNA molecules, particularly small RNAs (sRNAs), constitute key components of these networks^2–5^. Their regulatory influence extends to processes central to bacteria-host interaction, including virulence and antibiotic resistance^6^. Bacterial sRNAs represent a heterogeneous group that varies in both size, generally between 40 and 300 nucleotides, and structure. Most sRNAs regulate gene expression through base-pairing interactions with target mRNAs, affecting mRNA translation and/or stability. Many base-pairing sRNAs depend on RNA chaperones, including Hfq and ProQ^7^, which influence sRNA stability and facilitate sRNA-mRNA interactions. Additional sRNA-mediated regulatory mechanisms include interactions with RNA-binding proteins (RBPs), through sequestration or recruitment to specific targets, as well as modulation of transcription elongation and termination processes. A small subgroup of sRNAs includes small open reading frames (smORFs) that are translated into microproteins of ≤50 amino acids^8–12^. Because these sRNAs combine regulatory activity through RNA-mediated base pairing with protein-coding capacity, they are commonly referred to as dual-function sRNAs. While some dual-function sRNAs coordinate their RNA- and protein-mediated activities within a common pathway, others perform these functions in distinct cellular contexts. Well-characterized examples of dual-function sRNAs that act within the same pathway include the microprotein/sRNA pairs SgrT/SgrS^13–15^, AzuC/AzuR^16,17^, and SpfP/Spot 42 ^18,19^ in *Escherichia coli*, as well as VcdP/VcdR^20,21^ in *Vibrio cholerae*, all of which contribute to the regulation of carbon metabolism. An important question arising from the study of these dual-function sRNAs is whether their protein-coding and base-pairing activities compete with one another and, if so, whether their competition is regulatory^9^. Translation-associated ribosome occupancy may impede sRNA-mRNA base pairing as well as the binding of RBPs that mediate these interactions. Reciprocally, sRNA-mRNA base pairing events and/or RBPs may affect translation of the smORF within the sRNA. Although the regions involved in base pairing and protein coding are separate for SgrT/SgrS and VcdP/VcdR, smORFs and regions of base pairing overlap in AzuC/AzuR and SpfP/Spot 42. In AzuC/AzuR, impaired AzuC translation enhances AzuR base-pairing activity, whereas overexpression of AzuR target mRNAs reduces AzuC translation^19^. These findings indicate functional competition between protein-coding and mRNA base-pairing activities, suggesting that their balance may have physiological significance. Furthermore, AzuC translation is repressed under anaerobic conditions by the Hfq-dependent sRNA FnrS, which base pairs in the proximity of the AzuC ribosome binding site^19^. The observation that AzuC levels are higher in *hfq*-deficient than *fnrS*-deficient cells suggests that a broader network of Hfq-dependent sRNAs regulates AzuC translation^19^. Together, these findings highlight the multilayered control that can govern dual-function RNAs.

Despite the large number of identified sRNAs, only a small fraction were shown to be dual-function sRNAs^12^. This likely reflects both the small size of the encoded proteins, which often fall below the conventional thresholds used for genome annotation, and the challenges associated with identifying proteins of small size using genetic and proteomic approaches^9,11,22^. As a result, dual-function sRNAs are presumably underrepresented in current datasets, and multifunctional RNAs may constitute a far more widespread component of bacterial regulatory networks than is presently recognized^3^. Recent advances in ribosome profiling, comparative genomics, proteogenomics, and computational gene prediction are expected to accelerate the discovery of dual-function sRNAs and expand their investigation across a broader phylogenetic range of bacteria^3,22^. Consistent with this notion, dual-function sRNAs have thus far been identified and functionally characterized in only a limited number of species. Among Gram-negative bacteria, examples include the aforementioned *E. coli* and *V. cholerae*, as well as *Sinorhizobium meliloti*, whereas examples described in Gram-positive bacteria are restricted to species such as *Bacillus subtilis*, *Streptococcus pyogenes*, and *Staphylococcus aureus*. Notably, a substantial knowledge gap remains in *Pseudomonas aeruginosa*, a key model organism for bacterial pathogenesis and RNA-mediated regulation. To date, only one dual-function sRNA, PhrS, has been reported^23,24^. PhrS promotes production of the *Pseudomonas* quinolone signal (PQS) by indirectly activating translation of *pqsR*, encoding the quorum-sensing regulator PqsR (MvfR), and by repressing synthesis of the anthranilate catabolism regulator AntR^23,25^. The 37-amino-acid microprotein PhrS-P, encoded by PhrS, was recently shown to enhance *P. aeruginosa* fitness during aminoglycoside exposure, a function distinct from the known regulatory activities of PhrS^26^.

*Pseudomonas aeruginosa* is an important opportunistic pathogen responsible for severe acute and chronic infections in vulnerable patient populations^27,28^ and a well-established model for studying bacterial adaptation, survival, and persistence^29,30^. Its ability to thrive in diverse ecological and host environments is supported by a large open pangenome^31^ and by multilayered regulatory mechanisms operating at the transcriptional, post-transcriptional, and post-translational levels^32–34^. In response to changing environmental conditions and host-derived signals, these regulatory systems coordinate gene expression programs associated with fitness, adaptability, and pathogenicity. Furthermore, emerging evidence suggests that lineage-specific differences in regulatory network architecture contribute to the phenotypic diversification observed among the three major *P. aeruginosa* lineages^31,35^, represented by the reference laboratory strains PAO1 and PA14^36^, and P7^37^, respectively.

As in many bacterial species, cyclic di-GMP (c-di-GMP)-dependent signaling networks play a central role in *P. aeruginosa* by coupling external cues to physiological adaptation, thereby regulating lifestyle transitions and stress responses^38,39^. Within this highly interconnected regulatory framework, c-di-GMP controls a broad range of cellular processes and interfaces extensively with other signaling pathways^40^. A major contributor to the pathogenic success of *P. aeruginosa* is its remarkable capacity to form biofilm^41^. Although c-di-GMP influences numerous bacterial functions, it is best known for regulating the transition from planktonic growth to the sessile biofilm lifestyle^42,43^. Low intracellular c-di-GMP concentrations favor the planktonic state, whereas elevated levels promote biofilm development, accompanied by extensive physiological reprogramming, including extracellular matrix production and broad metabolic remodeling^41,44^.

Our previous work identified the sRNA GssA in *P. aeruginosa* PA14 as a central regulator that represses key host adaptation and virulence-associated functions, including pyocyanin production, glucose utilization, and exotoxin A secretion^45^. GssA expression responds to diverse environmental inputs and appears to be governed by a complex regulatory architecture involving multiple transcription factors and Hfq. GssA is differentially expressed between planktonic and biofilm-grown cells, suggesting a role in biofilm-associated adaptation. Furthermore, GssA modulates the expression of both Hfq and the Hfq-sequestering sRNA CrcZ, indicating its potential to influence the broader Hfq-dependent regulatory networks^46^.

In this study, we establish GssA as an experimentally validated dual-function sRNA in *P. aeruginosa* and identify GssP, a functional 34-amino-acid microprotein encoded within the GssA transcript. We show that GssP production is controlled by multiple regulatory inputs, including intracellular c-di-GMP levels, which strongly stimulate translation and contribute to its elevated expression in biofilm-grown cells. We further demonstrate that the 5′ untranslated region (5′-UTR) of GssA acts as a determinant of GssP expression. While the 5′-UTR intrinsically represses translation, its interaction with the *ptxR* mRNA relieves this inhibition and promotes GssP synthesis in biofilm-grown cells. This finding reveals a previously undescribed mode of communication between the RNA and protein outputs of a dual-function sRNA, demonstrating that target recognition by an sRNA can directly influence translation of its embedded protein even when the base-pairing and coding determinants are spatially distinct. We also show that GssP expression increases in the absence of Hfq, revealing an additional interplay between GssA and Hfq, and pointing to a previously unappreciated role of Hfq as a translational repressor of protein-coding sRNAs.

To dissect the contributions of the RNA and protein outputs, we genetically uncoupled the base-pairing and coding functions of GssA. These analyses revealed that GssP negatively regulates GssA accumulation, establishing a feedback loop between the microprotein and its encoding transcript. GssP also represses *hfq* mRNA abundance, further linking the two regulatory outputs. Finally, we demonstrate that GssA and GssP act together to promote biofilm formation. Collectively, our findings identify the GssP/GssA pair as an integrated regulatory module that combines RNA- and protein-mediated functions to coordinate adaptation to the biofilm lifestyle. More broadly, this work expands current understanding of dual-function sRNAs as multifunctional regulatory platforms and highlights the emerging contribution of microproteins to the architecture of complex bacterial regulatory networks^8,10^.

## Results

### The small RNA GssA encodes the 34-amino-acid microprotein GssP

The *gssA* locus in *P. aeruginosa* PA14 exhibited extensive sequence conservation, sharing 100% nucleotide identity across 33 *P. aeruginosa* genomes and 72–98% identity with 17 genomes from diverse *Pseudomonas* species (Fig. S1; Table S1). This level of conservation suggested selective pressure to maintain functional features, including protein-coding regions and translational regulatory elements. To investigate this, we searched for small open reading frames (smORFs) and identified a highly conserved 34-codon smORF within the locus (Fig. S1). This smORF is preceded by a canonical Shine-Dalgarno (SD)-like sequence (GGAGAA) located seven nucleotides upstream of the ATG start codon and terminates with a TAA stop codon. A high level of conservation was also observed at the protein level, with amino acid alignments revealing 21 invariant residues among orthologous sequences (Fig. S2). Together, these observations strongly indicated that the locus encodes a functional microprotein, which we designated GssP (GssA microProtein).

The identification of the GssP-encoding smORF extending from positions 110 to 214 within the 249-nt GssA transcript suggested that GssA may represent a dual-function RNA, acting both as a regulatory sRNA and as a small mRNA with the smORF flanked by a 109-nt 5′-UTR and a 34-nt 3′-UTR (Fig. 1A, B). To experimentally assess the protein-coding potential of GssA, we generated an in-frame (IF) translational fusion construct, GssA 15nt IF::*sfGFP* (Fig. 1B), encompassing the 15 nucleotides upstream of the predicted translation initiation codon, including the putative SD sequence, the ATG start codon, and the first 20 codons of the smORF fused to the *sfGFP* gene. An out-of-frame (OF) counterpart, GssA 15nt OF::sfGFP (Fig. 1B), was obtained through deletion of a single nucleotide within the twentieth codon of the smORF, thereby abolishing frame continuity between the smORF and *sfGFP* reporter. Following the approach described in our previous work^45^, we evaluated the IF and OF constructs in PA14 cells grown either planktonically in shaken liquid medium (LSha) or as colony biofilms (CBio) on agar, a growth mode that recapitulates many key biofilm-associated phenotypes^47^. As shown in Fig. 2A, cells harboring the IF construct exhibited substantially higher fluorescence than cells carrying the empty-vector control under both growth conditions. In contrast, the OF construct displayed an approximately 80% reduction in fluorescence, supporting the ability of the predicted SD sequence and ATG start codon to drive translation of the smORF. To further examine the translation of the smORF under native regulatory control, we investigated the contribution of upstream sequences by constructing a reporter fusion (GssA::*sfGFP*; Fig. 1B) to the twentieth smORF codon with *sfGFP* as above, but incorporating the entire 109-nt 5′-UTR. This plasmid construct also yielded higher fluorescence compared to the empty vector. However, expression levels were consistently lower than those observed for the 15-nt IF fusion (Fig. 2A), suggesting that sequences located upstream of the proximal SD region exert a repressive effect on translation. Collectively, these findings provided strong evidence that the predicted smORF within GssA is translated into the GssP microprotein. Although a minimal 15-nt region is sufficient to support efficient translation, the full-length 5′-UTR imposes an additional level of regulation that limits smORF translation.

**Fig. 1.**
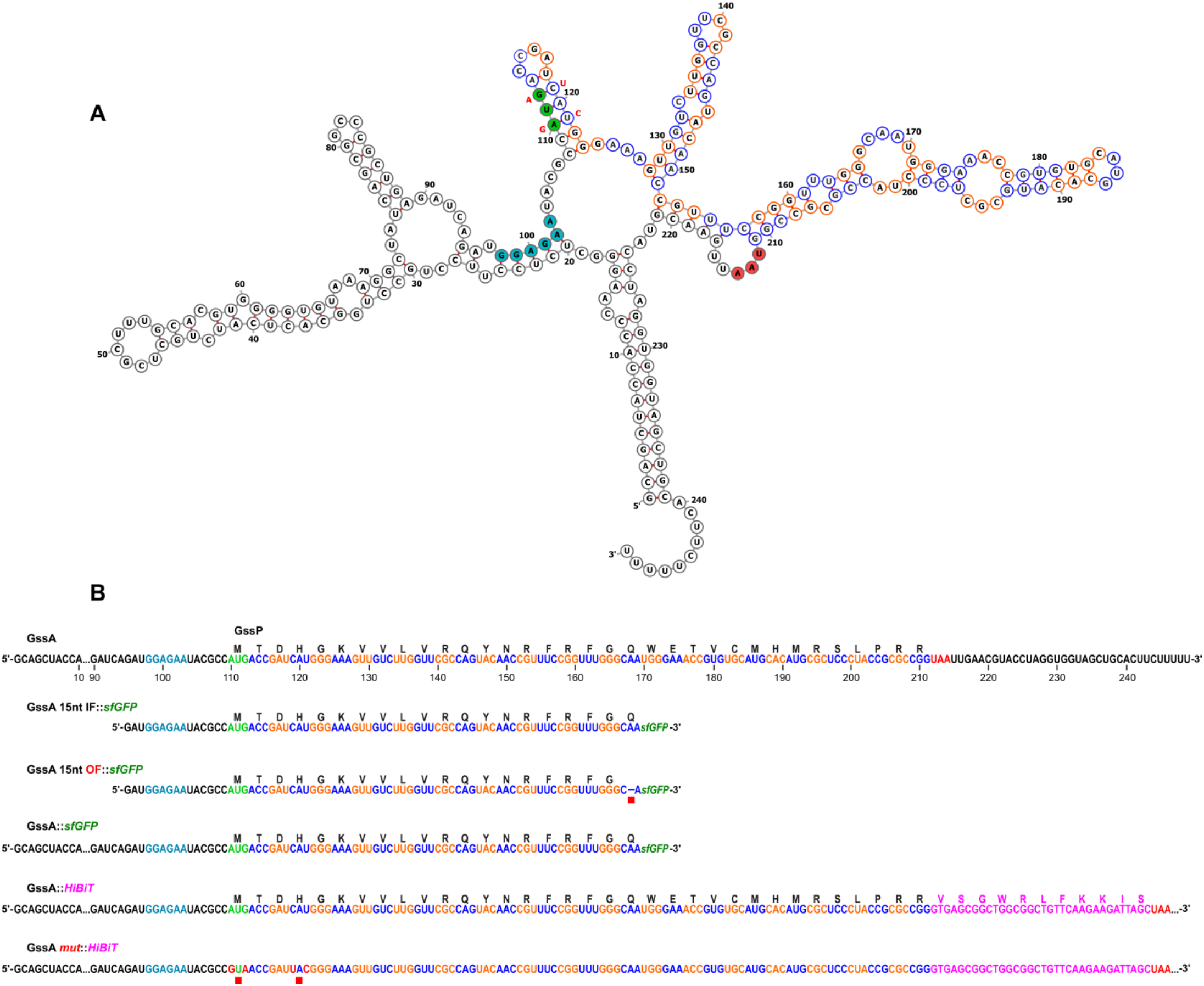
GssA includes a small ORF encoding the GssP microprotein. **A** Predicted secondary structure of GssA highlighting the sequence elements required for GssP translation. The Shine–Dalgarno sequence is shown in light blue, the ATG start codon in green, and the TAA stop codon in red. Nucleotides corresponding to the GssP coding sequence are grouped into codons and represented in triplets of blue and orange circles. Nucleotides within the 5’- and 3’-UTRs are shown in grey circles. The nucleotide substitutions introduced to generate the GssA *mut* variant (AUG→GUA in the start codon, and the compensatory CAU→UAC) are indicated in red. **B** Linear representation of the GssA sequence showing the same features and colour scheme as in A. The amino acid sequence of GssP is indicated above the corresponding codons. The full-length GssA sequence is aligned with the translational fusion constructs used in this study, using the same color code and with the *sfGFP* and HiBiT sequences indicated in green and purple, respectively. The single-nucleotide deletion generating the out-of-frame fusion in the GssA 15nt OF::*sfGFP* construct, as well as the AUG→GUA start codon and the compensatory CAU→UAC substitutions in the GssA *mut*::*HiBiT* construct, are indicated by red squares.

**Fig. 2.**
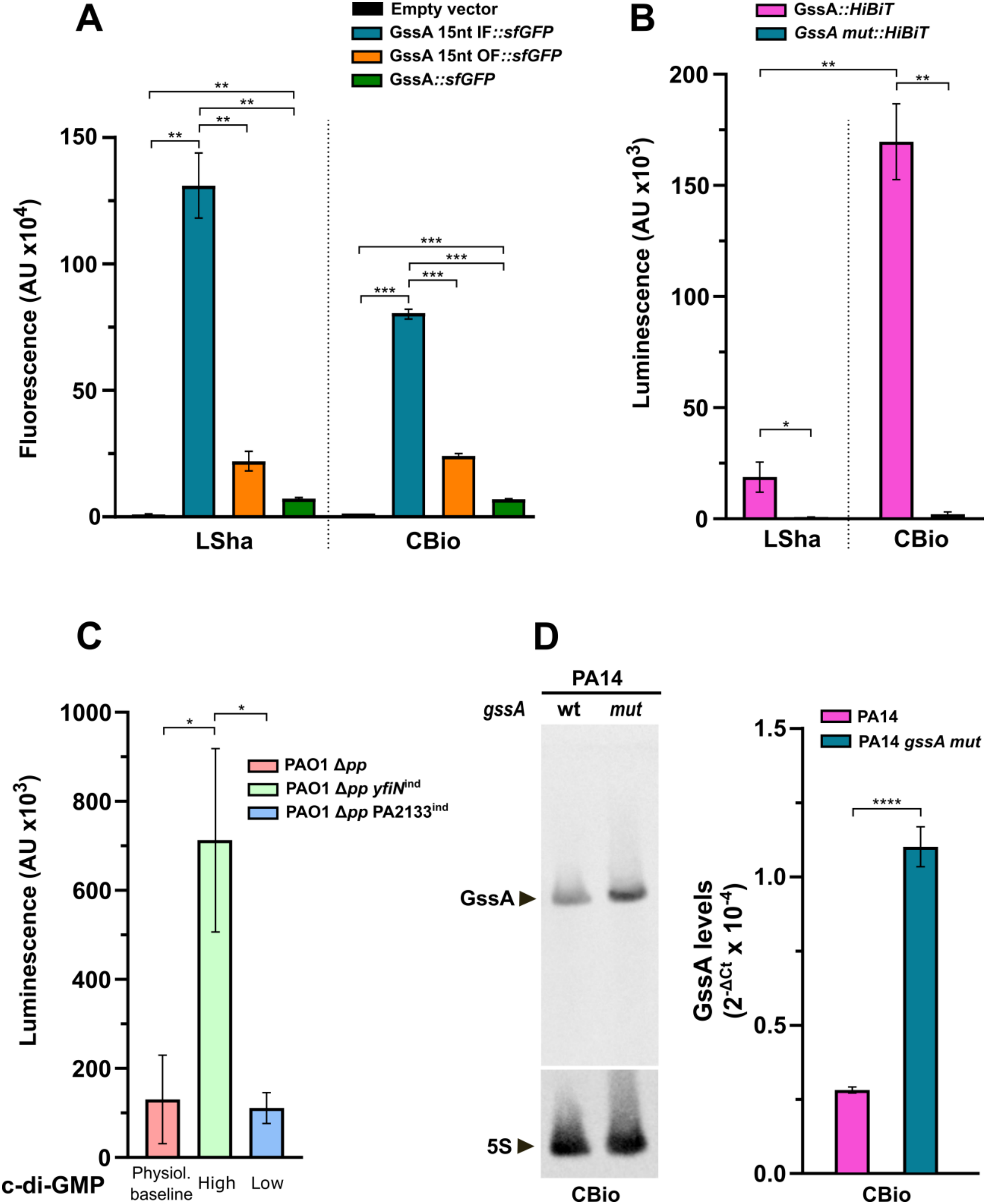
Translation of the GssA-encoded microprotein GssP and its regulation by growth conditions and c-di-GMP. **A** Fluorescence (AU) generated by the GssA 15nt IF::*sfGFP*, GssA 15nt OF::*sfGFP*, and GssA::*sfGFP* translational reporters in PA14 cells grown under planktonic (LSha) or colony biofilm (CBio) conditions. Intrinsic cell fluorescence was evaluated in the negative control PA14 strain carrying the empty vector pBBR1-MCS5. Bars show mean ± s.d. from three independent biological replicates (*n =* 3). Pairwise comparisons were performed using two-tailed Welch’s *t*-tests with Holm–Šídák correction for multiple comparisons. In both growth conditions, GssA 15nt IF::*sfGFP* and full-length GssA::*sfGFP* showed significantly higher expression than the empty vector control (LSha: *P*_adjusted_ = 0.0076 and 0.0034, respectively; CBio: *P*_adjusted_ = 5.96 × 10⁻⁴ for both comparisons). Both GssA 15nt OF::*sfGFP* (LSha: *P*_adjusted_ = 0.0076; CBio: *P*_adjusted_ = 2.03 × 10⁻⁴) and full-length GssA::*sfGFP* (LSha: *P*_adjusted_ = 0.0076; CBio: *P*_adjusted_ = 5.96 × 10⁻⁴) exhibited significantly lower expression than GssA 15nt IF::*sfGFP*. **B** Luminescence (AU) generated by the GssA::*HiBiT* and GssA *mut*::*HiBiT* constructs in PA14 grown under LSha or CBio conditions. Bars show mean ± s.d. from three independent biological replicates (*n* = 3). Pairwise comparisons were performed using two-tailed Welch’s *t*-tests with Holm–Šídák correction for multiple comparisons. The *mut* variant exhibited significantly lower luminescence than the wild-type GssA::*HiBiT* construct under both LSha (*P*_adjusted_ = 0.0446) and CBio (*P*_adjusted_ = 0.0066) conditions. For the wild-type GssA::*HiBiT* construct, CBio conditions resulted in significantly higher luminescence than growth under LSha conditions (*P*_adjusted_ = 0.0044). **C** Luminescence (AU) produced by the GssA::*HiBiT* construct in PAO1 Δ*pp* and derivatives with experimentally elevated (PAO1 Δ*pp yfiN*^ind^) or reduced (PAO1 Δ*pp* PA2133^ind^) intracellular c-di-GMP levels. Bars show mean ± s.d. from three independent biological experiments (*n =* 3). Pairwise comparisons were performed using two-tailed Welch’s *t*-tests with Holm–Šídák correction for multiple comparisons. Luminescence was significantly higher in PAO1 Δ*pp yfiN*^ind^ than in both the parental PAO1 Δ*pp* strain (*P*_adjusted_ = 0.0230) and PAO1 Δ*pp* PA2133^ind^ (*P*_adjusted_ = 0.0224). No significant difference was observed between PAO1 Δ*pp* PA2133^ind^ and PAO1 Δ*pp* (*P*_adjusted_ = 0.7674). **D** Steady-state GssA RNA levels in PA14 and PA14 *gssA mut* strains grown under CBio conditions. Left, Northern blot analysis with 5S rRNA as a loading control. Right, RT-qPCR quantification of steady-state GssA levels normalized to 16S rRNA (2^−Δ^*^C^*^t^). Bars represent mean ± s.d. from three independent biological replicates (*n =* 3, each measured in technical triplicate). Statistical significance was determined on Δ*C*t values using a two-tailed Welch’s *t*-test, showing a significant 3.94-fold increase in the PA14 *gssA mut* strain (*P =* 2.67 × 10^-5^). For all panels, significance indicators correspond to *P*-values or multiplicity-adjusted *P*-values: *P* < 0.05 (*); *P* < 0.01 (**); *P* < 0.001 (***); *P* < 0.0001 (****).

To enable direct detection of GssP translation from the full-length GssA transcript, we engineered a HiBiT tag sequence at the C-terminus of GssP, generating the plasmid construct GssA::*HiBiT* (Fig. 1B). Production of GssP was quantified by measuring the luminescent signal produced by association of the HiBiT tag with the complementary LgBiT polypeptide, which together reconstitute an active NanoLuc luciferase^48^. To further establish that GssP translation specifically depends on the predicted ATG start codon, we generated the construct GssA *mut*::*HiBiT*, a start codon-deficient variant of GssA::*HiBiT* carrying an ATG → GTA substitution (Fig. 1B). To avoid perturbing the predicted stem-loop structure encompassing GssA positions 109-122 (Fig. 1A), a compensatory CAT→TAC substitution was introduced at the fourth codon of the smORF, thereby maintaining the base-pairing pattern. Following transformation into the PA14 wild-type strain, both GssA::*HiBiT* and GssA *mut*::*HiBiT* were analyzed under LSha and CBio growth conditions. As shown in Fig. 2B, the GssA *mut*::*HiBiT* construct produced only background-level luminescence in both conditions, indicating negligible GssP translation. In contrast, GssA::*HiBiT* generated strong luminescence under both conditions, with an approximately 8-fold higher signal in CBio. These results provide robust reporter-independent confirmation of GssP translation from the ATG start codon of the predicted smORF. In addition, they provide evidence of growth condition-dependent regulation of GssP. The marked increase in luminescence under CBio conditions indicates that GssP translation is positively regulated during sessile growth.

The transition between planktonic and sessile lifestyles entails extensive physiological reprogramming, affecting both metabolism and global gene expression patterns^41^. Central to this switch is the secondary messenger cyclic di-GMP (c-di-GMP), whose elevated intracellular levels drive biofilm development and promote sessile growth^43^. Therefore, we investigated whether GssP translation is regulated by c-di-GMP levels. To this end, we transformed the GssA::*HiBiT* plasmid construct into *P. aeruginosa* PAO1 Δ*pel* Δ*psl* (Δ*pp*) derivatives engineered to maintain distinct intracellular c-di-GMP levels^49,50^. PAO1 Δ*pel* Δ*psl* (Δ*pp*) served as the physiological c-di-GMP control, whereas induction of the diguanylate cyclase YfiN in PAO1 Δ*pp yfiN*^ind^ or the phosphodiesterase PA2133 in PAO1 Δ*pp* PA2133^ind^ generated intracellular backgrounds with elevated or reduced c-di-GMP levels, respectively. As shown in Fig. 2C, GssP production was strongly induced in the high–c–di–GMP PAO1 Δ*pp yfiN*^ind^ strain, whereas 5-fold lower expression levels were observed under physiological or reduced c-di-GMP conditions. These findings are consistent with the increased GssP translation observed under CBio conditions, strongly suggesting that c-di-GMP acts as a signal linking sessile growth to enhanced GssP translation.

Our previous work showed that GssA transcript abundance is reduced by approximately 2.5-fold under CBio conditions relative to LSha^45^. Combined with the increased GssP translation observed in CBio, these findings suggested an inverse correlation between GssA RNA and GssP levels across planktonic and sessile growth conditions. We hypothesized that this pattern may reflect a negative regulatory effect of GssP on GssA accumulation, such that the lower GssA levels observed in CBio result, at least in part, from elevated GssP production. To test this model, we constructed a chromosomal GssP-loss-of-function mutant by introducing into the native *gssA* locus the ATG→GTA start-codon substitution and the compensatory CAT→TAC mutation originally designed for the GssA *mut*::*HiBiT* construct. The resulting PA14 *gssA mut* strain preserves GssA transcription while preventing GssP synthesis, thereby enabling direct evaluation of the contribution of GssP to GssA regulation (Fig. S3). GssA accumulation was subsequently examined by Northern blot analysis in PA14 wt and PA14 *gssA mut* strains grown under CBio conditions. As shown in Fig. 2D, loss of GssP did not alter GssA transcript size but resulted in increased GssA abundance relative to the wild-type strain. This effect was independently confirmed by RT-qPCR (Fig. 2D). Collectively, these findings indicate that GssP negatively regulates GssA levels and support a model in which GssP functions as a negative-feedback regulator of its cognate sRNA GssA.

### GssP translation is influenced by GssA-mRNA interaction

Seeking to identify novel mRNA targets of GssA, we revisited our previously reported transcriptomic dataset comparing PA14 and PA14 Δ*gssA* strains^45^, focusing on differentially expressed genes and their associated transcriptional regulators. The dysregulation of genes for type IVb pili biogenesis in PA14 Δ*gssA*, including five *tad* genes, *rcpC*, and *flp*, and three genes for the Chaperon-Usher Pathway CupE pilus assembly, pointed to the PprA-PprB two-component system as a potential direct target of GssA, since these genes are known members of its regulon^51,52^. In addition, the impact of GssA on the expression of several glucose metabolism genes and *toxA*, both regulated by PtxR/PtxS^53^, prompted us to investigate these regulators as additional candidate targets. Using the IntaRNA algorithm^54^, we analyzed the 5′-UTRs of the *pprA*, *pprB*, *ptxS*, and *ptxR* mRNAs to predict potential interactions with GssA. This analysis identified two noteworthy interaction patterns between GssA and the *ptxR* and *pprB* mRNAs (Fig. 3A and B). In both cases, the interaction encompasses the ATG translation initiation codon and the SD sequence (Fig. 3A and B), suggesting a negative effect of GssA on *ptxR* and *pprB* translation. For *ptxR*, the interaction region within GssA maps to the 5’-UTR of GssA and corresponds to the sequence complementary to the GssP RBS (Fig. 3A and C). Pairing of *ptxR* mRNA to GssA is therefore predicted to unfold the 5’-UTR, destabilize local secondary structures, increase the accessibility of the GssP SD to ribosomes, potentially promoting GssP translation. In contrast, the *pprB* interaction site is located within the GssP coding sequence (Fig. 3B and C), and no obvious effects on GssP translation can be inferred from this prediction.

**Fig. 3.**
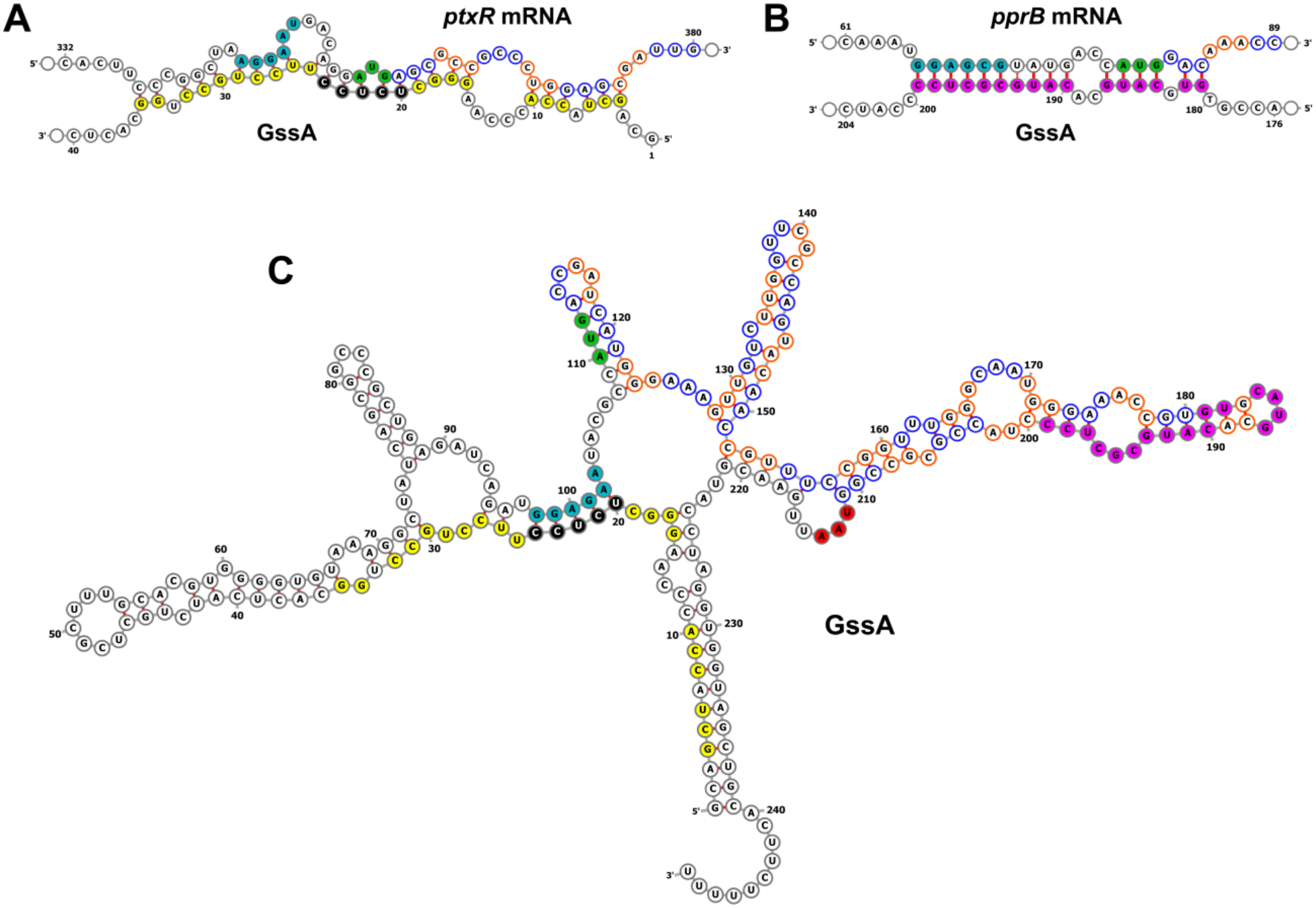
Predicted interactions between GssA and the target mRNAs of *ptxR* and *pprB*. **A** Predicted base-pairing interaction between GssA and the *ptxR* mRNA. The *ptxR* region shown encompasses the Shine-Dalgarno sequence (light blue), the ATG start codon (green), and the first codons of the coding sequence (triplets of blue and orange circles). This region base-pairs with the 5′-UTR region of GssA, which includes the anti-Shine-Dalgarno sequence of the GssP coding region (black). GssA nucleotides predicted to pair with *ptxR* mRNA are highlighted in yellow and correspond to the same colored nucleotides in panel C. **B** Predicted base-pairing interaction between GssA and the *pprB* mRNA. The *pprB* region shown encompasses the Shine-Dalgarno sequence (light blue), the ATG start codon (green), and the first codons of the coding sequence (triplets of blue and orange circles). GssA nucleotides predicted to pair with *pprB* are highlighted in magenta and correspond to the same colored nucleotides in panel C. **C** Predicted secondary structure of the full-length GssA RNA. Nucleotides interacting with *ptxR* and *pprB* mRNAs are highlighted in yellow and magenta, respectively, as in panels A and B. Nucleotides corresponding to the anti-Shine-Dalgarno sequence are highlighted in black as in panel A. The Shine-Dalgarno sequence is indicated in light blue, the ATG start codon in green, the GssP coding sequence as triplets of blue and orange circles, and the TAA stop codon in red.

To validate the post-transcriptional regulation predicted from the interaction between GssA and *ptxR* or *pprB* mRNAs, we generated the translational reporter constructs pBBR1-*ptxR*::*sfGFP* and pBBR1-*pprB::sfGFP*, and compared their reporter activity in PA14 and PA14 Δ*gssA* strains. The deletion of GssA did not affect the *ptxR* reporter signal under any condition tested (Fig. 4A). In contrast, the *pprB* reporter showed an increase in the Δ*gssA* strain under CBio conditions (Fig. 4B), suggesting growth condition-dependent negative regulation exerted by GssA on *pprB* mRNA. To assess the effects of these GssA-mRNA interactions on GssP translation, we co-transformed PA14 with the GssA::*HiBiT* construct together with either pBBR1-*ptxR::sfGFP*, pBBR1-*pprB::sfGFP,* or the empty vector pBBR1-MCS5. The expression of GssP was evaluated in these strains under LSha and CBio growth conditions (Fig. 4C). No evident differences were observed among bacterial strains grown in LSha. In CBio, the strain expressing the *ptxR* construct showed more than a 50% increase in GssP translation compared to the empty vector control, suggesting that interaction between GssA and *ptxR* mRNA enhances GssP translation. In contrast, the strains harboring the *pprB* construct behaved similarly to the empty plasmid. Overall, these results indicate that pairwise interaction of GssA with mRNAs can exert dual regulatory outputs, influencing the translation of the targeted mRNA or the expression of GssP. This effect appears to depend on intrinsic structural features, i.e., the position of the interaction sequence within the GssA transcript, as well as extrinsic factors, including growth condition-dependent regulations that may influence RNA structure and regulatory dynamics.

**Fig. 4.**
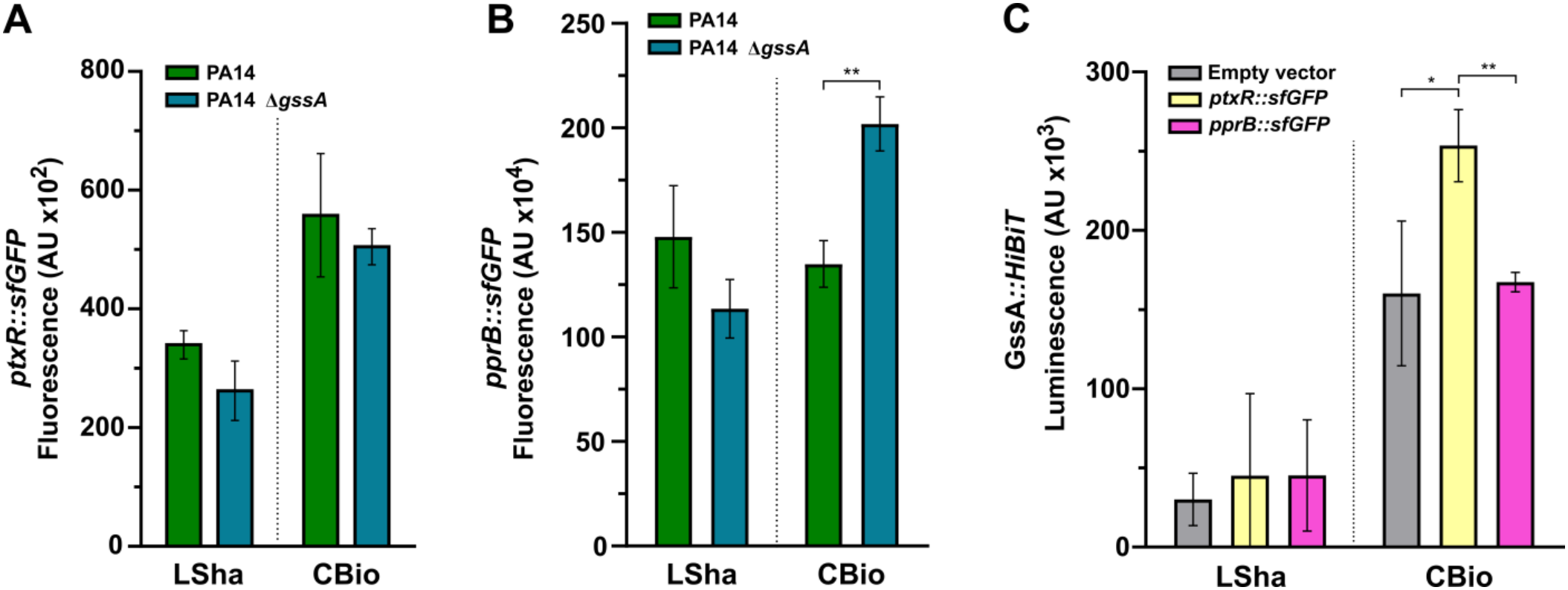
Regulatory cross-talk between GssA and the target mRNAs of *ptxR* and *pprB*. **A** Fluorescence (AU) produced by PA14 or PA14 Δ*gssA* carrying the translational reporter plasmid pBBR1-*ptxR::sfGFP* and grown under LSha or CBio conditions. Bars represent mean ± s.d. from three independent biological replicates (*n =* 3). Pairwise comparisons between PA14 and PA14 Δ*gssA* within each growth condition were performed using two-tailed Welch’s *t*-tests. Deletion of *gssA* did not significantly alter fluorescence relative to wild-type PA14 under either LSha (*P* = 0.0984) or CBio (*P* = 0.4751) growth conditions. **B** Fluorescence (AU) produced by PA14 or PA14 Δ*gssA* carrying the translational reporter plasmid pBBR1-*pprB::sfGFP* and grown under LSha or CBio conditions. Bars represent mean ± s.d. from three independent biological replicates (*n =* 3). Pairwise comparisons between PA14 and PA14 Δ*gssA* within each growth condition were performed using two-tailed Welch’s *t*-tests. Deletion of *gssA* did not significantly affect fluorescence under LSha (*P* = 0.1197) but significantly increased fluorescence under Cbio conditions (*P* = 0.0026). **C** Luminescence (AU) produced by the GssA::*HiBiT* construct in PA14 co-transformed with pBBR1-*ptxR::sfGFP*, pBBR1-*pprB::sfGFP,* or the empty vector pBBR1-MCS5 and grown under LSha or CBio conditions. Bars represent mean ± s.d. from three independent biological replicates (*n =* 3). In each experiment, the *ptxR::sfGFP* and *pprB::sfGFP* constructs were assayed independently alongside an empty-vector control, resulting in *n =* 6 for the control group. Pairwise comparisons within each growth condition were performed using two-tailed Welch’s *t*-tests followed by Holm-Šídák correction for multiple comparisons. Under LSha conditions, neither *ptxR::sfGFP* (*P*_adjusted_ = 0.7731) nor *pprB::sfGFP* (*P*_adjusted_ = 0.7731) significantly altered luminescence relative to the empty-vector control, and no difference was detected between the two constructs (*P*_adjusted_ = 0.9977). In contrast, under CBio conditions, *ptxR::sfGFP* significantly increased luminescence relative to both the empty-vector control (*P*_adjusted_ = 0.0274) and *pprB::sfGFP* (*P*_adjusted_ = 0.0094), whereas *pprB::sfGFP* remained indistinguishable from the empty-vector control (*P*_adjusted_ = 0.8041). For all panels, significance is denoted as follows: *P* < 0.05 (*), *P* < 0.01 (**).

### GssP translation is influenced by Hfq

We previously described a complex and reciprocal interplay between the sRNA GssA and the RNA chaperone Hfq, in which Hfq negatively affects *gssA* expression, while GssA contributes to the modulation of Hfq expression at both the transcriptional and post-transcriptional levels in a condition-dependent manner^45^. Therefore, we investigated the contribution of GssP to this regulatory circuit by assessing both its regulation by Hfq and its impact on *hfq* expression. First, we evaluated the effect of Hfq on GssP translation by comparing the luminescence signal of the GssA::*HiBiT* construct in PA14 wt and PA14 Δ*hfq* strains. We observed a strong increase in *HiBiT*-determined luminescence in the PA14 Δ*hfq* background, suggesting that Hfq mediates a negative regulation of GssP translation (Fig. 5A). Next, we investigated the role of GssP in the regulation of *hfq* at the transcriptional level. RT-qPCR was performed to quantify *hfq* mRNA levels in PA14 wt and PA14 *gssA mut* strains grown under LSha and CBio conditions. As shown in Fig. 5B, *hfq* transcript levels were significantly increased in the *gssA mut* strain compared to the wild-type under all conditions tested. The absence of GssP therefore results in elevated accumulation of *hfq* mRNA, indicating that GssP acts as a negative regulator of *hfq*. Altogether, these findings reveal a GssP-mediated layer of control within the previously described GssA–Hfq regulatory network^45^.

**Fig. 5.**
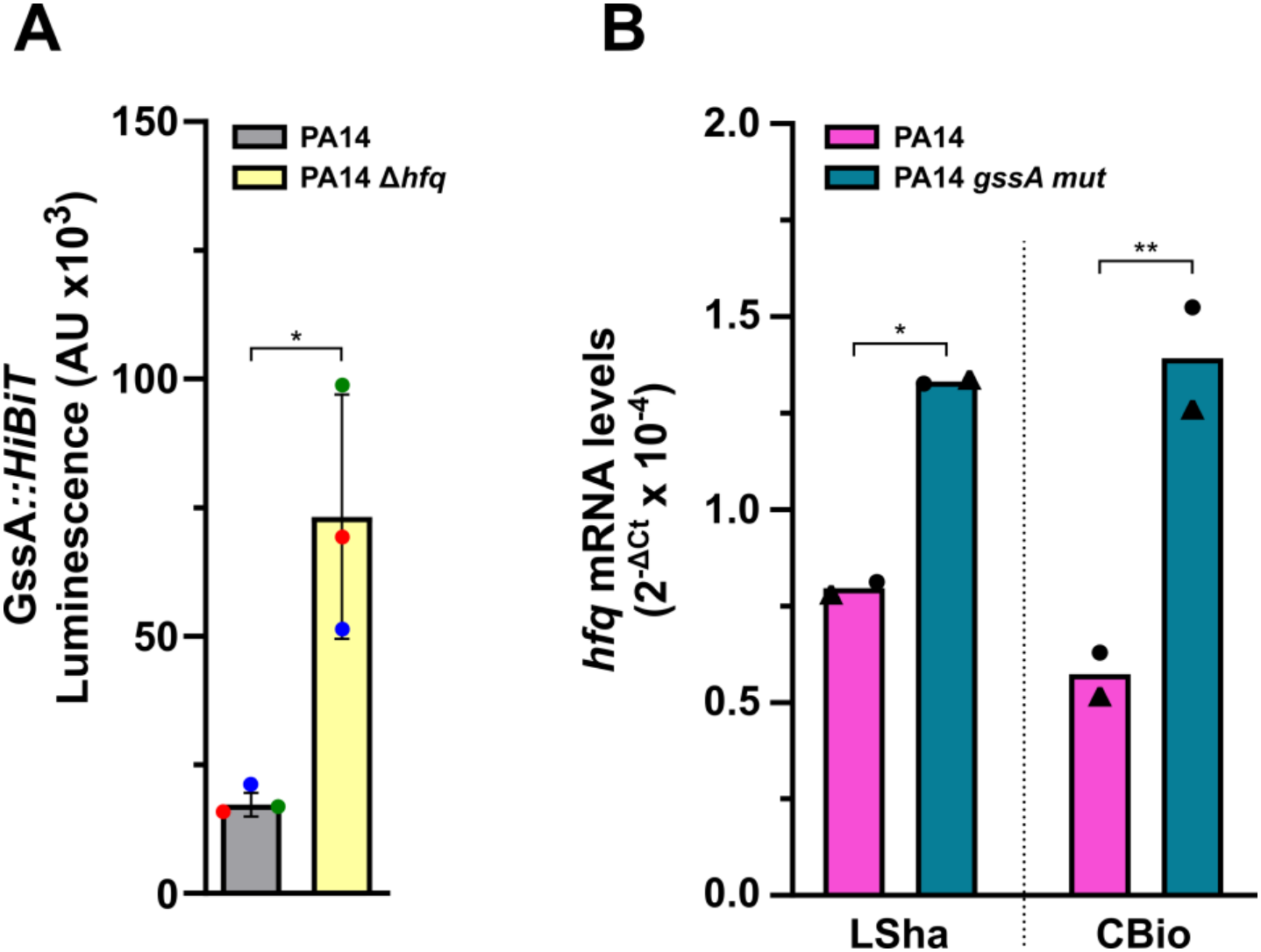
Reciprocal regulation between Hfq and GssP. **A** Luminescence (AU) produced by the GssA::*HiBiT* construct in PA14 and the isogenic PA14 Δ*hfq* mutant. Bars represent mean ± s.d. from 3 independent biological experiments (*n =* 3). Data points with the same color represent matched biological replicates assayed in parallel. Statistical significance was determined using a two-tailed ratio paired *t*-test (*t* = 5.86, *df* = 2, *P* = 0.0279). Deletion of *hfq* resulted in a statistically significant 4.12-fold geometric mean increase in luminescence compared to the paired wild-type PA14 strain. **B** Relative steady-state levels of *hfq* mRNA normalized to 16S rRNA (2^−Δ^*^C^*^t^) in PA14 and in the isogenic PA14 *gssA mut* strain grown in parallel under LSha and CBio conditions. Bars represent the mean, and individual data points represent independent biological replicates (*n* = 2, each measured in technical triplicate; matching symbols denote paired biological replicates processed in parallel). The *mut* mutation in *gssA* consistently elevated steady-state levels of *hfq* mRNA compared with wild-type PA14 in both LSha (1.67-fold mean increase; *P* = 0.0120) and CBio (2.43-fold mean increase; *P* = 0.0024) conditions. Statistical analysis was performed on Δ*C*t values using a randomized-block two-way ANOVA with biological replicate as the blocking factor (main effect of genotype: *F*_1,3_ = 181.7, *P* = 0.0009; main effect of growth condition: *F*_1,3_ = 7.96, *P* = 0.0668; genotype × condition interaction: *F*_1,3_ = 12.90, *P* = 0.0370), followed by Šídák’s multiple comparisons test for pairwise PA14 vs.PA14 *gssA mut* comparisons within each condition. For all panels, significance is denoted as follows: *P* < 0.05 (*), *P* < 0.01 (**).

### GssA and GssP concur in the regulation of biofilm formation

We showed that GssP expression is tightly regulated by growth conditions, with increased expression under sessile growth (CBio) compared to planktonic (LSha), and identified c-di-GMP as a signal that triggers GssP expression. Moreover, we observed that GssA modulates the biofilm regulator *pprB* at the post-transcriptional level. These observations suggested that both GssA and GssP may participate in the control of biofilm development.

To investigate this, we first compared biofilm formation in PA14 wt and the PA14 Δ*gssA* mutant, which lacks both GssA and GssP (Fig. S3). As shown in Fig. 6A, deletion of *gssA* resulted in an approximately 80% reduction in biofilm biomass, indicating an important positive role for the *gssA* locus in biofilm regulation. The dissection of the individual contributions of GssA and GssP required both the PA14 *gssA mut* strain, which expresses only the GssA sRNA (Fig. S3), and a PA14 mutant characterized by a *gssA* locus expressing a GssA variant devoid of base-pairing activity but retaining GssP production. To this end, we constructed the PA14 *gssA scr* strain (Fig. S3) in which the 5′- and 3′-UTRs of GssA were scrambled to disrupt sRNA-mediated base-pairing interactions with target mRNAs while preserving transcript length and nucleotide composition (Fig. S4). Concurrently, the GssP-encoding smORF was recoded using synonymous codons to preserve the native amino acid sequence. To preserve GssP translation efficiency, the 15-nucleotide sequence upstream of the GssP ATG start codon and including the RBS was maintained unaltered. The resulting secondary structure of GssA *scr* is shown in Fig. S5 along with GssA wt and *mut*.

**Fig. 6.**
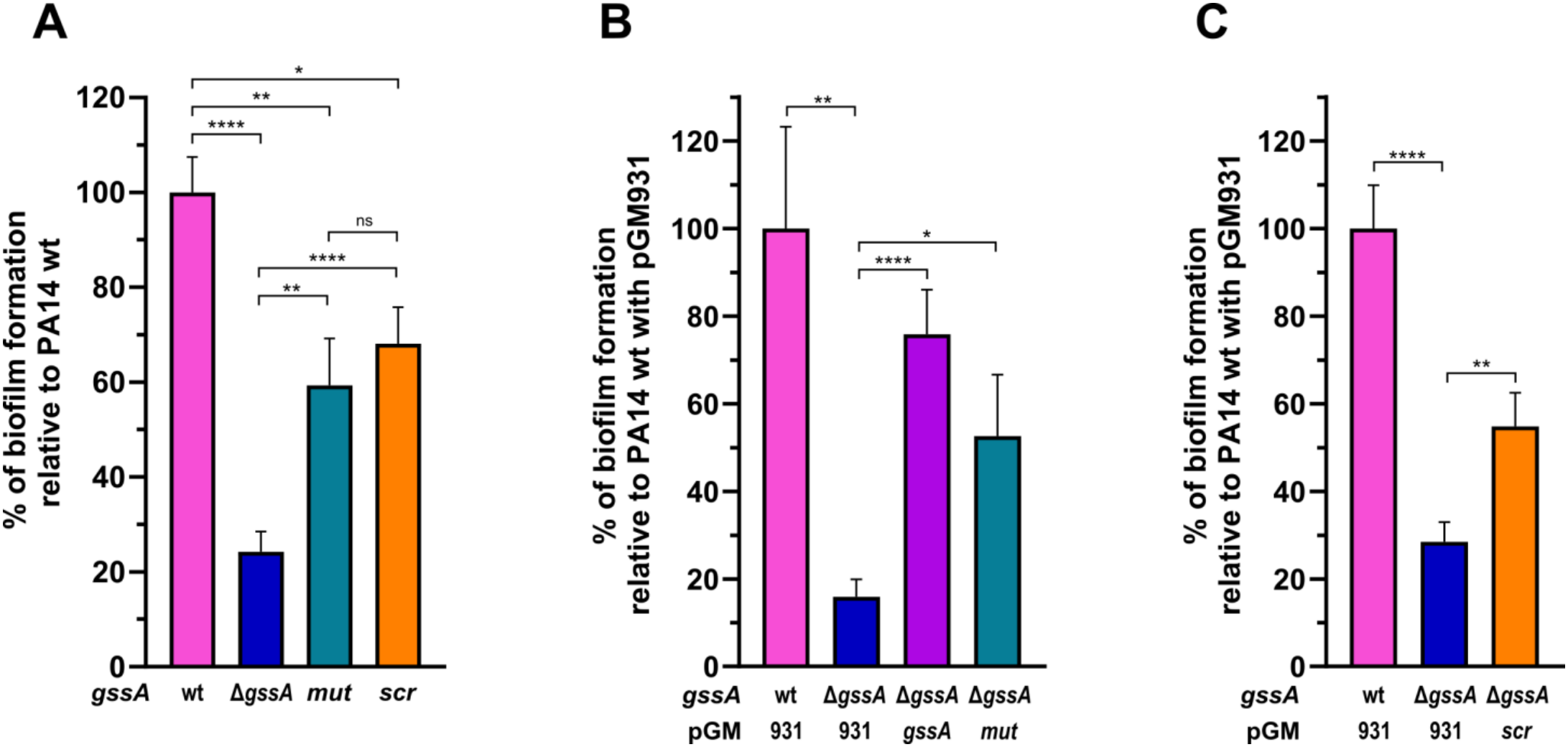
Evaluation of GssA and GssP contributions to biofilm formation. **A** Relative biofilm formation in PA14, PA14 Δ*gssA*, PA14 *gssA mut* and PA14 *scr* strains. Bars represent mean ± s.d. from 18 independent biological replicates (*n =* 18). Pairwise comparisons were performed using two-tailed Welch’s *t*-tests with Holm–Šídák correction for multiple comparisons. Biofilm formation was significantly reduced in PA14 Δ*gssA* (*P*_adjusted_ < 1 × 10^-6^), PA14 *gssA mut* (*P*_adjusted_ = 0.0094), and PA14 *scr* (*P*_adjusted_ = 0.0108) relative to PA14. The reduction observed in PA14 Δ*gssA* was significantly greater than that in PA14 *gssA mut* (*P*_adjusted_ = 0.0094) and PA14 *scr* (*P*_adjusted_ = 8.8 × 10^-5^), whereas PA14 *gssA mut* and PA14 *scr* did not differ significantly from each other (*P*_adjusted_ = 0.4848). **B**. Relative biofilm formation in PA14 carrying the empty vector pGM931 and the isogenic Δ*gssA* mutant carrying either pGM931, the wild-type complementation plasmid pGM-*gssA*, or the *mut* variant pGM-*gssA mut*. Bars represent mean ± s.d. from 12 independent biological replicates (*n* = 12). Pairwise comparisons were performed using two-tailed Welch’s *t*-tests with Holm–Šídák correction for multiple comparisons. Biofilm formation was significantly reduced in *ΔgssA* pGM931 compared to PA14 pGM931 (*P*_adjusted_ = 0.0034). Both pGM-*gssA* and pGM*gssA*-*mut* significantly increased biofilm formation relative to the Δ*gssA* pGM931 control (*P*_adjusted_ = 5 x 10^-5^ and 0.0197, respectively). **C** Relative biofilm formation in PA14 carrying pGM931 and the isogenic Δ*gssA* mutant carrying either pGM931 or pGM-*gssA scr*. Bars represent mean ± s.d. from 12 independent biological replicates (n = 12). Pairwise comparisons were performed using two-tailed Welch’s *t*-tests with Holm–Šídák correction for multiple comparisons. Biofilm formation was significantly lower in Δ*gssA* pGM931 than in PA14 pGM931 (*P*_adjusted_ = 3×10^-6^). Expression of pGM*gssA*-*scr* significantly increased biofilm formation relative to the Δ*gssA* pGM931 control (*P*_adjusted_ = 0.0073). For all panels, significance indicators correspond to multiplicity-adjusted *P*-values: *P* ≥ 0.05 (ns); *P* < 0.05 (*); *P* < 0.01 (**); *P* < 0.0001 (****).

Biofilm formation by PA14 *gssA mut* and *scr* strains was compared with that of PA14 and PA14 Δ*gssA*. As shown in Fig. 6A, both mutant strains exhibited a 35-40% reduction in biofilm formation relative to PA14 wt, while retaining significantly greater biofilm-forming capacity than the PA14 Δ*gssA* mutant. These results indicate that neither GssA nor GssP alone is sufficient to sustain wild-type biofilm levels, suggesting that both contribute to biofilm formation. To test this hypothesis, we performed complementation assays by introducing inducible pGM931-derived plasmids expressing *gssA*, *gssA mut*, or *gssA scr* genes into the PA14 Δ*gssA* strain. PA14 wt and PA14 Δ*gssA* carrying the empty pGM931 vector served as controls. As shown in Fig. 6B and C, expression of the *gssA* wt gene restored biofilm formation to nearly wild-type levels. In contrast, expression of either *gssA mut* or *gssA scr* resulted in only partial complementation, recapitulating the intermediate biofilm phenotypes observed in the corresponding chromosomal mutants (Fig. 6A). Collectively, these results support the conclusion that both GssA and GssP contribute to full biofilm development.

## Discussion

Complex regulatory networks involving multiple layers of control are a common feature of bacterial gene regulation. Adaptation to changing environmental conditions often requires coordinated responses that integrate transcriptional, post-transcriptional, translational, and post-translational mechanisms. The organization of these regulatory circuits, including feedback loops and interactions between distinct regulatory layers, contributes to the timing, magnitude, and persistence of bacterial adaptive responses. Within this framework, post-transcriptional regulation represents a major source of regulatory flexibility, integrating RNA structure, RNA-binding proteins, translational control, and environmental signals^1,4^. Dual-function sRNAs further expand this complexity by combining regulatory activity via base-pairing with target mRNAs and the production of small proteins^3,11,12^.

In this study, we provide evidence that GssA is a dual-function sRNA in *P. aeruginosa*, demonstrating that both the sRNA and its encoded microprotein contribute to the regulation of biofilm development. Previous studies identified GssA as a condition-responsive regulatory sRNA involved in virulence-associated adaptation, pyocyanin production, carbon metabolism, exotoxin regulation, aggregation-associated phenotypes, and Hfq-dependent regulatory networks in *P. aeruginosa*^45^. The identification of GssP further expands the functional repertoire of this regulatory system, suggesting that adaptive phenotypes may arise from the combined RNA-mediated and protein-mediated activities encoded by the *gssA* locus.

The first evidence supporting GssA as a dual-function sRNA comes from the high conservation of the *gssA* locus and its embedded smORF. The conservation of the SD sequence, start and stop codons, and amino acid sequence across several *Pseudomonas* strains is consistent with selective pressure to preserve GssP function and implies that the GssA sRNA is evolutionarily associated with the GssP coding sequence. Comparable conservation patterns have also been reported for other dual-function RNAs, including SgrS, SR1, and Spot42, where both RNA and protein products contribute to bacterial physiology regulation^19,55,56^. Comparative nucleotide sequence analysis of 50 *gssA loci* identified ten GssP variants, each differing from the PA14 reference by one to eleven amino acid substitutions (Fig. S2). The relatively low level of sequence diversity is consistent with limited mutational tolerance and suggests that preservation of GssP activity imposes substantial evolutionary constraints. Furthermore, recurrent substitutions were frequently observed at the same amino acid positions across independent variants, indicating that sequence variation is not random but restricted to a subset of permissible changes.

Using distinct reporter- and tag-based approaches (i.e., GFP translational fusions and the HiBiT system), we demonstrated that the identified smORF within GssA is translated into GssP *in vivo*. Whereas the minimal proximal sequence surrounding the start codon was sufficient to sustain robust translation, inclusion of the 5′-UTR markedly reduced translational efficiency, suggesting that upstream regions contribute to translational regulation through *in-cis* structural constraints and/or *in trans* interactions. Intrinsic 5′-UTR-mediated translational repression is consistent with the 2D folding of GssA RNA. The GssP SD sequence appears occluded for translation since it is engaged in base pairing with an anti-SD sequence within the first 35 nt of GssA (Fig. 3C). The interaction of this anti-SD-containing region with *ptxR* mRNA is expected to release the SD sequence and derepress translation. This explains the increased translation of GssP when the *ptxR* construct is co-expressed with GssA. These results suggest that the levels of an mRNA—potentially influenced by environmental factors—may regulate the expression of a microprotein encoded by a dual-function sRNA. This challenges the common one-way view of riboregulation, where sRNAs primarily modulate mRNA translation. Instead, it suggests the possibility of broader riboregulatory abilities where mRNAs can also affect gene translation by base-pairing with other RNAs. Although this *ptxR* mRNA-mediated effect is evident under conditions in which we do not observe its post-transcriptional regulation by GssA, we cannot rule out the possibility that *ptxR* mRNA may be a GssA-regulated target under other conditions. Therefore, we speculate that post-transcriptional effects resulting from the interaction between an sRNA and a target mRNA can be reciprocal, extending beyond the conventional influence on translatability and/or stability of mRNAs.

The regulatory relationship between GssA and *pprB* mRNA is distinct from that observed for *ptxR* mRNA. GssA influences *pprB* translation, whereas *pprB* mRNA expression has undetectable impact on GssP production. This asymmetry supports a conventional model of sRNA-mediated regulation in which the sRNA mainly affects target expression, suggesting that regulatory effects on GssP are restricted to a subset of GssA-interacting RNAs. The overlap between the GssA smORF and the region expected to mediate interaction with *pprB* mRNA aligns with a regulatory architecture previously described for the dual-function sRNA AzuCR^17^. In this system, AzuC microprotein translation interferes with base-pairing-mediated riboregulation and *vice versa*, indicating a competitive relationship between the two functions. In contrast, riboregulation of *pprB* mRNA by GssA does not affect GssP translation. However, the base-pairing outside the smORF within the 5’-UTR with *ptxR* mRNA stimulates GssP translation, configuring a novel model of translation regulation in dual-function sRNAs.

Beyond the evidence that GssP translation can be modulated through RNA-RNA interactions, our results identify Hfq as a trans-acting protein factor that represses GssP translation. This effect is likely elicited by direct interaction, since GssA is found to be abundantly bound to Hfq in PA14^57^. These findings place GssA, despite being a small mRNA, within the Hfq-dependent post-transcriptional regulon. Notably, GssA was previously reported to modulate *hfq* expression at both the transcriptional and post-transcriptional levels in a condition-dependent manner^45^. Together, these results further highlight the complex interplay between GssA and Hfq.

Here, we also show that GssP translation is responsive to high c-di-GMP levels. Several non-mutually exclusive mechanisms may underlie this regulation. Specifically, c-di-GMP may: (i) modulate GssP translation through Hfq by affecting its abundance or activity via intermediate regulatory factors^58,59^; (ii) act through c-di-GMP-responsive effector proteins that directly or indirectly affect GssP translation; (iii) exert broader effects at the physiological, transcriptomic, and proteomic levels, thereby altering the abundance of factors involved in the regulation of GssP translation; or (vi) influence GssP translation by altering GssA structure or its interaction with target transcripts, including *ptxR* mRNA^60^.

We further observed that abolishing GssP translation results in increased accumulation of the GssA transcript. This finding is consistent with a model in which GssP exerts negative control over GssA levels, thereby contributing to an autoregulatory feedback loop that balances coding and base-pairing regulatory outputs depending on growth conditions. It is worth noting that the growth-dependent regulation of GssP translation is opposite to the previously reported expression profile of the GssA transcript^45^. While GssA RNA predominantly accumulates in LSha and is reduced in CBio, GssP translation is high under CBio conditions and lower during planktonic growth. This divergence between transcript abundance and translational output suggests that the functional state of the *gssA* locus cannot be inferred solely from RNA abundance. Instead, it reveals a regulatory mechanism that differentially controls the dual functionality of GssA according to planktonic or sessile lifestyle.

A similar negative effect of GssP was also observed on *hfq* mRNA accumulation, thereby suggesting a broader regulatory role of GssP at the transcriptional level. A transcriptional regulatory role for a microprotein has previously been demonstrated for SpfP, which is encoded by the *E. coli* sRNA Spot 42 and modulates the activity of the transcription factor CRP^19^. Our observations raise the possibility that GssP similarly influences one or more transcription factors regulating *gssA* and *hfq* transcription.

*P. aeruginosa* biofilm development is a dynamic and tightly regulated process that proceeds through phenotypically distinct stages, each characterized by specific gene expression programs^43^. We genetically separated the base-pairing and protein-coding functions of GssA, enabling us to dissect the respective contributions to biofilm development. Our results indicate that GssA and GssP exert distinct effects on biofilm formation, highlighting the functional importance of both the sRNA and the encoded microprotein. Thus, we identify GssA as a dual-function sRNA with its RNA and protein products forming a regulatory module that converges on the same cellular process. As previously reported for GssA^45^ and demonstrated here for GssP, the expression of both elements is controlled through multiple regulatory inputs. Moreover, the module incorporates an autoregulatory feedback loop in which GssP negatively regulates GssA abundance. We propose that this refined architecture contributes to the coordination of biofilm development.

In conclusion, our study identifies the *gssA* locus in PA14 as a key determinant of the regulatory circuitry governing biofilm formation, a phenotype central to the pathogenic lifestyle of *P. aeruginosa*. Notably, *gssA* resides within the accessory genome and is restricted to PA14^45^, being absent from both PAO1 and PA7, the other representatives of the three *P. aeruginosa* lineages. Our findings suggest that the RNA- and protein-mediated activities encoded by this locus have become functionally integrated with conserved regulatory pathways, providing a lineage-specific mechanism for the fine-tuning of biofilm development. More broadly, our results further reinforce the notion that differences in regulatory network architecture are major drivers of phenotypic diversification across *P. aeruginosa* lineages and point to small RNAs as important mediators of this evolutionary plasticity. Finally, this work expands the current framework of dual-function sRNAs as integrated regulatory modules and highlights the growing importance of microproteins as contributors to the complexity and evolution of bacterial regulatory networks.

## Methods

### Bacterial strains, growth conditions, plasmids, and oligonucleotides

Bacterial strains used in this study are listed in Supplementary Table S2. *P. aeruginosa* and *E. coli* strains were routinely grown in Luria-Bertani broth (LB) at 37 °C. For planktonic growth under aerated conditions (LSha), cultures were inoculated at an OD_600_ of 0.1 and incubated with shaking at 120 rpm. Colony biofilms (CBio) were obtained by growing cells on agar-solidified medium at 37 °C. Antibiotics were supplemented as required at the following concentrations: for *P. aeruginosa*, carbenicillin (300 μg/mL) and gentamicin (60 μg/mL); for *E. coli*, ampicillin (100 μg/mL), gentamicin (20 μg/mL), and chloramphenicol (25 μg/mL). For the induction of the P_BAD_ promoter of the vector plasmid pGM931, arabinose was added to a final concentration of 10 mM. Plasmids and oligonucleotides used in this study are listed in Supplementary Tables S2 and S3, respectively.

### Construction of PA14 strains carrying the *gssA mut* and *gssA scr* alleles

The *gssA mut* allele was designed to abolish translation of the GssP microprotein while preserving the predicted secondary structure of the GssA sRNA. To this end, the GssP start codon (ATG; positions 110–112) was replaced with GTA, thereby preventing translation initiation. An additional compensatory substitution (CAT→TAC; positions 119–121) was introduced to maintain the RNA secondary structure. The mutant allele was generated by splicing-by-overlap-extension PCR (SOE-PCR). The TS1 fragment was amplified using primers 1 and 2, whereas the TS2 fragment was amplified using primers 3 and 4. The forward primer of TS2 and the reverse primer of TS1 contained the desired mutations and generated overlapping fragments. TS1 spanned 527 nt upstream of the *gssA* locus and extended through the mutated region, whereas TS2 contained the mutated region and extended 183 nt downstream of the locus. TS1 and TS2 fragments were fused by SOE-PCR using primers 1 and 4. The resulting amplicon was digested with *Sac*I and *Bam*HI and cloned into the suicide vector pSEVA612S, generating plasmid pSEVA-gssAmut. The construct was propagated in *E. coli* CC118 λpir and transferred into *P. aeruginosa* PA14 Δ*gssA* by triparental mating. Markerless allelic exchange was performed using an enhanced I-SceI-based method^61^ as described previously^45^. PA14 *gssA mut* recombinant clones were identified by colony PCR using primers 16 and 17, and verified by Sanger sequencing.

The *gssA scr* allele was designed to disrupt the riboregulatory activity of GssA while preserving expression of the encoded microprotein GssP. To this end, the 5’-UTR region, excluding the 15 nucleotides immediately upstream of the GssP start codon, and the entire 3’-UTR sequence were randomly shuffled using the Shuffle DNA function of the Sequence Manipulation Suite web server^62^. To maintain GssP production while minimizing sequence conservation, the GssP coding region was recoded using synonymous codons according to *P. aeruginosa* codon usage preferences. Sequence alignment of the *gssA scr* and wild-type *gssA* alleles is shown in Supplementary Fig. S4. The *gssA scr* sequence, including 230 bp upstream of the *gssA* transcription start site, was synthesized commercially (Eurofins). The TS1 fragment spanning positions −195 to +268 relative to the *gssA scr* transcription start site was amplified from the synthetic template using primers 5 and 6. The TS2 fragment, encompassing 489 bp downstream of the *gssA* locus, was amplified from the *P. aeruginosa* PA14 genomic DNA using primers 7 and 4. The TS1 and TS2 fragments were subsequently fused by SOE-PCR using primers 5 and 4. The resulting amplicon was digested with *Sac*I and *Bam*HI and cloned into pSEVA612S in *E. coli* CC118 λpir. The resulting construct was used to introduce the *gssA scr* allele into the chromosome of *P. aeruginosa* PA14 Δg*ssA* by markerless allelic exchange, following the same procedure described for the generation of the PA14 *gssA mut* strain. Correct chromosomal replacement giving rise to the PA14 *gssA scr* strain was verified by colony PCR using primers 16 and 17 and confirmed by Sanger sequencing.

### Construction of plasmids carrying GssP translational reporter fusions

Translational fusions to *sfGFP* were generated using the reporter plasmid pXG10-SF^63^. For the 15nt IF and 15nt OF reporter constructs, DNA fragments encompassing the predicted SD sequence, the GssP ATG start codon, and the first 20 codons of the smORF were amplified from PA14 genomic DNA using primer 18 in combination with either primer 19 or primer 20. Primer 18 anneals 15 nucleotides upstream of the GssP start codon. Amplification with primer pairs 18/19 or 18/20 generated fragments whose 3′ ends were designed to produce in-frame (15nt IF) or out-of-frame (15nt OF) translational fusions to *sfGFP*, respectively. For the GssA::*sfGFP* reporter construct, a DNA fragment spanning the mapped *gssA* transcription start site and the first 20 codons of the GssP smORF was amplified from PA14 genomic DNA using primer 21, which anneals at the *gssA* transcription start site, together with primer 19. The resulting PCR product, as well as the 15nt IF and 15nt OF amplicons described above, were digested with *Nsi*I and *Nhe*I and cloned upstream of *sfGFP* in pXG10-SF, replacing the resident lacZ sequence and generating plasmids pXG10-15ntIF::*sfGFP*, pXG10-15ntOF::*sfGFP*, and pXG10-GssA::*sfGFP*, respectively. The resulting P*_LtetO-1_*::*sfGFP* reporter cassettes were subsequently amplified using primers 14 and 15, digested with *Cla*I and *Xba*I, and cloned into pBBR1-MCS5 to generate plasmids pBBR1*-*GssA*::sfGFP,* pBBR1-GssA-15ntIF*::sfGFP*, and pBBR1-GssA-15ntOF*::sfGFP*. All constructs were verified by Sanger sequencing.

### Construction of plasmids expressing *gssA mut* and *gssA scr* alleles

To generate plasmids expressing the *gssA mut* and *gssA scr* alleles, the corresponding sequences were PCR-amplified from PA14 *gssA mut* and PA14 *gssA scr* genomic DNA, using primer pairs 8/9 and 10/11, respectively. The resulting amplicons were digested with *Nco*I and *Pst*I and cloned into pGM931 downstream of the arabinose-inducible *P_BAD_* promoter. The resulting constructs, pGM-*gssA mu*t and pGM-*gssA scr*, were screened by colony PCR using primers 30 and 31 and verified by Sanger sequencing.

### Construction of plasmids encoding HiBiT-tagged GssP

The pGM931-GssA::*HiBiT* and pGM931-GssA *mut::HiBiT* constructs were generated by whole-plasmid PCR using pGM931-GssA and pGM931-GssA *mu*t as templates, respectively. The HiBiT sequence (GTGAGCGGCTGGCGGCTGTTCAAGAAGAT TAGC) was inserted immediately upstream of the GssP smORF stop codon, generating a C-terminally HiBiT-tagged GssP fusion. Template plasmids were amplified using inverse primers 32 and 33, which contain complementary 5′ extensions encoding the HiBiT sequence and were designed to amplify outward across the entire template plasmid. PCR products were treated with *Dpn*I to remove methylated template DNA and subsequently transformed into *E. coli coli* DH5α. Correct insertion of the HiBiT sequence was confirmed by colony PCR using primers 30 and 31 and by Sanger sequencing.

### Construction of *ptxR::sfGFP* and *pprB::sfGFP* translational reporter fusions

Translational *ptxR::sfGFP* and *pprB::sfGFP* reporter fusions were generated using the reporter vector pXG10-SF as described above. For *ptxR*, a DNA fragment extending from the transcriptional start site (356 nt upstream of the translational start codon) to 63 nt downstream of the start codon was amplified from PA14 genomic DNA using primers 12 and 13. For *pprB*, a fragment encompassing the entire 5′-UTR (75 nt) and the first 36 codons of the coding sequence was amplified using primers 22 and 23. PCR products were digested with *Nsi*I and *Nhe*I and cloned upstream of *sfGFP* in pXG10-SF, replacing the resident *lacZ* sequence and generating plasmids pXG10-*ptxR::sfGFP* and pXG10-*pprB::sfGFP*. The *P_LtetO-1_::ptxR::sfGFP* and *P_LtetO-1_::pprB::sfGFP* reporter cassettes were subsequently amplified using primers 14 and 15, digested with *Cla*I and *Xba*I, and cloned into pBBR1-MCS5, yielding plasmids pBBR1-*ptxR::sfGFP* and pBBR1-*pprB::sfGFP*, respectively. All constructs were verified by Sanger sequencing.

### HiBiT reporter assays

GssP translation was quantified using the Nano-Glo® HiBiT Lytic Detection System (Promega) following the manufacturer’s instructions. Overnight cultures were normalized to an OD_600_ of 2.0, and 50 μL of cell suspension was mixed with an equal volume of freshly prepared Nano-Glo® HiBiT Lytic Reagent. After incubation for 10 min at room temperature to allow cell lysis and complementation of the HiBiT peptide with LgBiT, luminescence was then measured using an EnSight Multimode Plate Reader (PerkinElmer) and expressed as arbitrary units (AU). Assays were performed with at least three independent biological replicates.

### Fluorescence assays of *sfGFP* translational reporter fusions

The assays of fluorescence produced by *sfGFP* translational reporter fusions were carried out as previously described^64,65^. Briefly, strains carrying sfGFP translational fusions were inoculated into 5 mL of LB medium in 15-mL culture tubes at an initial OD_600_ of 0.1 and incubated at 37°C with rotary shaking. Samples were collected after 6 and 24 h of growth. Cells were harvested by centrifugation, washed twice with PBS (10 mM Na_3_PO_4_, 150 mM NaCl), and resuspended in the same buffer to an OD_600_ of 1.0. Cell suspensions were subsequently serially diluted to obtain OD_600_ values of 0.75, 0.5, and 0.25. Aliquots (200 μL) of each dilution were transferred to black, clear-bottom, flat-bottom 96-well polystyrene microplates (Corning). For each experimental condition, at least three independent biological replicates were analyzed. Absorbance (Abs_595_) and fluorescence intensity (FI_485/535_; excitation/emission wavelengths of 485/535 nm) were measured using an EnSight Multimode Plate Reader (PerkinElmer) operated with Kaleido software. GFP activity was expressed in arbitrary units (AU) as the ratio of FI_485/535_ to Abs_595_.

### RNA isolation and analysis

Total RNA was isolated from *P. aeruginosa* cultures grown under LSha or CBio conditions as described previously^45^. For LSha cultures, bacterial cells from 2-10 mL cultures were harvested by centrifugation, resuspended in RNAprotect Cell Reagent (Qiagen), incubated for 5 min at room temperature, pelleted by centrifugation, and stored at -80°C until use. For CBio samples, bacterial biomass was scraped directly from agar plates, resuspended in RNAprotect Bacteria Reagent, and treated as LSha samples. Cell pellets were resuspended in TE-lysozyme buffer (10 mM Tris-HCl, 1 mM EDTA, 1 mg/mL lysozyme, pH 7.5), incubated at room temperature for 5 min, and lysed with QIAzol Lysis Reagent (Qiagen). Total RNA was extracted using the RNeasy Mini Kit (Qiagen) according to the manufacturer’s instructions, including RNase-free DNase I in-column treatment. Samples used for GssA wt and GssA *mut* quantification were extracted with the miRNeasy kit (Qiagen) to enrich small RNAs (<200 nt), as described in the manufacturer’s protocol. RNA concentration and purity were assessed using a BioPhotometer (Eppendorf). Only samples with an A_260_/A_280_ ratio ranging from 2.00 to 2.10 were used. RNA integrity was evaluated by electrophoresis on denaturing 7 M urea 6% acrylamide gels, confirming the absence of RNA degradation. To further minimize genomic DNA contamination, 5 μg of RNA were treated with RQ1 DNase (Promega) following the manufacturer’s instructions.

Northern blot analyses were performed as described previously^66^. 5–10 μg of total RNA were separated on 6% denaturing polyacrylamide gels containing 7 M urea and transferred onto GeneScreen Plus nylon membranes (PerkinElmer) using a semi-dry electroblotter (Fastblot B33, Biometra) at 25 V and 400 mA for 1 h and subsequently UV-crosslinked using a Stratalinker 1800 UV Crosslinker (Stratagene). Membranes were hybridized with a biotinylated anti-GssA probe (oligo 34) using the North2South Chemiluminescent Hybridization and Detection Kit (ThermoFisher) according to the manufacturer’s instructions. After incubation with streptavidin-HRP conjugate, chemiluminescent signals were generated using luminol/enhancer and stable peroxide solutions and acquired with a ChemiDoc Touch Imaging System (Bio-Rad). 5S rRNA probed with oligo 35 was used as a loading control.

Quantitative reverse transcription PCR (RT-qPCR) was performed as described previously^45^. cDNA synthesis was carried out using 3 μg of DNase-treated RNA, SuperScript III Reverse Transcriptase (Invitrogen), and random hexamer primers (Invitrogen) according to the manufacturer’s instructions. No-reverse transcription (no-RT) controls were included for each sample to assess residual genomic DNA contamination. Successful reverse transcription was verified by PCR, using target-specific primers, confirming on agarose gels the presence of the expected band in cDNA samples and the absence of amplification in no-RT controls. RT-qPCR was performed using TB Green PCR Master Mix (Takara) in 15 μL reactions on a CFX Connect Real-Time System (Bio-Rad). Each reaction contained the cDNA template, gene-specific primers, and master mix according to the manufacturer’s recommendations. The oligo pairs used for amplification were as follows. 24/25 for *gssA*, 26/27 for *hfq*, and 28/29 for 16S. Primer specificity was verified by melting curve analysis, and no amplification was observed in negative controls. Thermal cycling conditions consisted of an initial denaturation at 95°C for 5 min followed by 39 cycles of amplification at 95°C for 15 s, 58°C for 20 s, and 72.5°C for 30 s. All reactions were performed in technical triplicate using RNA extracted from three independent biological replicates. The calculation of the relative expression of the analyzed genes in each strain was performed using the comparative *C*_t_ method^67^. Gene expression levels were normalized to 16S ribosomal RNA as the reference gene (Δ*C*_t_). For the overall comparison of mRNA levels, relative expression values were calculated as 2^-ΔCt^.

### Biofilm quantification using the peg-lid assay

Biofilm formation was quantified using the peg-lid assay^68^. Overnight cultures were diluted to an OD_600_ of 0.001 in 200 μL of Brain Heart Infusion (BHI) medium and inoculated into 96-well microtiter plates fitted with peg lids. Plates were incubated at 37 °C with shaking for 48 h. Peg lids were then removed aseptically, washed with phosphate-buffered saline (PBS) to remove non-adherent cells, and stained with 0.2% (w/v) crystal violet for 15 min. Following three washes with PBS, peg lids were air-dried for 10 min, and bound crystal violet was solubilized in 30% (v/v) acetic acid. Absorbance was measured at 550 nm using an EnSight plate reader. To minimize inter-plate variability, values were normalized to the mean absorbance of the wild-type controls included on each plate.

### Statistical analysis and reproducibility

Statistical analyses were performed using GraphPad Prism (version 10; GraphPad Software). All experiments were conducted with at least three independent biological replicates (*n* ≥ 3), except for the RT-qPCR quantification of *hfq* mRNA, which was performed across two independent biological replicates (*n* = 2) processed in parallel; exact *n* values for each experiment are specified in the corresponding figure legends. For *n* ≥ 3, data are presented as the mean ± s.d., whereas for *n* = 2, bars represent the mean alongside individual paired replicate values without error bars.

Because experimental groups frequently exhibited heterogeneous variances across strains, constructs, and growth conditions, parametric comparisons between two groups were performed directly using two-tailed Welch’s *t*-tests (which do not assume equal standard deviations). Where multiple pairwise comparisons were conducted within an experiment, multiplicity-adjusted *P* values were calculated using the Holm–Šídák method. For paired assays across independent biological replicates, statistical significance was evaluated using a two-tailed ratio paired t-test. RT-qPCR data were analyzed on log-scale Δ*C*t values (normalized to 16S rRNA) rather than linearized 2^−Δ^*^C^*^t^ values using either a two-tailed Welch’s t-test or a randomized-block two-way ANOVA with biological replicate as the blocking factor followed by Šídák’s multiple comparisons test. *P* values (or multiplicity-adjusted *P* values) are reported in the figure legends, and statistical significance thresholds are denoted as *P* < 0.05 (*), *P* < 0.01 (**), *P* < 0.001 (***), and *P* < 0.0001 (****).

## Supporting information

Supplementary Figs S1_S2_S3_S4_S5_Tabs S2_S3

## Additional information

Supplementary information is available as separate files: Supplementary Table S1 and a Supplementary Information file containing Supplementary Figures S1-S5 and Supplementary Tables S2 and S3.

## Data Availability

All data supporting the findings of this study are available within the paper and its Supplementary Information. Source data will be provided with this paper upon acceptance.

## Author contributions

T.B. contributed Investigation, Conceptualization, Formal analysis, Data curation, Supervision, Writing-original draft, Writing-review & editing. E.M. contributed Conceptualization, Funding acquisition, Writing-review & editing. G.B. contributed Conceptualization, Formal analysis, Funding acquisition, Supervision, Writing-review & editing. S.F. contributed Investigation, Conceptualization, Formal analysis, Data curation, Supervision, Writing-original draft, Writing-review & editing.

