## Supplementary Table S1 for "The small RNA GssA and its encoded microprotein GssP constitute a regulatory module controlling biofilm formation in *Pseudomonas aeruginosa*"

| sequence identifier | Replicon Name | enome accession numbe | aligned UCBPP-PA14 *gssA* Start | aligned UCBPP-PA14 *gssA* Stop | Subject Start | Subject Stop | Alignment Length | % Identity | E-value | Gaps | Mismat | Bit Score |
|---|---|---|---|---|---|---|---|---|---|---|---|---|
| 1 | Pseudomonas aeruginosa UCBPP-PA14 (chromosome) | NC_008463 | 1 | 249 | 3515379 | 3515627 | 249 | 100 | 0 | 0 | 0 | 4600 |
| 2 | Pseudomonas aeruginosa PA14, isolate Beta (chromosome) | NZ_CP104983.1 | 1 | 249 | 3515353 | 3515601 | 249 | 100 | 0 | 0 | 0 | 4600 |
| 3 | Pseudomonas aeruginosa MA3, isolate DTU_MIE (chromosome) | NZ_CP127126.1 | 1 | 249 | 3518057 | 3518305 | 249 | 100 | 0 | 0 | 0 | 4600 |
| 4 | Pseudomonas aeruginosa PA14 (chromosome) | NZ_CP104985.1 | 1 | 249 | 3515353 | 3515601 | 249 | 100 | 0 | 0 | 0 | 4600 |
| 5 | Pseudomonas aeruginosa PA14, isolate Delta (chromosome) | NZ_CP104981.1 | 1 | 249 | 3515353 | 3515601 | 249 | 100 | 0 | 0 | 0 | 4600 |
| 6 | Pseudomonas aeruginosa PA14, isolate Gamma (chromosome) | NZ_CP104982.1 | 1 | 249 | 3515355 | 3515603 | 249 | 100 | 0 | 0 | 0 | 4600 |
| 7 | Pseudomonas aeruginosa PA14, isolate Epsilon (chromosome) | NZ_CP104980.1 | 1 | 249 | 3515353 | 3515601 | 249 | 100 | 0 | 0 | 0 | 4600 |
| 8 | Pseudomonas aeruginosa Fe8-1 (chromosome) | NZ_CP128505.1 | 1 | 249 | 3457171 | 3457419 | 249 | 100 | 0 | 0 | 0 | 4600 |
| 9 | Pseudomonas aeruginosa 2021CK-01851 (chromosome) | NZ_CP124654.1 | 1 | 249 | 3526202 | 3526450 | 249 | 100 | 0 | 0 | 0 | 4600 |
| 10 | Pseudomonas aeruginosa 2020CK-00185 (chromosome) | NZ_CP124646.1 | 1 | 249 | 3210190 | 3209942 | 249 | 100 | 0 | 0 | 0 | 4600 |
| 11 | Pseudomonas aeruginosa PALA37 (chromosome) | NZ_CP109850.1 | 1 | 249 | 5364032 | 5363784 | 249 | 100 | 0 | 0 | 0 | 4600 |
| 12 | Pseudomonas aeruginosa WTJH6 (chromosome) | NZ_CP104586.1 | 1 | 249 | 6259293 | 6259045 | 249 | 100 | 0 | 0 | 0 | 4600 |
| 13 | Pseudomonas aeruginosa PALA26 (chromosome) | NZ_CP109835.1 | 1 | 249 | 3651547 | 3651795 | 249 | 100 | 0 | 0 | 0 | 4600 |
| 14 | Pseudomonas aeruginosa NY7610 (chromosome) | NZ_CP096913.1 | 1 | 249 | 3756550 | 3756798 | 249 | 100 | 0 | 0 | 0 | 4600 |
| 15 | Pseudomonas aeruginosa NY8709 (chromosome) | NZ_CP096822.1 | 1 | 249 | 3639741 | 3639989 | 249 | 100 | 0 | 0 | 0 | 4600 |
| 16 | Pseudomonas aeruginosa CI27 (chromosome) | NZ_CP047643.1 | 1 | 249 | 3636407 | 3636655 | 249 | 100 | 0 | 0 | 0 | 4600 |
| 17 | Pseudomonas aeruginosa R20-14 (CP094851.1) | NZ_CP094851.1 | 1 | 249 | 3449713 | 3449961 | 249 | 100 | 0 | 0 | 0 | 4600 |
| 18 | Pseudomonas aeruginosa PA1609 (chromosome) | NZ_CP090649.1 | 1 | 249 | 3572228 | 3572476 | 249 | 100 | 0 | 0 | 0 | 4600 |
| 19 | Pseudomonas aeruginosa H02 (CP093032.1) | NZ_CP093032.1 | 1 | 249 | 3873282 | 3873530 | 249 | 100 | 0 | 0 | 0 | 4600 |
| 20 | Pseudomonas aeruginosa isolate KB-PA_3 (chromosome) | NZ_CP086016.1 | 1 | 249 | 3341194 | 3340946 | 249 | 100 | 0 | 0 | 0 | 4600 |
| 21 | Pseudomonas aeruginosa NY3045 (chromosome) | NZ_CP059995.1 | 1 | 249 | 3711287 | 3711535 | 249 | 100 | 0 | 0 | 0 | 4600 |
| 22 | Pseudomonas aeruginosa 519119 (chromosome) | NZ_CP041773.1 | 1 | 249 | 6155515 | 6155763 | 249 | 100 | 0 | 0 | 0 | 4600 |
| 23 | Pseudomonas aeruginosa PA-VAP-4 (chromosome) | NZ_CP028368.1 | 1 | 249 | 4751613 | 4751365 | 249 | 100 | 0 | 0 | 0 | 4600 |
| 24 | Pseudomonas aeruginosa PA-VAP-3 (chromosome) | NZ_CP028330.1 | 1 | 249 | 6130670 | 6130422 | 249 | 100 | 0 | 0 | 0 | 4600 |
| 25 | Pseudomonas aeruginosa H26023 (chromosome) | NZ_CP033685.1 | 1 | 249 | 3764561 | 3764809 | 249 | 100 | 0 | 0 | 0 | 4600 |
| 26 | Pseudomonas aeruginosa W16407 (chromosome) | NZ_CP008869 | 1 | 249 | 2645210 | 2645458 | 249 | 100 | 0 | 0 | 0 | 4600 |
| 27 | Pseudomonas aeruginosa L10 (chromosome) | NZ_CP019338 | 1 | 249 | 3651238 | 3651486 | 249 | 100 | 0 | 0 | 0 | 4600 |
| 28 | Pseudomonas aeruginosa isolate PA14Or_reads (chromosome) | NZ_LT608330 | 1 | 249 | 3518539 | 3518787 | 249 | 100 | 0 | 0 | 0 | 4600 |
| 29 | Pseudomonas aeruginosa 8380 (chromosome) | NZ_AP014839 | 1 | 249 | 3645962 | 3646210 | 249 | 100 | 0 | 0 | 0 | 4600 |
| 30 | Pseudomonas aeruginosa isolate M37351 (chromosome) | NZ_CP008863 | 1 | 249 | 6689772 | 6689524 | 249 | 100 | 0 | 0 | 0 | 4600 |
| 31 | Pseudomonas aeruginosa DSM 50071 (chromosome) | NZ_CP012001 | 1 | 249 | 3392599 | 3392847 | 249 | 100 | 0 | 0 | 0 | 4600 |
| 32 | Pseudomonas aeruginosa PSE305 (chromosome) | NZ_HG974234 | 1 | 249 | 2021735 | 2021487 | 249 | 100 | 0 | 0 | 0 | 4600 |
| 33 | Pseudomonas aeruginosa PA14, isolate Alpha (chromosome) | NZ_CP104984.1 | 1 | 249 | 3515353 | 3515601 | 249 | 100 | 0 | 0 | 0 | 4600 |
| 34 | Pseudomonas mosselii BS011 (chromosome) | NZ_CP023299 | 1 | 249 | 1920323 | 1920075 | 249 | 98.394 | 0 | 0 | 4 | 4380 |
| 35 | Pseudomonas chlororaphis subsp. aurantiaca zm-1 (chromosome) | NZ_CP048051.1 | 1 | 246 | 2381540 | 2381785 | 246 | 96.341 | 0 | 0 | 9 | 4050 |
| 36 | Pseudomonas aeruginosa LYT4 (chromosome) | NZ_CP052759.1 | 1 | 245 | 2530730 | 2530974 | 245 | 96.327 | 0 | 0 | 9 | 4030 |
| 37 | Pseudomonas fluorescens L321 (chromosome) | NZ_CP015637 | 1 | 246 | 3866064 | 3865819 | 246 | 95.935 | 0 | 0 | 10 | 3990 |
| 38 | Pseudomonas fluorescens L111 (chromosome) | NZ_CP015638 | 1 | 246 | 3901790 | 3902035 | 246 | 95.935 | 0 | 0 | 10 | 3990 |
| 39 | Pseudomonas sp FDAARGOS_380 (chromosome) | NZ_CP023969 | 1 | 246 | 2864788 | 2864543 | 246 | 95.935 | 0 | 0 | 10 | 3990 |
| 40 | Pseudomonas synxantha R6-28-08 (chromosome) | NZ_CP027756.1 | 1 | 246 | 5577573 | 5577818 | 246 | 95.935 | 0 | 0 | 10 | 3990 |
| 41 | Pseudomonas qingdaonensis S-1 (chromosome) | NZ_CP074676.1 | 1 | 241 | 3574473 | 3574233 | 241 | 95.021 | 0 | 0 | 12 | 3790 |
| 42 | Pseudomonas fluorescens PH.SM (chromosome) | NZ_CP128260.1 | 1 | 242 | 2492718 | 2492959 | 242 | 94.628 | 0 | 0 | 13 | 3750 |
| 43 | Pseudomonas rhodesiae FP69 (chromosome) | NZ_CP117428.1 | 1 | 244 | 4403653 | 4403411 | 245 | 92.245 | 0 | 3 | 16 | 3440 |
| 44 | Pseudomonas syringae pv. syringae B728a (chromosome) | NC_007005 | 1 | 245 | 3214723 | 3214965 | 247 | 86.235 | 0 | 6 | 28 | 2630 |
| 45 | Pseudomonas mendocina NCTC10897 (ERS956176SCcontig000001) | NZ_LR134290.1 | 1 | 244 | 1723689 | 1723450 | 246 | 84.959 | 0 | 8 | 29 | 2430 |
| 46 | Pseudomonas fragi D12 (chromosome) | NZ_CP104861.1 | 49 | 241 | 3412390 | 3412199 | 197 | 76.65 | 9.24E-17 | 9 | 37 | 1000 |
| 47 | Pseudomonas fuscovaginae LMG 2158 (chromosome) | NZ_LT629972 | 49 | 242 | 2793102 | 2793295 | 197 | 73.096 | 0.00000337 | 6 | 47 | 658 |
| 48 | Pseudomonas atacamensis B21-045 (chromosome) | NZ_CP087171.1 | 49 | 242 | 1434761 | 1434953 | 199 | 72.864 | 0.000564 | 11 | 43 | 584 |
| 49 | Pseudomonas putida GIMC5401:PPKH-115 (chromosome) | NZ_CP060529.1 | 49 | 242 | 4577556 | 4577363 | 197 | 72.081 | 0.00073 | 6 | 49 | 547 |
| 50 | Pseudomonas syringae pv. tagetis ICMP 4091 (chromosome) | NZ_CP092923.1 | 49 | 242 | 4594824 | 4594630 | 198 | 72.222 | 0.00073 | 7 | 48 | 547 |

| Aligned part of UCBPP-PA14 *gssA* sequence |
| --- |
| GCAGCTACCACCCAAGGGCTCTCCTTCCTGCCTGGCACTCATCTGCTCGCTTTGCACGTGGGGTGTAAAGGCTATCAGCGGCCCGCTGAGATCAGATGGAGAATACGCCATGACCGATCATGGGAAAGTTGTCTTGGTTCGCCAGTACAACCGTTTCCGGTTTGGGCAATGGGAAACCGTGTGCATGCACATGCGCTCCCTACCGCGCCGGTAATTGAAC[illegible] |
| GCAGCTACCACCCAAGGGCTCTCCTTCCTGCCTGGCACTCATCTGCTCGCTTTGCACGTGGGGTGTAAAGGCTATCAGCGGCCCGCTGAGATCAGATGGAGAATACGCCATGACCGATCATGGGAAAGTTGTCTTGGTTCGCCAGTACAACCGTTTCCGGTTTGGGCAATGGGAAACCGTGTGCATGCACATGCGCTCCCTACCGCGCCGGTAATTGAAC[illegible] |
| GCAGCTACCACCCAAGGGCTCTCCTTCCTGCCTGGCACTCATCTGCTCGCTTTGCACGTGGGGTGTAAAGGCTATCAGCGGCCCGCTGAGATCAGATGGAGAATACGCCATGACCGATCATGGGAAAGTTGTCTTGGTTCGCCAGTACAACCGTTTCCGGTTTGGGCAATGGGAAACCGTGTGCATGCACATGCGCTCCCTACCGCGCCGGTAATTGAAC[illegible] |
| GCAGCTACCACCCAAGGGCTCTCCTTCCTGCCTGGCACTCATCTGCTCGCTTTGCACGTGGGGTGTAAAGGCTATCAGCGGCCCGCTGAGATCAGATGGAGAATACGCCATGACCGATCATGGGAAAGTTGTCTTGGTTCGCCAGTACAACCGTTTCCGGTTTGGGCAATGGGAAACCGTGTGCATGCACATGCGCTCCCTACCGCGCCGGTAATTGAAC[illegible] |
| GCAGCTACCACCCAAGGGCTCTCCTTCCTGCCTGGCACTCATCTGCTCGCTTTGCACGTGGGGTGTAAAGGCTATCAGCGGCCCGCTGAGATCAGATGGAGAATACGCCATGACCGATCATGGGAAAGTTGTCTTGGTTCGCCAGTACAACCGTTTCCGGTTTGGGCAATGGGAAACCGTGTGCATGCACATGCGCTCCCTACCGCGCCGGTAATTGAAC[illegible] |
| GCAGCTACCACCCAAGGGCTCTCCTTCCTGCCTGGCACTCATCTGCTCGCTTTGCACGTGGGGTGTAAAGGCTATCAGCGGCCCGCTGAGATCAGATGGAGAATACGCCATGACCGATCATGGGAAAGTTGTCTTGGTTCGCCAGTACAACCGTTTCCGGTTTGGGCAATGGGAAACCGTGTGCATGCACATGCGCTCCCTACCGCGCCGGTAATTGAAC[illegible] |
| GCAGCTACCACCCAAGGGCTCTCCTTCCTGCCTGGCACTCATCTGCTCGCTTTGCACGTGGGGTGTAAAGGCTATCAGCGGCCCGCTGAGATCAGATGGAGAATACGCCATGACCGATCATGGGAAAGTTGTCTTGGTTCGCCAGTACAACCGTTTCCGGTTTGGGCAATGGGAAACCGTGTGCATGCACATGCGCTCCCTACCGCGCCGGTAATTGAAC[illegible] |
| GCAGCTACCACCCAAGGGCTCTCCTTCCTGCCTGGCACTCATCTGCTCGCTTTGCACGTGGGGTGTAAAGGCTATCAGCGGCCCGCTGAGATCAGATGGAGAATACGCCATGACCGATCATGGGAAAGTTGTCTTGGTTCGCCAGTACAACCGTTTCCGGTTTGGGCAATGGGAAACCGTGTGCATGCACATGCGCTCCCTACCGCGCCGGTAATTGAAC[illegible] |
| GCAGCTACCACCCAAGGGCTCTCCTTCCTGCCTGGCACTCATCTGCTCGCTTTGCACGTGGGGTGTAAAGGCTATCAGCGGCCCGCTGAGATCAGATGGAGAATACGCCATGACCGATCATGGGAAAGTTGTCTTGGTTCGCCAGTACAACCGTTTCCGGTTTGGGCAATGGGAAACCGTGTGCATGCACATGCGCTCCCTACCGCGCCGGTAATTGAAC[illegible] |
| GCAGCTACCACCCAAGGGCTCTCCTTCCTGCCTGGCACTCATCTGCTCGCTTTGCACGTGGGGTGTAAAGGCTATCAGCGGCCCGCTGAGATCAGATGGAGAATACGCCATGACCGATCATGGGAAAGTTGTCTTGGTTCGCCAGTACAACCGTTTCCGGTTTGGGCAATGGGAAACCGTGTGCATGCACATGCGCTCCCTACCGCGCCGGTAATTGAAC[illegible] |
| GCAGCTACCACCCAAGGGCTCTCCTTCCTGCCTGGCACTCATCTGCTCGCTTTGCACGTGGGGTGTAAAGGCTATCAGCGGCCCGCTGAGATCAGATGGAGAATACGCCATGACCGATCATGGGAAAGTTGTCTTGGTTCGCCAGTACAACCGTTTCCGGTTTGGGCAATGGGAAACCGTGTGCATGCACATGCGCTCCCTACCGCGCCGGTAATTGAAC[illegible] |
| GCAGCTACCACCCAAGGGCTCTCCTTCCTGCCTGGCACTCATCTGCTCGCTTTGCACGTGGGGTGTAAAGGCTATCAGCGGCCCGCTGAGATCAGATGGAGAATACGCCATGACCGATCATGGGAAAGTTGTCTTGGTTCGCCAGTACAACCGTTTCCGGTTTGGGCAATGGGAAACCGTGTGCATGCACATGCGCTCCCTACCGCGCCGGTAATTGAAC[illegible] |
| GCAGCTACCACCCAAGGGCTCTCCTTCCTGCCTGGCACTCATCTGCTCGCTTTGCACGTGGGGTGTAAAGGCTATCAGCGGCCCGCTGAGATCAGATGGAGAATACGCCATGACCGATCATGGGAAAGTTGTCTTGGTTCGCCAGTACAACCGTTTCCGGTTTGGGCAATGGGAAACCGTGTGCATGCACATGCGCTCCCTACCGCGCCGGTAATTGAAC[illegible] |
| GCAGCTACCACCCAAGGGCTCTCCTTCCTGCCTGGCACTCATCTGCTCGCTTTGCACGTGGGGTGTAAAGGCTATCAGCGGCCCGCTGAGATCAGATGGAGAATACGCCATGACCGATCATGGGAAAGTTGTCTTGGTTCGCCAGTACAACCGTTTCCGGTTTGGGCAATGGGAAACCGTGTGCATGCACATGCGCTCCCTACCGCGCCGGTAATTGAAC[illegible] |
| GCAGCTACCACCCAAGGGCTCTCCTTCCTGCCTGGCACTCATCTGCTCGCTTTGCACGTGGGGTGTAAAGGCTATCAGCGGCCCGCTGAGATCAGATGGAGAATACGCCATGACCGATCATGGGAAAGTTGTCTTGGTTCGCCAGTACAACCGTTTCCGGTTTGGGCAATGGGAAACCGTGTGCATGCACATGCGCTCCCTACCGCGCCGGTAATTGAAC[illegible] |
| GCAGCTACCACCCAAGGGCTCTCCTTCCTGCCTGGCACTCATCTGCTCGCTTTGCACGTGGGGTGTAAAGGCTATCAGCGGCCCGCTGAGATCAGATGGAGAATACGCCATGACCGATCATGGGAAAGTTGTCTTGGTTCGCCAGTACAACCGTTTCCGGTTTGGGCAATGGGAAACCGTGTGCATGCACATGCGCTCCCTACCGCGCCGGTAATTGAAC[illegible] |
| GCAGCTACCACCCAAGGGCTCTCCTTCCTGCCTGGCACTCATCTGCTCGCTTTGCACGTGGGGTGTAAAGGCTATCAGCGGCCCGCTGAGATCAGATGGAGAATACGCCATGACCGATCATGGGAAAGTTGTCTTGGTTCGCCAGTACAACCGTTTCCGGTTTGGGCAATGGGAAACCGTGTGCATGCACATGCGCTCCCTACCGCGCCGGTAATTGAAC[illegible] |
| GCAGCTACCACCCAAGGGCTCTCCTTCCTGCCTGGCACTCATCTGCTCGCTTTGCACGTGGGGTGTAAAGGCTATCAGCGGCCCGCTGAGATCAGATGGAGAATACGCCATGACCGATCATGGGAAAGTTGTCTTGGTTCGCCAGTACAACCGTTTCCGGTTTGGGCAATGGGAAACCGTGTGCATGCACATGCGCTCCCTACCGCGCCGGTAATTGAAC[illegible] |
| GCAGCTACCACCCAAGGGCTCTCCTTCCTGCCTGGCACTCATCTGCTCGCTTTGCACGTGGGGTGTAAAGGCTATCAGCGGCCCGCTGAGATCAGATGGAGAATACGCCATGACCGATCATGGGAAAGTTGTCTTGGTTCGCCAGTACAACCGTTTCCGGTTTGGGCAATGGGAAACCGTGTGCATGCACATGCGCTCCCTACCGCGCCGGTAATTGAAC[illegible] |
| GCAGCTACCACCCAAGGGCTCTCCTTCCTGCCTGGCACTCATCTGCTCGCTTTGCACGTGGGGTGTAAAGGCTATCAGCGGCCCGCTGAGATCAGATGGAGAATACGCCATGACCGATCATGGGAAAGTTGTCTTGGTTCGCCAGTACAACCGTTTCCGGTTTGGGCAATGGGAAACCGTGTGCATGCACATGCGCTCCCTACCGCGCCGGTAATTGAAC[illegible] |
| GCAGCTACCACCCAAGGGCTCTCCTTCCTGCCTGGCACTCATCTGCTCGCTTTGCACGTGGGGTGTAAAGGCTATCAGCGGCCCGCTGAGATCAGATGGAGAATACGCCATGACCGATCATGGGAAAGTTGTCTTGGTTCGCCAGTACAACCGTTTCCGGTTTGGGCAATGGGAAACCGTGTGCATGCACATGCGCTCCCTACCGCGCCGGTAATTGAAC[illegible] |
| GCAGCTACCACCCAAGGGCTCTCCTTCCTGCCTGGCACTCATCTGCTCGCTTTGCACGTGGGGTGTAAAGGCTATCAGCGGCCCGCTGAGATCAGATGGAGAATACGCCATGACCGATCATGGGAAAGTTGTCTTGGTTCGCCAGTACAACCGTTTCCGGTTTGGGCAATGGGAAACCGTGTGCATGCACATGCGCTCCCTACCGCGCCGGTAATTGAAC[illegible] |
| GCAGCTACCACCCAAGGGCTCTCCTTCCTGCCTGGCACTCATCTGCTCGCTTTGCACGTGGGGTGTAAAGGCTATCAGCGGCCCGCTGAGATCAGATGGAGAATACGCCATGACCGATCATGGGAAAGTTGTCTTGGTTCGCCAGTACAACCGTTTCCGGTTTGGGCAATGGGAAACCGTGTGCATGCACATGCGCTCCCTACCGCGCCGGTAATTGAAC[illegible] |
| GCAGCTACCACCCAAGGGCTCTCCTTCCTGCCTGGCACTCATCTGCTCGCTTTGCACGTGGGGTGTAAAGGCTATCAGCGGCCCGCTGAGATCAGATGGAGAATACGCCATGACCGATCATGGGAAAGTTGTCTTGGTTCGCCAGTACAACCGTTTCCGGTTTGGGCAATGGGAAACCGTGTGCATGCACATGCGCTCCCTACCGCGCCGGTAATTGAAC[illegible] |
| GCAGCTACCACCCAAGGGCTCTCCTTCCTGCCTGGCACTCATCTGCTCGCTTTGCACGTGGGGTGTAAAGGCTATCAGCGGCCCGCTGAGATCAGATGGAGAATACGCCATGACCGATCATGGGAAAGTTGTCTTGGTTCGCCAGTACAACCGTTTCCGGTTTGGGCAATGGGAAACCGTGTGCATGCACATGCGCTCCCTACCGCGCCGGTAATTGAAC[illegible] |
| GCAGCTACCACCCAAGGGCTCTCCTTCCTGCCTGGCACTCATCTGCTCGCTTTGCACGTGGGGTGTAAAGGCTATCAGCGGCCCGCTGAGATCAGATGGAGAATACGCCATGACCGATCATGGGAAAGTTGTCTTGGTTCGCCAGTACAACCGTTTCCGGTTTGGGCAATGGGAAACCGTGTGCATGCACATGCGCTCCCTACCGCGCCGGTAATTGAAC[illegible] |
| GCAGCTACCACCCAAGGGCTCTCCTTCCTGCCTGGCACTCATCTGCTCGCTTTGCACGTGGGGTGTAAAGGCTATCAGCGGCCCGCTGAGATCAGATGGAGAATACGCCATGACCGATCATGGGAAAGTTGTCTTGGTTCGCCAGTACAACCGTTTCCGGTTTGGGCAATGGGAAACCGTGTGCATGCACATGCGCTCCCTACCGCGCCGGTAATTGAAC[illegible] |
| GCAGCTACCACCCAAGGGCTCTCCTTCCTGCCTGGCACTCATCTGCTCGCTTTGCACGTGGGGTGTAAAGGCTATCAGCGGCCCGCTGAGATCAGATGGAGAATACGCCATGACCGATCATGGGAAAGTTGTCTTGGTTCGCCAGTACAACCGTTTCCGGTTTGGGCAATGGGAAACCGTGTGCATGCACATGCGCTCCCTACCGCGCCGGTAATTGAAC[illegible] |
| GCAGCTACCACCCAAGGGCTCTCCTTCCTGCCTGGCACTCATCTGCTCGCTTTGCACGTGGGGTGTAAAGGCTATCAGCGGCCCGCTGAGATCAGATGGAGAATACGCCATGACCGATCATGGGAAAGTTGTCTTGGTTCGCCAGTACAACCGTTTCCGGTTTGGGCAATGGGAAACCGTGTGCATGCACATGCGCTCCCTACCGCGCCGGTAATTGAAC[illegible] |
| GCAGCTACCACCCAAGGGCTCTCCTTCCTGCCTGGCACTCATCTGCTCGCTTTGCACGTGGGGTGTAAAGGCTATCAGCGGCCCGCTGAGATCAGATGGAGAATACGCCATGACCGATCATGGGAAAGTTGTCTTGGTTCGCCAGTACAACCGTTTCCGGTTTGGGCAATGGGAAACCGTGTGCATGCACATGCGCTCCCTACCGCGCCGGTAATTGAAC[illegible] |
| GCAGCTACCACCCAAGGGCTCTCCTTCCTGCCTGGCACTCATCTGCTCGCTTTGCACGTGGGGTGTAAAGGCTATCAGCGGCCCGCTGAGATCAGATGGAGAATACGCCATGACCGATCATGGGAAAGTTGTCTTGGTTCGCCAGTACAACCGTTTCCGGTTTGGGCAATGGGAAACCGTGTGCATGCACATGCGCTCCCTACCGCGCCGGTAATTGAAC[illegible] |
| GCAGCTACCACCCAAGGGCTCTCCTTCCTGCCTGGCACTCATCTGCTCGCTTTGCACGTGGGGTGTAAAGGCTATCAGCGGCCCGCTGAGATCAGATGGAGAATACGCCATGACCGATCATGGGAAAGTTGTCTTGGTTCGCCAGTACAACCGTTTCCGGTTTGGGCAATGGGAAACCGTGTGCATGCACATGCGCTCCCTACCGCGCCGGTAATTGAAC[illegible] |
| GCAGCTACCACCCAAGGGCTCTCCTTCCTGCCTGGCACTCATCTGCTCGCTTTGCACGTGGGGTGTAAAGGCTATCAGCGGCCCGCTGAGATCAGATGGAGAATACGCCATGACCGATCATGGGAAAGTTGTCTTGGTTCGCCAGTACAACCGTTTCCGGTTTGGGCAATGGGAAACCGTGTGCATGCACATGCGCTCCCTACCGCGCCGGTAATTGAAC[illegible] |
| GCAGCTACCACCCAAGGGCTCTCCTTCCTGCCTGGCACTCATCTGCTCGCTTTGCACGTGGGGTGTAAAGGCTATCAGCGGCCCGCTGAGATCAGATGGAGAATACGCCATGACCGATCATGGGAAAGTTGTCTTGGTTCGCCAGTACAACCGTTTCCGGTTTGGGCAATGGGAAACCGTGTGCATGCACATGCGCTCCCTACCGCGCCGGTAATTGAAC[illegible] |
| GCAGCTACCACCCAAGGGCTCTCCTTCCTGCCTGGCACTCATCTGCTCGCTTTGCACGTGGGGTGTAAAGGCTATCAGCGGCCCGCTGAGATCAGATGGAGAATACGCCATGACCGATCATGGGAAAGTTGTCTTGGTTCGCCAGTACAACCGTTTCCGGTTTGGGCAATGGGAAACCGTGTGCATGCACATGCGCTCCCTACCGCGCCGGTAATTGAAC[illegible] |
| GCAGCTACCACCCAAGGGCTCTCCTTCCTGCCTGGCACTCATCTGCTCGCTTTGCACGTGGGGTGTAAAGGCTATCAGCGGCCCGCTGAGATCAGATGGAGAATACGCCATGACCGATCATGGGAAAGTTGTCTTGGTTCGCCAGTACAACCGTTTCCGGTTTGGGCAATGGGAAACCGTGTGCATGCACATGCGCTCCCTACCGCGCCGGTAATTGAAC[illegible] |
| GCAGCTACCACCCAAGGGCTCTCCTTCCTGCCTGGCACTCATCTGCTCGCTTTGCACGTGGGGTGTAAAGGCTATCAGCGGCCCGCTGAGATCAGATGGAGAATACGCCATGACCGATCATGGGAAAGTTGTCTTGGTTCGCCAGTACAACCGTTTCCGGTTTGGGCAATGGGAAACCGTGTGCATGCACATGCGCTCCCTACCGCGCCGGTAATTGAAC[illegible] |
| GCAGCTACCACCCAAGGGCTCTCCTTCCTGCCTGGCACTCATCTGCTCGCTTTGCACGTGGGGTGTAAAGGCTATCAGCGGCCCGCTGAGATCAGATGGAGAATACGCCATGACCGATCATGGGAAAGTTGTCTTGGTTCGCCAGTACAACCGTTTCCGGTTTGGGCAATGGGAAACCGTGTGCATGCACATGCGCTCCCTACCGCGCCGGTAATTGAAC[illegible] |
| GCAGCTACCACCCAAGGGCTCTCCTTCCTGCCTGGCACTCATCTGCTCGCTTTGCACGTGGGGTGTAAAGGCTATCAGCGGCCCGCTGAGATCAGATGGAGAATACGCCATGACCGATCATGGGAAAGTTGTCTTGGTTCGCCAGTACAACCGTTTCCGGTTTGGGCAATGGGAAACCGTGTGCATGCACATGCGCTCCCTACCGCGCCGGTAATTGAAC[illegible] |
| GCAGCTACCACCCAAGGGCTCTCCTTCCTGCCTGGCACTCATCTGCTCGCTTTGCACGTGGGGTGTAAAGGCTATCAGCGGCCCGCTGAGATCAGATGGAGAATACGCCATGACCGATCATGGGAAAGTTGTCTTGGTTCGCCAGTACAACCGTTTCCGGTTTGGGCAATGGGAAACCGTGTGCATGCACATGCGCTCCCTACCGCGCCGGTAATTGAAC[illegible] |
| GCAGCTACCACCCAAGGGCTCTCCTTCCTGCCTGGCACTCATCTGCTCGCTTTGCACGTGGGGTGTAAAGGCTATCAGCGGCCCGCTGAGATCAGATGGAGAATACGCCATGACCGATCATGGGAAAGTTGTCTTGGTTCGCCAGTACAACCGTTTCCGGTTTGGGCAATGGGAAACCGTGTGCATGCACATGCGCTCCCTACCGCGCCGGTAATTGAAC[illegible] |
| GCAGCTACCACCCAAGGGCTCTCCTTCCTGCCTGGCACTCATCTGCTCGCTTTGCACGTGGGGTGTAAAGGCTATCAGCGGCCCGCTGAGATCAGATGGAGAATACGCCATGACCGATCATGGGAAAGTTGTCTTGGTTCGCCAGTACAACCGTTTCCGGTTTGGGCAATGGGAAACCGTGTGCATGCACATGCGCTCCCTACCGCGCCGGTAATTGAAC[illegible] |
| GCAGCTACCACCCAAGGGCTCTCCTTCCTGCCTGGCACTCATCTGCTCGCTTTGCACGTGGGGTGTAAAGGCTATCAGCGGCCCGCTGAGATCAGATGGAGAATACGCCATGACCGATCATGGGAAAGTTGTCTTGGTTCGCCAGTACAACCGTTTCCGGTTTGGGCAATGGGAAACCGTGTGCATGCACATGCGCTCCCTACCGCGCCGGTAATT-GAAC |
| GCAGCTACCACCCAAGGGCTCTCCTTCCTGCCTGGCACTCATCTGCTCGCTTTGCACGTGGGGTGTAAAGGCTATCAGCGGCCCGCTGAGATCAGATGGAGAATACGCCATGACCGATCATGGGAAAGTTGTCTTGGTTCGCCAGTACAACCGTTTCCGGTTTGGGCAATGGGAAACCGTGTGCATGCACATGCGCTCCCTACCGCGCCGGTAATTGAAC[illegible] |
| GCAGCTACCACCCAAGGGCTCTCCTTCCTGCCTGGCACTCATCTGCTCGCTTTGCACGTGGGGTGTAAAGGCTATCAGCGGCCCGCTGAGATCAGATGGAGAATACGCCATGACCGATCATGGGAAAGTTGTCTTGGTTCGCCAGTACAACCGTTTCCGGTTTGGGCAATGGGAAACCGTGTGCATGCACATGCGCTCCCTACCGCGCCGGTAATTGAAC[illegible] |
| GCTTTGCACGTGGGGTGTAAAGGCTATCAGCGGCC-CGCTGAGATCAGATGGAGA-ATACGCCATGACCGATCATGGGAAAGTTGT-CTTGGTTCGCCAGTACAACCGTTTCCGGTTTGGGCAATGGGAAACCGTGTGCATGCAC-ATGCGCTCCCTACCGCGCCGGTAATTGAACGTACCTAGGTGGTAGCTGCAC |
| GCTTTGCACGTGGGGTGTAAAGGCTATCAGC-GGC-CCGCTGAGATCAGATGGAGAATACGCCATGACCGATCATGGGAAAGTTGT-CTTGGTTCGCCAGTACAACCGTTTCCGGTTTGGGCAATGGGAAACCGTGTGCATGCACATGCGCTCCCTACCGCGCCGGTAATTGAACGTACCTAGGTGGTAGCTGCACT |
| GCTTTGCACGTGGGGTGTAAAGGCTATCAGCGGCCC-GCTGAGATCAGATGGAGAATACG-CCATGACCGATCATGGGAAAGTTGT-CTTGGTTCGCCAGTACAACCGTTTCCGGTTTGGGCAATGGGAAACCGTGTGCAT--GCACATGCGCTCCCTACCGCGCCGGTAATTGAACGTACCTAGGTGGTAGCTGCACT |
| GCTTTGCACGTGGGGTGTAAAGGCTATCAGC-GGC-CCGCTGAGATCAGATGGAGAATACGCCATGACCGATCATGGGAAAGTTGT-CTTGGTTCGCCAGTACAACCGTTTCCGGTTTGGGCAATGGGAAACCGTGTGCATGCACATGCGCTCCCTACCGCGCCGGTAATTGAACGTACCTAGGTGGTAGCTGCACT |
| GCTTTGCACGTGGGGTGTAAAGGCTATCAGC-GGC-CCGCTGAGATCAGATGGAGAATAC-GCCATGACCGATCATGGGAAAGTTGT-CTTGGTTCGCCAGTACAACCGTTTCCGGTTTGGGCAATGGGAAACCGTGTGCATGCACATGCGCTCCCTACCGCGCCGGTAATTGAACGTACCTAGGTGGTAGCTGCACT |

| Aligned part of subject sequence |
|---|
| GCAGCTACCACCCAAGGGCTCTCCTTCCTGCCTGGCACTCATCTGCTCGCTTTGCACGTGGGGTGTAAAGGCTATCAGCGGCCCGCTGAGATCAGATGGAGAATACGCCATGACCGATCATGGGAAAGTTGTCTTGGTTCGCCAGTACAACCGTTTCCGGTTTGGGCAATGGGAAACCGTGTGCATGCACATGCGCTCCCTACCGCGCCGGTAATTGAAC[illegible] |
| GCAGCTACCACCCAAGGGCTCTCCTTCCTGCCTGGCACTCATCTGCTCGCTTTGCACGTGGGGTGTAAAGGCTATCAGCGGCCCGCTGAGATCAGATGGAGAATACGCCATGACCGATCATGGGAAAGTTGTCTTGGTTCGCCAGTACAACCGTTTCCGGTTTGGGCAATGGGAAACCGTGTGCATGCACATGCGCTCCCTACCGCGCCGGTAATTGAAC[illegible] |
| GCAGCTACCACCCAAGGGCTCTCCTTCCTGCCTGGCACTCATCTGCTCGCTTTGCACGTGGGGTGTAAAGGCTATCAGCGGCCCGCTGAGATCAGATGGAGAATACGCCATGACCGATCATGGGAAAGTTGTCTTGGTTCGCCAGTACAACCGTTTCCGGTTTGGGCAATGGGAAACCGTGTGCATGCACATGCGCTCCCTACCGCGCCGGTAATTGAAC[illegible] |
| GCAGCTACCACCCAAGGGCTCTCCTTCCTGCCTGGCACTCATCTGCTCGCTTTGCACGTGGGGTGTAAAGGCTATCAGCGGCCCGCTGAGATCAGATGGAGAATACGCCATGACCGATCATGGGAAAGTTGTCTTGGTTCGCCAGTACAACCGTTTCCGGTTTGGGCAATGGGAAACCGTGTGCATGCACATGCGCTCCCTACCGCGCCGGTAATTGAAC[illegible] |
| GCAGCTACCACCCAAGGGCTCTCCTTCCTGCCTGGCACTCATCTGCTCGCTTTGCACGTGGGGTGTAAAGGCTATCAGCGGCCCGCTGAGATCAGATGGAGAATACGCCATGACCGATCATGGGAAAGTTGTCTTGGTTCGCCAGTACAACCGTTTCCGGTTTGGGCAATGGGAAACCGTGTGCATGCACATGCGCTCCCTACCGCGCCGGTAATTGAAC[illegible] |
| GCAGCTACCACCCAAGGGCTCTCCTTCCTGCCTGGCACTCATCTGCTCGCTTTGCACGTGGGGTGTAAAGGCTATCAGCGGCCCGCTGAGATCAGATGGAGAATACGCCATGACCGATCATGGGAAAGTTGTCTTGGTTCGCCAGTACAACCGTTTCCGGTTTGGGCAATGGGAAACCGTGTGCATGCACATGCGCTCCCTACCGCGCCGGTAATTGAAC[illegible] |
| GCAGCTACCACCCAAGGGCTCTCCTTCCTGCCTGGCACTCATCTGCTCGCTTTGCACGTGGGGTGTAAAGGCTATCAGCGGCCCGCTGAGATCAGATGGAGAATACGCCATGACCGATCATGGGAAAGTTGTCTTGGTTCGCCAGTACAACCGTTTCCGGTTTGGGCAATGGGAAACCGTGTGCATGCACATGCGCTCCCTACCGCGCCGGTAATTGAAC[illegible] |
| GCAGCTACCACCCAAGGGCTCTCCTTCCTGCCTGGCACTCATCTGCTCGCTTTGCACGTGGGGTGTAAAGGCTATCAGCGGCCCGCTGAGATCAGATGGAGAATACGCCATGACCGATCATGGGAAAGTTGTCTTGGTTCGCCAGTACAACCGTTTCCGGTTTGGGCAATGGGAAACCGTGTGCATGCACATGCGCTCCCTACCGCGCCGGTAATTGAAC[illegible] |
| GCAGCTACCACCCAAGGGCTCTCCTTCCTGCCTGGCACTCATCTGCTCGCTTTGCACGTGGGGTGTAAAGGCTATCAGCGGCCCGCTGAGATCAGATGGAGAATACGCCATGACCGATCATGGGAAAGTTGTCTTGGTTCGCCAGTACAACCGTTTCCGGTTTGGGCAATGGGAAACCGTGTGCATGCACATGCGCTCCCTACCGCGCCGGTAATTGAAC[illegible] |
| GCAGCTACCACCCAAGGGCTCTCCTTCCTGCCTGGCACTCATCTGCTCGCTTTGCACGTGGGGTGTAAAGGCTATCAGCGGCCCGCTGAGATCAGATGGAGAATACGCCATGACCGATCATGGGAAAGTTGTCTTGGTTCGCCAGTACAACCGTTTCCGGTTTGGGCAATGGGAAACCGTGTGCATGCACATGCGCTCCCTACCGCGCCGGTAATTGAAC[illegible] |
| GCAGCTACCACCCAAGGGCTCTCCTTCCTGCCTGGCACTCATCTGCTCGCTTTGCACGTGGGGTGTAAAGGCTATCAGCGGCCCGCTGAGATCAGATGGAGAATACGCCATGACCGATCATGGGAAAGTTGTCTTGGTTCGCCAGTACAACCGTTTCCGGTTTGGGCAATGGGAAACCGTGTGCATGCACATGCGCTCCCTACCGCGCCGGTAATTGAAC[illegible] |
| GCAGCTACCACCCAAGGGCTCTCCTTCCTGCCTGGCACTCATCTGCTCGCTTTGCACGTGGGGTGTAAAGGCTATCAGCGGCCCGCTGAGATCAGATGGAGAATACGCCATGACCGATCATGGGAAAGTTGTCTTGGTTCGCCAGTACAACCGTTTCCGGTTTGGGCAATGGGAAACCGTGTGCATGCACATGCGCTCCCTACCGCGCCGGTAATTGAAC[illegible] |
| GCAGCTACCACCCAAGGGCTCTCCTTCCTGCCTGGCACTCATCTGCTCGCTTTGCACGTGGGGTGTAAAGGCTATCAGCGGCCCGCTGAGATCAGATGGAGAATACGCCATGACCGATCATGGGAAAGTTGTCTTGGTTCGCCAGTACAACCGTTTCCGGTTTGGGCAATGGGAAACCGTGTGCATGCACATGCGCTCCCTACCGCGCCGGTAATTGAAC[illegible] |
| GCAGCTACCACCCAAGGGCTCTCCTTCCTGCCTGGCACTCATCTGCTCGCTTTGCACGTGGGGTGTAAAGGCTATCAGCGGCCCGCTGAGATCAGATGGAGAATACGCCATGACCGATCATGGGAAAGTTGTCTTGGTTCGCCAGTACAACCGTTTCCGGTTTGGGCAATGGGAAACCGTGTGCATGCACATGCGCTCCCTACCGCGCCGGTAATTGAAC[illegible] |
| GCAGCTACCACCCAAGGGCTCTCCTTCCTGCCTGGCACTCATCTGCTCGCTTTGCACGTGGGGTGTAAAGGCTATCAGCGGCCCGCTGAGATCAGATGGAGAATACGCCATGACCGATCATGGGAAAGTTGTCTTGGTTCGCCAGTACAACCGTTTCCGGTTTGGGCAATGGGAAACCGTGTGCATGCACATGCGCTCCCTACCGCGCCGGTAATTGAAC[illegible] |
| GCAGCTACCACCCAAGGGCTCTCCTTCCTGCCTGGCACTCATCTGCTCGCTTTGCACGTGGGGTGTAAAGGCTATCAGCGGCCCGCTGAGATCAGATGGAGAATACGCCATGACCGATCATGGGAAAGTTGTCTTGGTTCGCCAGTACAACCGTTTCCGGTTTGGGCAATGGGAAACCGTGTGCATGCACATGCGCTCCCTACCGCGCCGGTAATTGAAC[illegible] |
| GCAGCTACCACCCAAGGGCTCTCCTTCCTGCCTGGCACTCATCTGCTCGCTTTGCACGTGGGGTGTAAAGGCTATCAGCGGCCCGCTGAGATCAGATGGAGAATACGCCATGACCGATCATGGGAAAGTTGTCTTGGTTCGCCAGTACAACCGTTTCCGGTTTGGGCAATGGGAAACCGTGTGCATGCACATGCGCTCCCTACCGCGCCGGTAATTGAAC[illegible] |
| GCAGCTACCACCCAAGGGCTCTCCTTCCTGCCTGGCACTCATCTGCTCGCTTTGCACGTGGGGTGTAAAGGCTATCAGCGGCCCGCTGAGATCAGATGGAGAATACGCCATGACCGATCATGGGAAAGTTGTCTTGGTTCGCCAGTACAACCGTTTCCGGTTTGGGCAATGGGAAACCGTGTGCATGCACATGCGCTCCCTACCGCGCCGGTAATTGAAC[illegible] |
| GCAGCTACCACCCAAGGGCTCTCCTTCCTGCCTGGCACTCATCTGCTCGCTTTGCACGTGGGGTGTAAAGGCTATCAGCGGCCCGCTGAGATCAGATGGAGAATACGCCATGACCGATCATGGGAAAGTTGTCTTGGTTCGCCAGTACAACCGTTTCCGGTTTGGGCAATGGGAAACCGTGTGCATGCACATGCGCTCCCTACCGCGCCGGTAATTGAAC[illegible] |
| GCAGCTACCACCCAAGGGCTCTCCTTCCTGCCTGGCACTCATCTGCTCGCTTTGCACGTGGGGTGTAAAGGCTATCAGCGGCCCGCTGAGATCAGATGGAGAATACGCCATGACCGATCATGGGAAAGTTGTCTTGGTTCGCCAGTACAACCGTTTCCGGTTTGGGCAATGGGAAACCGTGTGCATGCACATGCGCTCCCTACCGCGCCGGTAATTGAAC[illegible] |
| GCAGCTACCACCCAAGGGCTCTCCTTCCTGCCTGGCACTCATCTGCTCGCTTTGCACGTGGGGTGTAAAGGCTATCAGCGGCCCGCTGAGATCAGATGGAGAATACGCCATGACCGATCATGGGAAAGTTGTCTTGGTTCGCCAGTACAACCGTTTCCGGTTTGGGCAATGGGAAACCGTGTGCATGCACATGCGCTCCCTACCGCGCCGGTAATTGAAC[illegible] |
| GCAGCTACCACCCAAGGGCTCTCCTTCCTGCCTGGCACTCATCTGCTCGCTTTGCACGTGGGGTGTAAAGGCTATCAGCGGCCCGCTGAGATCAGATGGAGAATACGCCATGACCGATCATGGGAAAGTTGTCTTGGTTCGCCAGTACAACCGTTTCCGGTTTGGGCAATGGGAAACCGTGTGCATGCACATGCGCTCCCTACCGCGCCGGTAATTGAAC[illegible] |
| GCAGCTACCACCCAAGGGCTCTCCTTCCTGCCTGGCACTCATCTGCTCGCTTTGCACGTGGGGTGTAAAGGCTATCAGCGGCCCGCTGAGATCAGATGGAGAATACGCCATGACCGATCATGGGAAAGTTGTCTTGGTTCGCCAGTACAACCGTTTCCGGTTTGGGCAATGGGAAACCGTGTGCATGCACATGCGCTCCCTACCGCGCCGGTAATTGAAC[illegible] |
| GCAGCTACCACCCAAGGGCTCTCCTTCCTGCCTGGCACTCATCTGCTCGCTTTGCACGTGGGGTGTAAAGGCTATCAGCGGCCCGCTGAGATCAGATGGAGAATACGCCATGACCGATCATGGGAAAGTTGTCTTGGTTCGCCAGTACAACCGTTTCCGGTTTGGGCAATGGGAAACCGTGTGCATGCACATGCGCTCCCTACCGCGCCGGTAATTGAAC[illegible] |
| GCAGCTACCACCCAAGGGCTCTCCTTCCTGCCTGGCACTCATCTGCTCGCTTTGCACGTGGGGTGTAAAGGCTATCAGCGGCCCGCTGAGATCAGATGGAGAATACGCCATGACCGATCATGGGAAAGTTGTCTTGGTTCGCCAGTACAACCGTTTCCGGTTTGGGCAATGGGAAACCGTGTGCATGCACATGCGCTCCCTACCGCGCCGGTAATTGAAC[illegible] |
| GCAGCTACCACCCAAGGGCTCTCCTTCCTGCCTGGCACTCATCTGCTCGCTTTGCACGTGGGGTGTAAAGGCTATCAGCGGCCCGCTGAGATCAGATGGAGAATACGCCATGACCGATCATGGGAAAGTTGTCTTGGTTCGCCAGTACAACCGTTTCCGGTTTGGGCAATGGGAAACCGTGTGCATGCACATGCGCTCCCTACCGCGCCGGTAATTGAAC[illegible] |
| GCAGCTACCACCCAAGGGCTCTCCTTCCTGCCTGGCACTCATCTGCTCGCTTTGCACGTGGGGTGTAAAGGCTATCAGCGGCCCGCTGAGATCAGATGGAGAATACGCCATGACCGATCATGGGAAAGTTGTCTTGGTTCGCCAGTACAACCGTTTCCGGTTTGGGCAATGGGAAACCGTGTGCATGCACATGCGCTCCCTACCGCGCCGGTAATTGAAC[illegible] |
| GCAGCTACCACCCAAGGGCTCTCCTTCCTGCCTGGCACTCATCTGCTCGCTTTGCACGTGGGGTGTAAAGGCTATCAGCGGCCCGCTGAGATCAGATGGAGAATACGCCATGACCGATCATGGGAAAGTTGTCTTGGTTCGCCAGTACAACCGTTTCCGGTTTGGGCAATGGGAAACCGTGTGCATGCACATGCGCTCCCTACCGCGCCGGTAATTGAAC[illegible] |
| GCAGCTACCACCCAAGGGCTCTCCTTCCTGCCTGGCACTCATCTGCTCGCTTTGCACGTGGGGTGTAAAGGCTATCAGCGGCCCGCTGAGATCAGATGGAGAATACGCCATGACCGATCATGGGAAAGTTGTCTTGGTTCGCCAGTACAACCGTTTCCGGTTTGGGCAATGGGAAACCGTGTGCATGCACATGCGCTCCCTACCGCGCCGGTAATTGAAC[illegible] |
| GCAGCTACCACCCAAGGGCTCTCCTTCCTGCCTGGCACTCATCTGCTCGCTTTGCACGTGGGGTGTAAAGGCTATCAGCGGCCCGCTGAGATCAGATGGAGAATACGCCATGACCGATCATGGGAAAGTTGTCTTGGTTCGCCAGTACAACCGTTTCCGGTTTGGGCAATGGGAAACCGTGTGCATGCACATGCGCTCCCTACCGCGCCGGTAATTGAAC[illegible] |
| GCAGCTACCACCCAAGGGCTCTCCTTCCTGCCTGGCACTCATCTGCTCGCTTTGCACGTGGGGTGTAAAGGCTATCAGCGGCCCGCTGAGATCAGATGGAGAATACGCCATGACCGATCATGGGAAAGTTGTCTTGGTTCGCCAGTACAACCGTTTCCGGTTTGGGCAATGGGAAACCGTGTGCATGCACATGCGCTCCCTACCGCGCCGGTAATTGAAC[illegible] |
| GCAGCTACCACCCAAGGGCTCTCCTTCCTGCCTGGCACTCATCTGCTCGCTTTGCACGTGGGGTGTAAAGGCTATCAGCGGCCCGCTGAGATCAGATGGAGAATACGCCATGACCGATCATGGGAAAGTTGTCTTGGTTCGCCAGTACAACCGTTTCCGGTTTGGGCAATGGGAAACCGTGTGCATGCACATGCGCTCCCTACCGCGCCGGTAATTGAAC[illegible] |
| GCAGCTACCACCCAAGGGCTCTCCTTCCTGCCTGGCACTCATCTGCTCGCTTTGCACGTGGGGTGTAAAGGCTATCAGCGGCCCGCTGAGATCAGATGGAGAATACGCCATGACCGATCATGGGAAAGTTGTCTTGGTTCGCCAGTACAACCGTTTCCGGTTTGGGCAATGGGAAACCGTGTGCATGCACATGCGCTCCCTACCGCGCCGGTAATTGAAC[illegible] |
| GCAGCTACCACCAAAGGGCTCTCCTTCCTGCCTGGCACTCATCTGCTCGCTTTGCACTTGGTGTGTAAAGGCTATCAGCGGCCCGCTGAGATCAGATGGAGAATACGCCATGACCGATCATGGGAAAGTTGTCCTGGTTCGCCAGTACAACCGTTTCCGGTTTGGGCAATGGGAAACCGTGTGCATGCACATGCGCTCCCTACCGCGCCGGTAATTGAACG |
| GCAGCTACCACCAAAGGACTCTCCTTCCTGCCTGGCACTCAACTGCTCGCTTTGCACGTGGCGTGTAAAGGCTATCAGCGGCCCGCTGAGATCAGTTGGAGAATACGCCATGACCGATCATGGGAAAGTTGTCCTGGTTCGCCAGTACAACCGTTTCCGGTTTGGGCAGTGGGAAACCGTGTGCATGCACATGCGCTCCCTTCCGCACCGGTAATTGAAC[illegible] |
| GCAGCTACCACCAAAGGGCTCTCCTTCCTGCCTAGCGCTTATCTGCTCGCTTTGCACGTGGCGTGTAAAGGCTATCAGCGGCCTGCTGAGATCAGATGGAGAATACGCCATGACCGATCATGGGAAAGTTGTCCTGGTTCGCCAGTACAACCGTTTCCGGTTTGGGCAATGGGAAACCGTGTGCATGCACATGCGTTCCCTGCCGCGCCGGTAATTGAACG |
| GCAGCTACCACCAAAGGACTCTCCTTCCTGCCTGGCACTCAACTGCTCGCTTTGCACGTGGCGTGTAAAGGCTATCAGCGGCCCGCTGAGATCAGTTGGAGAATACGCCATGACCGATCATGGGAAAGTTGTCCTGGTTCGCCAGTACAACCGTTTCCGGTTTGGGCAGTGGGAAACCGTGTGCATGCACATGCGCTCCCTTCCGCACCGGTAATTGAAC[illegible] |
| GCAGCTACCACCAAAGGACTCTCCTTCCTGCCTGGCACTCAACTGCTCGCTTTGCACGTGGCGTGTAAAGGCTATCAGCGGCCCGCTGAGATCAGTTGGAGAATACGCCATGACCGATCATGGGAAAGTTGTCCTGGTTCGCCAGTACAACCGTTTCCGGTTTGGGCAGTGGGAAACCGTGTGCATGCACATGCGCTCCCTTCCGCACCGGTAATTGAAC[illegible] |
| GCAGCTACCACCAAAGGACTCTCCTTCCTGCCTGGCACTCAACTGCTCGCTTTGCACGTGGCGTGTAAAGGCTATCAGCGGCCCGCTGAGATCAGTTGGAGAATACGCCATGACCGATCATGGGAAAGTTGTCCTGGTTCGCCAGTACAACCGTTTCCGGTTTGGGCAGTGGGAAACCGTGTGCATGCACATGCGCTCCCTTCCGCACCGGTAATTGAAC[illegible] |
| GCAGCTACCACCAAAGGACTCTCCTTCCTGCCTGGCACTCAACTGCTCGCTTTGCACGTGGCGTGTAAAGGCTATCAGCGGCCCGCTGAGATCAGTTGGAGAATACGCCATGACCGATCATGGGAAAGTTGTCCTGGTTCGCCAGTACAACCGTTTCCGGTTTGGGCAGTGGGAAACCGTGTGCATGCACATGCGCTCCCTTCCGCACCGGTAATTGAAC[illegible] |
| GCAGCTACCACCAAAGGACTCTCCTTCCTGCCTGGCACTCATCTGCTCGCTTTGCACGTGGCGTGTAAAGGCTATCAGCGGCCCGCTGAGATCAGATGGAGAATACGCCATGACCGATCATGGAAAAGTTGTCTTGGTTCGCCAGTACAACCGTTTCCGGCTGGGGCAATGGGAGATCGTGTGCACGCACATGCGCTCCCTTCCGCGCCGTTAATTGAAC[illegible] |
| GCAGCTACCACCAAAGGACTCTCCTTCCTGCCTGGCACTCATCTGCTCGCTTTGCACGTGGCGTGTAAAGGCTATCAGCGGCCCGCTGAGATCAGATGGAGAATACGCCATGACCGATCATGGAAAAGTTGTTCTGGTTCGCCAGTACAACCGTTTCCGGCTTGGGCAGTGGGAGATCGTGTGCACGCACATGCGCTCCCTTCCGCGCCGTTAATTGAACG |
| GCAGCTACCACCCAAGGACTCTCCTTCCCGCCTGTCATTCATCTGCTCGCTTTGCACGTGG--TGTAAAGGCTATCAGCGGCCCGCTGAGATCAGATGGAGAATACGCCATGAACAATCATGGAAAAGTTGTCCTGGTTCGCCAGTACAACCGATTCCGGTTCGGGCAGTGGGAGACCGTGTGCATGCACATGCGCTCTCTTCCGCGCCGTTAATTTGAACGT |
| GCAGCTACCA-CCTAGGACTCTCCATCCTGCCTGTCATGCATAAGCGCGCTTTGCATATGTCGTGTAAAGGCTGTCAGCGGCCCGCTGAGATCAGATGGAGAAAACGCCATGA---ATGATGGAAAAGTTGTCCTGGTTCGCCAGTATGACCGGTTCCGGTTTGGGCAATGGGAGACCGTGTGCCAGCACATGCGCTCCCTTCCGCGCCGGTAATTGAACGTC |
| GCAGCTACCA-CCTAGGAATCTCCCTCCTGCC--CCACGCATAAGCTTGCTTTGCATATGTCGTGTAAAGGCTGTCAGCGGCCCGCTGAGATCAGATGGAGAAAACGCCATGAAAGAT---GGAAAAGTTGTTCTGGTTCGCCAGTATGACCGTTTCCGGCTTGGGCAGTGGGAAACCGTGTGCCAGCACATGCGCTCCCTTCCGCGCCGGTAATTGAACGTTC |
| GCTTTGCGCATGGGGCGCAAAGGCTATCAGCGGCAACGCTGAGAAAAAATGGAGATAT-CGTCATGACTAGTCATGCCAAAGTCGTACCTG-TACGACAATACGAACGTTTCCGCTTTGGTCGTTGGGAGTCGGTGTGCAAGCACCAT-CGCTCCCTGCCTCAGCGGTAATGGA--TAACCTTGGTGGTAGCTGCAC |
| GCTTTGCGCAAGGGGCGCAAAGGCTATCAGCAGGCAATGCTGAGAAAATATGGAGGGTTCTTCATGAGAAATCATGAGAAAGTCGTACCT-GTACGACAATACGAACGTTTCCGCTTTGGTCGTTGGGAACAGGTGCGTAAGCACCTCCGTTCCCTGCCTCGGCGGTAAT-GGATG-AGTTTGGTGGTAGCTGCACT |
| GCTTTGCGCAAGGGGCGCAAAGGCTATCAGCGGCAATGCTGAGAAAA-ATGGAGGGTTTGTCCATGAGCAATCATGCGAAAGTCGTACCTG-TACGACAATACGAACGTTTCCGCTTTGGTCGTTGGGAG-CAG-GTGCGTAAGCACCTTCGTTCCCTGCCACAGCGGTAATGGAT-G-AGTTTGGTGGTAGCTGTACT |
| GCTTTGCGCAAGGGGCGCAAAGGCTATCAGCAGGCAATGCTGAGAAAATATGGAGGGTTCTTCATGAGAAATCATGAAAAAGTCGTACCT-GTACGACAATACGAACGTTTCCGCTTTGGTCGTTGGGAACAGGTGCGTAAGCACCGCCGTTCCCTGCCTCGGCGGTAAT-GGATG-AGTTTGGTGGTAGCTGCACT |
| GCTTTGCGCAAGGGGCGCAAAGGCTATCAGCAGGCAATGCTGAGAAAATATGGAGGGTTCTTCCATGAGAAATCATGAGAAAGTCGTACCT-GTACGACAATACGAACGTTTCCGCTTTGGTCGTTGGGAGCAGGTGCGTAAGCACCGCCGTTCCCTGCCTCGGCGGTAAT-GGATG-AGTTTGGTGGTAGCTGCACT |

| GssP sequence |
| --- |
| MTDHGKVVLVRQYNRFRFGQWETVCMHMRSLPRR- |
| MTDHGKVVLVRQYNRFRFGQWETVCMHMRSLPRR- |
| MTDHGKVVLVRQYNRFRFGQWETVCMHMRSLPRR- |
| MTDHGKVVLVRQYNRFRFGQWETVCMHMRSLPRR- |
| MTDHGKVVLVRQYNRFRFGQWETVCMHMRSLPRR- |
| MTDHGKVVLVRQYNRFRFGQWETVCMHMRSLPRR- |
| MTDHGKVVLVRQYNRFRFGQWETVCMHMRSLPRR- |
| MTDHGKVVLVRQYNRFRFGQWETVCMHMRSLPRR- |
| MTDHGKVVLVRQYNRFRFGQWETVCMHMRSLPRR- |
| MTDHGKVVLVRQYNRFRFGQWETVCMHMRSLPRR- |
| MTDHGKVVLVRQYNRFRFGQWETVCMHMRSLPRR- |
| MTDHGKVVLVRQYNRFRFGQWETVCMHMRSLPRR- |
| MTDHGKVVLVRQYNRFRFGQWETVCMHMRSLPRR- |
| MTDHGKVVLVRQYNRFRFGQWETVCMHMRSLPRR- |
| MTDHGKVVLVRQYNRFRFGQWETVCMHMRSLPRR- |
| MTDHGKVVLVRQYNRFRFGQWETVCMHMRSLPRR- |
| MTDHGKVVLVRQYNRFRFGQWETVCMHMRSLPRR- |
| MTDHGKVVLVRQYNRFRFGQWETVCMHMRSLPRR- |
| MTDHGKVVLVRQYNRFRFGQWETVCMHMRSLPRR- |
| MTDHGKVVLVRQYNRFRFGQWETVCMHMRSLPRR- |
| MTDHGKVVLVRQYNRFRFGQWETVCMHMRSLPRR- |
| MTDHGKVVLVRQYNRFRFGQWETVCMHMRSLPRR- |
| MTDHGKVVLVRQYNRFRFGQWETVCMHMRSLPRR- |
| MTDHGKVVLVRQYNRFRFGQWETVCMHMRSLPRR- |
| MTDHGKVVLVRQYNRFRFGQWETVCMHMRSLPRR- |
| MTDHGKVVLVRQYNRFRFGQWETVCMHMRSLPRR- |
| MTDHGKVVLVRQYNRFRFGQWETVCMHMRSLPRR- |
| MTDHGKVVLVRQYNRFRFGQWETVCMHMRSLPRR- |
| MTDHGKVVLVRQYNRFRFGQWETVCMHMRSLPRR- |
| MTDHGKVVLVRQYNRFRFGQWETVCMHMRSLPRR- |
| MTDHGKVVLVRQYNRFRFGQWETVCMHMRSLPRR- |
| MTDHGKVVLVRQYNRFRFGQWETVCMHMRSLPRR- |
| MTDHGKVVLVRQYNRFRFGQWETVCMHMRSLPRR- |
| MTDHGKVVLVRQYNRFRFGQWETVCMHMRSLPRR- |
| MTDHGKVVLVRQYNRFRFGQWETVCMHMRSLPHR- |
| MTDHGKVVLVRQYNRFRFGQWETVCMHMRSLPRR- |
| MTDHGKVVLVRQYNRFRFGQWETVCMHMRSLPHR- |
| MTDHGKVVLVRQYNRFRFGQWETVCMHMRSLPHR- |
| MTDHGKVVLVRQYNRFRFGQWETVCMHMRSLPHR- |
| MTDHGKVVLVRQYNRFRFGQWETVCMHMRSLPHR- |
| MTDHGKVVLVRQYNRFRLGQWEIVCTHMRSLPRR- |
| MTDHGKVVLVRQYNRFRLGQWEIVCTHMRSLPRR- |
| MNNHGKVVLVRQYNRFRFGQWETVCMHMRSLPRR- |
| MNDGKVVLVRQYDRFRFGQWETVCQHMRSLPRR- |
| MKDGKVVLVRQYDRFRLGQWETVCQHMRSLPRR- |
| MTSHAKVVPVRQYERFRFGRWESVCKHHRSLPQR- |
| MRNHEKVVPVRQYERFRFGRWEQVRKHLRSLPRR- |
| MSNHAKVVPVRQYERFRFGRWEQVRKHLRSLPQR- |
| MRNHEKVVPVRQYERFRFGRWEQVRKHRRSLPRR- |
| MRNHEKVVPVRQYERFRFGRWEQVRKHRRSLPRR- |
