## Supplementary Figs S1_S2_S3_S4_S5_Tabs S2_S3 for "The small RNA GssA and its encoded microprotein GssP constitute a regulatory module controlling biofilm formation in *Pseudomonas aeruginosa*"

```
1   GCAGCTACCACCCAAGGGCTCTCCTTCCTGCCTGGCACTCATCTGCTCGCTTTGCACGTGGGGTGTAAAGGCTATCAGC-GGC-CCGCTGAGATCAGATGGAGAATACGCC-ATGACCGATCATGGGAAAGTTGTCTTGGTTCGCCAGTACAACCGTTTCCGGTTTGGGCAATGGGAAACCGTGTGCATGCACATGCGCTCCCTACCGCGCCGGTAA-TTGAACGT-ACCTAGGTGGTAGCTGC-ACTTCTTTTT
2   GCAGCTACCACCCAAGGGCTCTCCTTCCTGCCTGGCACTCATCTGCTCGCTTTGCACGTGGGGTGTAAAGGCTATCAGC-GGC-CCGCTGAGATCAGATGGAGAATACGCC-ATGACCGATCATGGGAAAGTTGTCTTGGTTCGCCAGTACAACCGTTTCCGGTTTGGGCAATGGGAAACCGTGTGCATGCACATGCGCTCCCTACCGCGCCGGTAA-TTGAACGT-ACCTAGGTGGTAGCTGC-ACTTCTTTTT
3   GCAGCTACCACCCAAGGGCTCTCCTTCCTGCCTGGCACTCATCTGCTCGCTTTGCACGTGGGGTGTAAAGGCTATCAGC-GGC-CCGCTGAGATCAGATGGAGAATACGCC-ATGACCGATCATGGGAAAGTTGTCTTGGTTCGCCAGTACAACCGTTTCCGGTTTGGGCAATGGGAAACCGTGTGCATGCACATGCGCTCCCTACCGCGCCGGTAA-TTGAACGT-ACCTAGGTGGTAGCTGC-ACTTCTTTTT
4   GCAGCTACCACCCAAGGGCTCTCCTTCCTGCCTGGCACTCATCTGCTCGCTTTGCACGTGGGGTGTAAAGGCTATCAGC-GGC-CCGCTGAGATCAGATGGAGAATACGCC-ATGACCGATCATGGGAAAGTTGTCTTGGTTCGCCAGTACAACCGTTTCCGGTTTGGGCAATGGGAAACCGTGTGCATGCACATGCGCTCCCTACCGCGCCGGTAA-TTGAACGT-ACCTAGGTGGTAGCTGC-ACTTCTTTTT
5   GCAGCTACCACCCAAGGGCTCTCCTTCCTGCCTGGCACTCATCTGCTCGCTTTGCACGTGGGGTGTAAAGGCTATCAGC-GGC-CCGCTGAGATCAGATGGAGAATACGCC-ATGACCGATCATGGGAAAGTTGTCTTGGTTCGCCAGTACAACCGTTTCCGGTTTGGGCAATGGGAAACCGTGTGCATGCACATGCGCTCCCTACCGCGCCGGTAA-TTGAACGT-ACCTAGGTGGTAGCTGC-ACTTCTTTTT
6   GCAGCTACCACCCAAGGGCTCTCCTTCCTGCCTGGCACTCATCTGCTCGCTTTGCACGTGGGGTGTAAAGGCTATCAGC-GGC-CCGCTGAGATCAGATGGAGAATACGCC-ATGACCGATCATGGGAAAGTTGTCTTGGTTCGCCAGTACAACCGTTTCCGGTTTGGGCAATGGGAAACCGTGTGCATGCACATGCGCTCCCTACCGCGCCGGTAA-TTGAACGT-ACCTAGGTGGTAGCTGC-ACTTCTTTTT
7   GCAGCTACCACCCAAGGGCTCTCCTTCCTGCCTGGCACTCATCTGCTCGCTTTGCACGTGGGGTGTAAAGGCTATCAGC-GGC-CCGCTGAGATCAGATGGAGAATACGCC-ATGACCGATCATGGGAAAGTTGTCTTGGTTCGCCAGTACAACCGTTTCCGGTTTGGGCAATGGGAAACCGTGTGCATGCACATGCGCTCCCTACCGCGCCGGTAA-TTGAACGT-ACCTAGGTGGTAGCTGC-ACTTCTTTTT
8   GCAGCTACCACCCAAGGGCTCTCCTTCCTGCCTGGCACTCATCTGCTCGCTTTGCACGTGGGGTGTAAAGGCTATCAGC-GGC-CCGCTGAGATCAGATGGAGAATACGCC-ATGACCGATCATGGGAAAGTTGTCTTGGTTCGCCAGTACAACCGTTTCCGGTTTGGGCAATGGGAAACCGTGTGCATGCACATGCGCTCCCTACCGCGCCGGTAA-TTGAACGT-ACCTAGGTGGTAGCTGC-ACTTCTTTTT
9   GCAGCTACCACCCAAGGGCTCTCCTTCCTGCCTGGCACTCATCTGCTCGCTTTGCACGTGGGGTGTAAAGGCTATCAGC-GGC-CCGCTGAGATCAGATGGAGAATACGCC-ATGACCGATCATGGGAAAGTTGTCTTGGTTCGCCAGTACAACCGTTTCCGGTTTGGGCAATGGGAAACCGTGTGCATGCACATGCGCTCCCTACCGCGCCGGTAA-TTGAACGT-ACCTAGGTGGTAGCTGC-ACTTCTTTTT
10  GCAGCTACCACCCAAGGGCTCTCCTTCCTGCCTGGCACTCATCTGCTCGCTTTGCACGTGGGGTGTAAAGGCTATCAGC-GGC-CCGCTGAGATCAGATGGAGAATACGCC-ATGACCGATCATGGGAAAGTTGTCTTGGTTCGCCAGTACAACCGTTTCCGGTTTGGGCAATGGGAAACCGTGTGCATGCACATGCGCTCCCTACCGCGCCGGTAA-TTGAACGT-ACCTAGGTGGTAGCTGC-ACTTCTTTTT
11  GCAGCTACCACCCAAGGGCTCTCCTTCCTGCCTGGCACTCATCTGCTCGCTTTGCACGTGGGGTGTAAAGGCTATCAGC-GGC-CCGCTGAGATCAGATGGAGAATACGCC-ATGACCGATCATGGGAAAGTTGTCTTGGTTCGCCAGTACAACCGTTTCCGGTTTGGGCAATGGGAAACCGTGTGCATGCACATGCGCTCCCTACCGCGCCGGTAA-TTGAACGT-ACCTAGGTGGTAGCTGC-ACTTCTTTTT
12  GCAGCTACCACCCAAGGGCTCTCCTTCCTGCCTGGCACTCATCTGCTCGCTTTGCACGTGGGGTGTAAAGGCTATCAGC-GGC-CCGCTGAGATCAGATGGAGAATACGCC-ATGACCGATCATGGGAAAGTTGTCTTGGTTCGCCAGTACAACCGTTTCCGGTTTGGGCAATGGGAAACCGTGTGCATGCACATGCGCTCCCTACCGCGCCGGTAA-TTGAACGT-ACCTAGGTGGTAGCTGC-ACTTCTTTTT
13  GCAGCTACCACCCAAGGGCTCTCCTTCCTGCCTGGCACTCATCTGCTCGCTTTGCACGTGGGGTGTAAAGGCTATCAGC-GGC-CCGCTGAGATCAGATGGAGAATACGCC-ATGACCGATCATGGGAAAGTTGTCTTGGTTCGCCAGTACAACCGTTTCCGGTTTGGGCAATGGGAAACCGTGTGCATGCACATGCGCTCCCTACCGCGCCGGTAA-TTGAACGT-ACCTAGGTGGTAGCTGC-ACTTCTTTTT
14  GCAGCTACCACCCAAGGGCTCTCCTTCCTGCCTGGCACTCATCTGCTCGCTTTGCACGTGGGGTGTAAAGGCTATCAGC-GGC-CCGCTGAGATCAGATGGAGAATACGCC-ATGACCGATCATGGGAAAGTTGTCTTGGTTCGCCAGTACAACCGTTTCCGGTTTGGGCAATGGGAAACCGTGTGCATGCACATGCGCTCCCTACCGCGCCGGTAA-TTGAACGT-ACCTAGGTGGTAGCTGC-ACTTCTTTTT
15  GCAGCTACCACCCAAGGGCTCTCCTTCCTGCCTGGCACTCATCTGCTCGCTTTGCACGTGGGGTGTAAAGGCTATCAGC-GGC-CCGCTGAGATCAGATGGAGAATACGCC-ATGACCGATCATGGGAAAGTTGTCTTGGTTCGCCAGTACAACCGTTTCCGGTTTGGGCAATGGGAAACCGTGTGCATGCACATGCGCTCCCTACCGCGCCGGTAA-TTGAACGT-ACCTAGGTGGTAGCTGC-ACTTCTTTTT
16  GCAGCTACCACCCAAGGGCTCTCCTTCCTGCCTGGCACTCATCTGCTCGCTTTGCACGTGGGGTGTAAAGGCTATCAGC-GGC-CCGCTGAGATCAGATGGAGAATACGCC-ATGACCGATCATGGGAAAGTTGTCTTGGTTCGCCAGTACAACCGTTTCCGGTTTGGGCAATGGGAAACCGTGTGCATGCACATGCGCTCCCTACCGCGCCGGTAA-TTGAACGT-ACCTAGGTGGTAGCTGC-ACTTCTTTTT
17  GCAGCTACCACCCAAGGGCTCTCCTTCCTGCCTGGCACTCATCTGCTCGCTTTGCACGTGGGGTGTAAAGGCTATCAGC-GGC-CCGCTGAGATCAGATGGAGAATACGCC-ATGACCGATCATGGGAAAGTTGTCTTGGTTCGCCAGTACAACCGTTTCCGGTTTGGGCAATGGGAAACCGTGTGCATGCACATGCGCTCCCTACCGCGCCGGTAA-TTGAACGT-ACCTAGGTGGTAGCTGC-ACTTCTTTTT
18  GCAGCTACCACCCAAGGGCTCTCCTTCCTGCCTGGCACTCATCTGCTCGCTTTGCACGTGGGGTGTAAAGGCTATCAGC-GGC-CCGCTGAGATCAGATGGAGAATACGCC-ATGACCGATCATGGGAAAGTTGTCTTGGTTCGCCAGTACAACCGTTTCCGGTTTGGGCAATGGGAAACCGTGTGCATGCACATGCGCTCCCTACCGCGCCGGTAA-TTGAACGT-ACCTAGGTGGTAGCTGC-ACTTCTTTTT
29  GCAGCTACCACCCAAGGGCTCTCCTTCCTGCCTGGCACTCATCTGCTCGCTTTGCACGTGGGGTGTAAAGGCTATCAGC-GGC-CCGCTGAGATCAGATGGAGAATACGCC-ATGACCGATCATGGGAAAGTTGTCTTGGTTCGCCAGTACAACCGTTTCCGGTTTGGGCAATGGGAAACCGTGTGCATGCACATGCGCTCCCTACCGCGCCGGTAA-TTGAACGT-ACCTAGGTGGTAGCTGC-ACTTCTTTTT
20  GCAGCTACCACCCAAGGGCTCTCCTTCCTGCCTGGCACTCATCTGCTCGCTTTGCACGTGGGGTGTAAAGGCTATCAGC-GGC-CCGCTGAGATCAGATGGAGAATACGCC-ATGACCGATCATGGGAAAGTTGTCTTGGTTCGCCAGTACAACCGTTTCCGGTTTGGGCAATGGGAAACCGTGTGCATGCACATGCGCTCCCTACCGCGCCGGTAA-TTGAACGT-ACCTAGGTGGTAGCTGC-ACTTCTTTTT
21  GCAGCTACCACCCAAGGGCTCTCCTTCCTGCCTGGCACTCATCTGCTCGCTTTGCACGTGGGGTGTAAAGGCTATCAGC-GGC-CCGCTGAGATCAGATGGAGAATACGCC-ATGACCGATCATGGGAAAGTTGTCTTGGTTCGCCAGTACAACCGTTTCCGGTTTGGGCAATGGGAAACCGTGTGCATGCACATGCGCTCCCTACCGCGCCGGTAA-TTGAACGT-ACCTAGGTGGTAGCTGC-ACTTCTTTTT
22  GCAGCTACCACCCAAGGGCTCTCCTTCCTGCCTGGCACTCATCTGCTCGCTTTGCACGTGGGGTGTAAAGGCTATCAGC-GGC-CCGCTGAGATCAGATGGAGAATACGCC-ATGACCGATCATGGGAAAGTTGTCTTGGTTCGCCAGTACAACCGTTTCCGGTTTGGGCAATGGGAAACCGTGTGCATGCACATGCGCTCCCTACCGCGCCGGTAA-TTGAACGT-ACCTAGGTGGTAGCTGC-ACTTCTTTTT
23  GCAGCTACCACCCAAGGGCTCTCCTTCCTGCCTGGCACTCATCTGCTCGCTTTGCACGTGGGGTGTAAAGGCTATCAGC-GGC-CCGCTGAGATCAGATGGAGAATACGCC-ATGACCGATCATGGGAAAGTTGTCTTGGTTCGCCAGTACAACCGTTTCCGGTTTGGGCAATGGGAAACCGTGTGCATGCACATGCGCTCCCTACCGCGCCGGTAA-TTGAACGT-ACCTAGGTGGTAGCTGC-ACTTCTTTTT
24  GCAGCTACCACCCAAGGGCTCTCCTTCCTGCCTGGCACTCATCTGCTCGCTTTGCACGTGGGGTGTAAAGGCTATCAGC-GGC-CCGCTGAGATCAGATGGAGAATACGCC-ATGACCGATCATGGGAAAGTTGTCTTGGTTCGCCAGTACAACCGTTTCCGGTTTGGGCAATGGGAAACCGTGTGCATGCACATGCGCTCCCTACCGCGCCGGTAA-TTGAACGT-ACCTAGGTGGTAGCTGC-ACTTCTTTTT
25  GCAGCTACCACCCAAGGGCTCTCCTTCCTGCCTGGCACTCATCTGCTCGCTTTGCACGTGGGGTGTAAAGGCTATCAGC-GGC-CCGCTGAGATCAGATGGAGAATACGCC-ATGACCGATCATGGGAAAGTTGTCTTGGTTCGCCAGTACAACCGTTTCCGGTTTGGGCAATGGGAAACCGTGTGCATGCACATGCGCTCCCTACCGCGCCGGTAA-TTGAACGT-ACCTAGGTGGTAGCTGC-ACTTCTTTTT
26  GCAGCTACCACCCAAGGGCTCTCCTTCCTGCCTGGCACTCATCTGCTCGCTTTGCACGTGGGGTGTAAAGGCTATCAGC-GGC-CCGCTGAGATCAGATGGAGAATACGCC-ATGACCGATCATGGGAAAGTTGTCTTGGTTCGCCAGTACAACCGTTTCCGGTTTGGGCAATGGGAAACCGTGTGCATGCACATGCGCTCCCTACCGCGCCGGTAA-TTGAACGT-ACCTAGGTGGTAGCTGC-ACTTCTTTTT
27  GCAGCTACCACCCAAGGGCTCTCCTTCCTGCCTGGCACTCATCTGCTCGCTTTGCACGTGGGGTGTAAAGGCTATCAGC-GGC-CCGCTGAGATCAGATGGAGAATACGCC-ATGACCGATCATGGGAAAGTTGTCTTGGTTCGCCAGTACAACCGTTTCCGGTTTGGGCAATGGGAAACCGTGTGCATGCACATGCGCTCCCTACCGCGCCGGTAA-TTGAACGT-ACCTAGGTGGTAGCTGC-ACTTCTTTTT
28  GCAGCTACCACCCAAGGGCTCTCCTTCCTGCCTGGCACTCATCTGCTCGCTTTGCACGTGGGGTGTAAAGGCTATCAGC-GGC-CCGCTGAGATCAGATGGAGAATACGCC-ATGACCGATCATGGGAAAGTTGTCTTGGTTCGCCAGTACAACCGTTTCCGGTTTGGGCAATGGGAAACCGTGTGCATGCACATGCGCTCCCTACCGCGCCGGTAA-TTGAACGT-ACCTAGGTGGTAGCTGC-ACTTCTTTTT
29  GCAGCTACCACCCAAGGGCTCTCCTTCCTGCCTGGCACTCATCTGCTCGCTTTGCACGTGGGGTGTAAAGGCTATCAGC-GGC-CCGCTGAGATCAGATGGAGAATACGCC-ATGACCGATCATGGGAAAGTTGTCTTGGTTCGCCAGTACAACCGTTTCCGGTTTGGGCAATGGGAAACCGTGTGCATGCACATGCGCTCCCTACCGCGCCGGTAA-TTGAACGT-ACCTAGGTGGTAGCTGC-ACTTCTTTTT
30  GCAGCTACCACCCAAGGGCTCTCCTTCCTGCCTGGCACTCATCTGCTCGCTTTGCACGTGGGGTGTAAAGGCTATCAGC-GGC-CCGCTGAGATCAGATGGAGAATACGCC-ATGACCGATCATGGGAAAGTTGTCTTGGTTCGCCAGTACAACCGTTTCCGGTTTGGGCAATGGGAAACCGTGTGCATGCACATGCGCTCCCTACCGCGCCGGTAA-TTGAACGT-ACCTAGGTGGTAGCTGC-ACTTCTTTTT
31  GCAGCTACCACCCAAGGGCTCTCCTTCCTGCCTGGCACTCATCTGCTCGCTTTGCACGTGGGGTGTAAAGGCTATCAGC-GGC-CCGCTGAGATCAGATGGAGAATACGCC-ATGACCGATCATGGGAAAGTTGTCTTGGTTCGCCAGTACAACCGTTTCCGGTTTGGGCAATGGGAAACCGTGTGCATGCACATGCGCTCCCTACCGCGCCGGTAA-TTGAACGT-ACCTAGGTGGTAGCTGC-ACTTCTTTTT
32  GCAGCTACCACCCAAGGGCTCTCCTTCCTGCCTGGCACTCATCTGCTCGCTTTGCACGTGGGGTGTAAAGGCTATCAGC-GGC-CCGCTGAGATCAGATGGAGAATACGCC-ATGACCGATCATGGGAAAGTTGTCTTGGTTCGCCAGTACAACCGTTTCCGGTTTGGGCAATGGGAAACCGTGTGCATGCACATGCGCTCCCTACCGCGCCGGTAA-TTGAACGT-ACCTAGGTGGTAGCTGC-ACTTCTTTTT
33  GCAGCTACCACCCAAGGGCTCTCCTTCCTGCCTGGCACTCATCTGCTCGCTTTGCACGTGGGGTGTAAAGGCTATCAGC-GGC-CCGCTGAGATCAGATGGAGAATACGCC-ATGACCGATCATGGGAAAGTTGTCTTGGTTCGCCAGTACAACCGTTTCCGGTTTGGGCAATGGGAAACCGTGTGCATGCACATGCGCTCCCTACCGCGCCGGTAA-TTGAACGT-ACCTAGGTGGTAGCTGC-ACTTCTTTTT
34  GCAGCTACCACCAAAGGGCTCTCCTTCCTGCCTGGCACTCATCTGCTCGCTTTGCACTTGGTGTGTAAAGGCTATCAGC-GGC-CCGCTGAGATCAGATGGAGAATACGCC-ATGACCGATCATGGGAAAGTTGTCCTGGTTCGCCAGTACAACCGTTTCCGGTTTGGGCAATGGGAAACCGTGTGCATGCACATGCGCTCCCTACCGCGCCGGTAA-TTGAACGT-ACCTAGGTGGTAGCTGC-ACTTCTTTTT
35  GCAGCTACCACCAAAGGACTCTCCTTCCTGCCTGGCACTCAACTGCTCGCTTTGCACGTGGCGTGTAAAGGCTATCAGC-GGC-CCGCTGAGATCAGTTGGAGAATACGCC-ATGACCGATCATGGGAAAGTTGTCCTGGTTCGCCAGTACAACCGTTTCCGGTTTGGGCAGTGGGAAACCGTGTGCATGCACATGCGCTCCCTTCCGCACCGGTAA-TTGAACGT-ACCTAGGTGGTAGCTGC-ACTTCTT
36  GCAGCTACCACCAAAGGGCTCTCCTTCCTGCCTAGCGCTTATCTGCTCGCTTTGCACGTGGCGTGTAAAGGCTATCAGC-GGC-CTGCTGAGATCAGATGGAGAATACGCC-ATGACCGATCATGGGAAAGTTGTCCTGGTTCGCCAGTACAACCGTTTCCGGTTTGGGCAATGGGAAACCGTGTGCATGCACATGCGTTCCCTGCCGCGCCGGTAA-TTGAACGT-ACCTAGGTGGTAGCTGC-ACTTCT
37  GCAGCTACCACCAAAGGACTCTCCTTCCTGCCTGGCACTCAACTGCTCGCTTTGCACGTGGCGTGTAAAGGCTATCAGC-GGC-CCGCTGAGATCAGTTGGAGAATACGCC-ATGACCGATCATGGGAAAGTTGTCCTGGTTCGCCAGTACAACCGTTTCCGGTTTGGGCAGTGGGAAACCGTGTGCATGCACATGCGCTCCCTTCCGCACCGGTAA-TTGAACGT-ACCTAGGTGGTAGCTGT-ACTTCTT
38  GCAGCTACCACCAAAGGACTCTCCTTCCTGCCTGGCACTCAACTGCTCGCTTTGCACGTGGCGTGTAAAGGCTATCAGC-GGC-CCGCTGAGATCAGTTGGAGAATACGCC-ATGACCGATCATGGGAAAGTTGTCCTGGTTCGCCAGTACAACCGTTTCCGGTTTGGGCAGTGGGAAACCGTGTGCATGCACATGCGCTCCCTTCCGCACCGGTAA-TTGAACGT-ACCTAGGTGGTAGCTGT-ACTTCTT
39  GCAGCTACCACCAAAGGACTCTCCTTCCTGCCTGGCACTCAACTGCTCGCTTTGCACGTGGCGTGTAAAGGCTATCAGC-GGC-CCGCTGAGATCAGTTGGAGAATACGCC-ATGACCGATCATGGGAAAGTTGTCCTGGTTCGCCAGTACAACCGTTTCCGGTTTGGGCAGTGGGAAACCGTGTGCATGCACATGCGCTCCCTTCCGCACCGGTAA-TTGAACGT-ACCTAGGTGGTAGCTGT-ACTTCTT
40  GCAGCTACCACCAAAGGACTCTCCTTCCTGCCTGGCACTCAACTGCTCGCTTTGCACGTGGCGTGTAAAGGCTATCAGC-GGC-CCGCTGAGATCAGTTGGAGAATACGCC-ATGACCGATCATGGGAAAGTTGTCCTGGTTCGCCAGTACAACCGTTTCCGGTTTGGGCAGTGGGAAACCGTGTGCATGCACATGCGCTCCCTTCCGCACCGGTAA-TTGAACGT-ACCTAGGTGGTAGCTGT-ACTTCTT
41  GCAGCTACCACCAAAGGACTCTCCTTCCTGCCTGGCACTCATCTGCTCGCTTTGCACGTGGCGTGTAAAGGCTATCAGC-GGC-CCGCTGAGATCAGATGGAGAATACGCC-ATGACCGATCATGGAAAAGTTGTCTTGGTTCGCCAGTACAACCGTTTCCGGCTGGGGCAATGGGAGATCGTGTGCACGCACATGCGCTCCCTTCCGCGCCGTTAA-TTGAACGT-ACCGAGGTGGTAGCTGC-AC
42  GCAGCTACCACCAAAGGACTCTCCTTCCTGCCTGGCACTCATCTGCTCGCTTTGCACGTGGCGTGTAAAGGCTATCAGC-GGC-CCGCTGAGATCAGATGGAGAATACGCC-ATGACCGATCATGGAAAAGTTGTTCTGGTTCGCCAGTACAACCGTTTCCGGCTTGGGCAGTGGGAGATCGTGTGCACGCACATGCGCTCCCTTCCGCGCCGTTAA-TTGAACGT-ACCTAGGTGGTAGCTGC-ACT
43  GCAGCTACCACCCAAGGACTCTCCTTCCCGCCTGTCATTCATCTGCTCGCTTTGCACGT--GGTGTAAAGGCTATCAGC-GGC-CCGCTGAGATCAGATGGAGAATACGCC-ATGAACAATCATGGAAAAGTTGTCCTGGTTCGCCAGTACAACCGATTCCGGTTCGGGCAGTGGGAGACCGTGTGCATGCACATGCGCTCTCTTCCGCGCCGTTAATTTGAACGT-ACCTAGGTGGTATGCTGCAC
44  GCAGCTACCA-CCTAGGACTCTCCATCCTGCCTGTCATGCATAAGCGCGCTTTGCATATGTCGTGTAAAGGCTGTCAGC-GGC-CCGCTGAGATCAGATGGAGAAAACGCC-ATGA---ATGATGGAAAAGTTGTCCTGGTTCGCCAGTATGACCGGTTCCGGTTTGGGCAATGGGAGACCGTGTGCCAGCACATGCGCTCCCTTCCGCGCCGGTAATTGAACGTCTCCCTACGTGGTAGCTGC-ACCTCT
45  GCAGCTACCA-CCTAGGAATCTCCCTCCTGCC--CCACGCATAAGCTTGCTTTGCATATGTCGTGTAAAGGCTGTCAGC-GGC-CCGCTGAGATCAGATGGAGAAAACGCC-ATGAAAGAT---GGAAAAGTTGTTCTGGTTCGCCAGTATGACCGTTTCCGGCTTGGGCAGTGGGAAACCGTGTGCCAGCACATGCGCTCCCTTCCGCGCCGGTAATTGAACGTTC-CCTTGGTGGTAGCTGC-ACCTTC
46  ------------------------------------------------GCTTTGCGCATGGGGCGCAAAGGCTATCAGC-GGCAACGCTGAGAAAAAATGGAGATATCGTC-ATGACTAGTCATGCCAAAGTCGTACCTGTACGACAATACGAACGTTTCCGCTTTGGTCGTTGGGAGTCGGTGTGCAAGCACCATCGCTCCCTGCCTCAGCGGTAATGGA----TAACCTTGGTGGTAGCTGC-AC
47  ------------------------------------------------GCTTTGCGCAAGGGGCGCAAAGGCTATCAGCAGGCAATGCTGAGAAAATATGGAGGGTTCTTC-ATGAGAAATCATGAGAAAGTCGTACCTGTACGACAATACGAACGTTTCCGCTTTGGTCGTTGGGAACAGGTGCGTAAGCACCTCCGTTCCCTGCCTCGGCGGTAATGGAT-G---AGTTTGGTGGTAGCTGC-ACT
48  ------------------------------------------------GCTTTGCGCAAGGGGCGCAAAGGCTATCAGC-GGCAATGCTGAGAAAA-ATGGAGGGTTTGTCCATGAGCAATCATGCGAAAGTCGTACCTGTACGACAATACGAACGTTTCCGCTTTGGTCGTTGGGAGCAGGTGCGTAAGCACCTTCGTTCCCTGCCACAGCGGTAATGGAT-G---AGTTTGGTGGTAGCTGT-ACT
49  ------------------------------------------------GCTTTGCGCAAGGGGCGCAAAGGCTATCAGCAGGCAATGCTGAGAAAATATGGAGGGTTCTTC-ATGAGAAATCATGAAAAAGTCGTACCTGTACGACAATACGAACGTTTCCGCTTTGGTCGTTGGGAACAGGTGCGTAAGCACCGCCGTTCCCTGCCTCGGCGGTAATGGAT-G---AGTTTGGTGGTAGCTGC-ACT
50  ------------------------------------------------GCTTTGCGCAAGGGGCGCAAAGGCTATCAGCAGGCAATGCTGAGAAAATATGGAGGGTTCTTCCATGAGAAATCATGAGAAAGTCGTACCTGTACGACAATACGAACGTTTCCGCTTTGGTCGTTGGGAGCAGGTGCGTAAGCACCGCCGTTCCCTGCCTCGGCGGTAATGGAT-G---AGTTTGGTGGTAGCTGC-ACT
```

**Fig. S1 | Nucleotide sequence alignment of *gssA* orthologs across species of the genus *Pseudomonas*.** The *gssA* sequence (top; sequence 1) was aligned with orthologous sequences from diverse *Pseudomonas* species. Sequence numbering corresponds to Table S1. The Shine-Dalgarno sequence is highlighted in light blue, the ATG start codon in green, and the TAA stop codon in red.

| | | | | **GssP variants** |
|---|---|---|---|---|
| 1 *P. aeruginosa* UCBPP-PA14 | 1 | MTDHGKVVLVRQYNRFRFGQWETVCMHMRSLPRR | 34 | **1** |
| 36 *P. aeruginosa* LYT4 | 1 | MTDHGKVVLVRQYNRFRFGQWETVCMHMRSLPRR | 34 | |
| 34 *P. mosselii* BS011 | 1 | MTDHGKVVLVRQYNRFRFGQWETVCMHMRSLPRR | 34 | |
| 37 *P. fluorescens* L321 | 1 | MTDHGKVVLVRQYNRFRFGQWETVCMHMRSLPHR | 34 | **2** |
| 38 *P. fluorescens* L111 | 1 | MTDHGKVVLVRQYNRFRFGQWETVCMHMRSLPHR | 34 | |
| 39 *P.* sp FDAARGOS_380 | 1 | MTDHGKVVLVRQYNRFRFGQWETVCMHMRSLPHR | 34 | |
| 40 *P. synxantha* R62808 | 1 | MTDHGKVVLVRQYNRFRFGQWETVCMHMRSLPHR | 34 | |
| 35 P. *chlororaphis* subsp. *aurantiaca* zm1 | 1 | MTDHGKVVLVRQYNRFRFGQWETVCMHMRSLPHR | 34 | |
| 43 *P. rhodesiae* FP69 | 1 | MNNHGKVVLVRQYNRFRFGQWETVCMHMRSLPRR | 34 | **3** |
| 41 *P. qingdaonensis* S1 | 1 | MTDHGKVVLVRQYNRFRLGQWEIVCTHMRSLPRR | 34 | **4** |
| 42 *P. fluorescens* PH.SM | 1 | MTDHGKVVLVRQYNRFRLGQWEIVCTHMRSLPRR | 34 | |
| 44 *P. syringae* pv. syringae B728a | 1 | MND-GKVVLVRQYDRFRFGQWETVCQHMRSLPRR | 33 | **5** |
| 45 *P. mendocina* NCTC10897 | 1 | MKD-GKVVLVRQYDRFRLGQWETVCQHMRSLPRR | 33 | **6** |
| 46 *P. fragi* D12 | 1 | MTSHAKVVPVRQYERFRFGRWESVCKHHRSLPQR | 34 | **7** |
| 49 *P. putida* GIMC5401:PPKH115 | 1 | MRNHEKVVPVRQYERFRFGRWEQVRKHRRSLPRR | 34 | **8** |
| 50 *P. syringae* pv. tagetis ICMP 4091 | 1 | MRNHEKVVPVRQYERFRFGRWEQVRKHRRSLPRR | 34 | |
| 47 *P. fuscovaginae* LMG 2158 | 1 | MRNHEKVVPVRQYERFRFGRWEQVRKHLRSLPRR | 34 | **9** |
| 48 *P. atacamensis* B21045 | 1 | MSNHAKVVPVRQYERFRFGRWEQVRKHLRSLPQR | 34 | **10** |
| Consensus | | `*::::***:****:***:*:**:*:.*:****:*` | | |

**Fig. S2 | Alignment of GssP variants across species of the genus *Pseudomonas*.** Amino acid sequence alignment of GssP (top; sequence 1) and 17 orthologs from diverse *Pseudomonas* species sharing 72-98% nucleotide sequence identity. Sequence numbering corresponds to Table S1. Residues are highlighted according to conservation status: teal, fully conserved; light blue, majority conserved; orange, variable. Residues absent from GssP but present in one or more orthologs are shown in red. Consensus symbols indicate conservation levels (*, fully conserved; :, majority conserved; blank, variable). The ten GssP variants are indicated on the right.

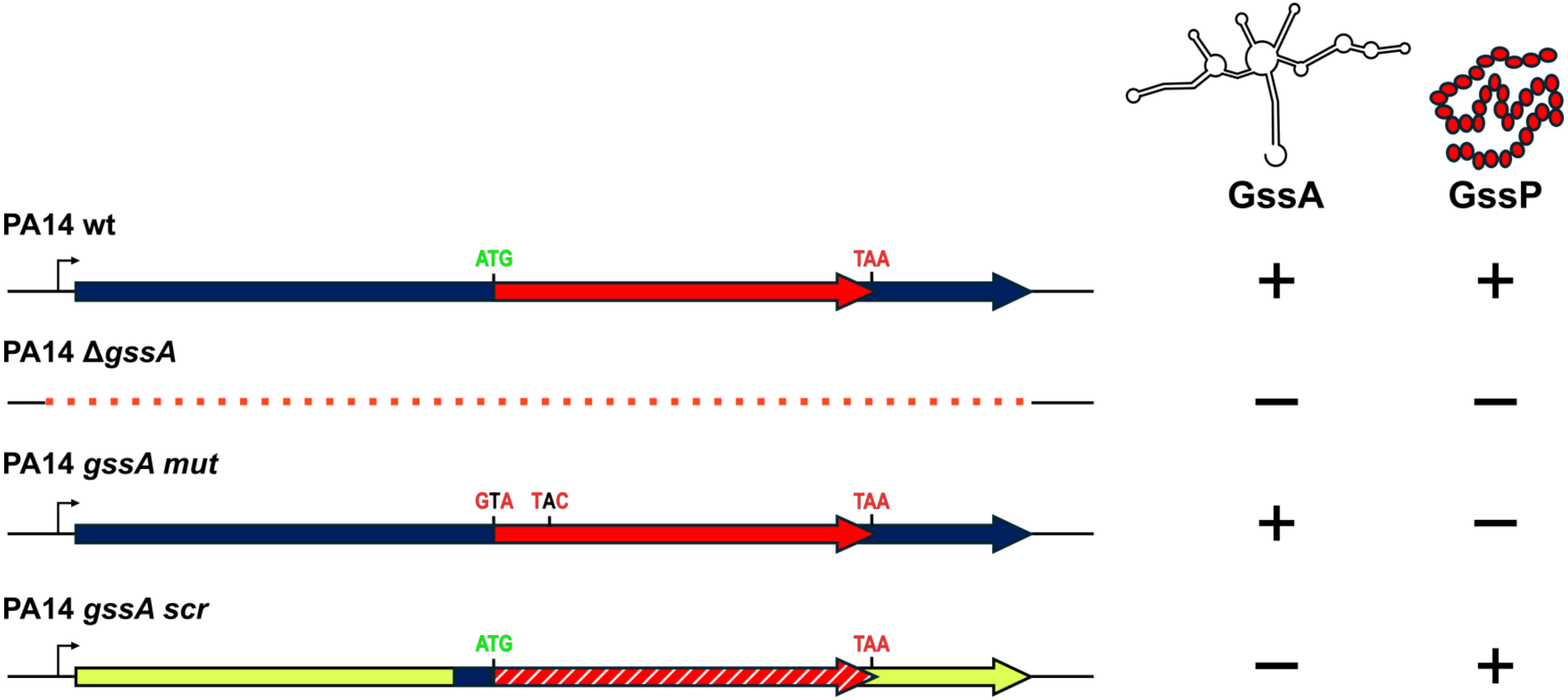


**Fig. S3 | Schematic representation of the distinct *gssA* alleles used in this study and their predicted gene products.** Left, organization of the *gssA* locus and corresponding engineered alleles. In PA14 wt, the *gssA* locus is shown as a blue arrow, with the embedded GssP coding sequence represented by a red arrow extending from the ATG start codon to the TAA stop codon. Aligned below are the corresponding mutant alleles: PA14 Δ*gssA*, carrying a complete deletion of the *gssA* locus; PA14 *gssA mut*, containing the ATG→GTA start-codon substitution together with the compensatory CAT→TAC mutation; and PA14 *gssA scr*, in which the 5′ and 3′ untranslated regions (UTRs) are scrambled (light green), and the GssP coding sequence is recoded (red hatched arrow). Right, predicted production of GssA and/or GssP from each *gssA* allele.

```
gssA     1   GCAGCTACCACCCAAGGGCTCTCCTTCCTGCCTGGCACTCATCTGCTCGCTTTGCACGTGGGGTGTAAAGGCTATCAGCGGCC 83
gssA scr 1   TAGATTCATGTTAACTCTGCGTGTCGCCGAGGAGGCGGGGGCTGCCCCCAACCGATTCACAAAATTGCCCGTCCACGGGCCAT 83

gssA     84  CGCTGAGATCAGATGGAGAATACGCCATGACCGATCATGGGAAAGTTGTCTTGGTTCGCCAGTACAACCGTTTCCGGTTTGGG 166
gssA scr 84  ATCTAGGCGTAGATGGAGAATACGCCATGACGGACCACGGCAAGGTAGTGCTTGTAAGGCAATATAATAGATTTAGATTCGGC 166

gssA     167 CAATGGGAAACCGTGTGCATGCACATGCGCTCCCTACCGCGCCGGTAATTGAACGTACCTAGGTGGTAGCTGCACTTCTTTTT 249
gssA scr 167 CAGTGGGAGACGGTCTGTATGCATATGAGAAGTCTTCCCAGAAGATAGGCATTGTCTTTTTCTCACACCTGCTTTTGTGTTCG 249
```

**Fig. S4 | Sequence alignment of *gssA* and *gssA scr*.** The 249-nucleotide *gssA* and *gssA scr* sequences are aligned to illustrate the design of the *gssA scr* allele, including scrambling of the 5′ and 3′ untranslated regions (UTRs) and recoding of the embedded *gssP* coding sequence. Nucleotides altered in *gssA scr* relative to *gssA* are shown in red. The Shine-Dalgarno sequence is highlighted in light blue, the ATG start codon in green, and the TAA stop codon in red.

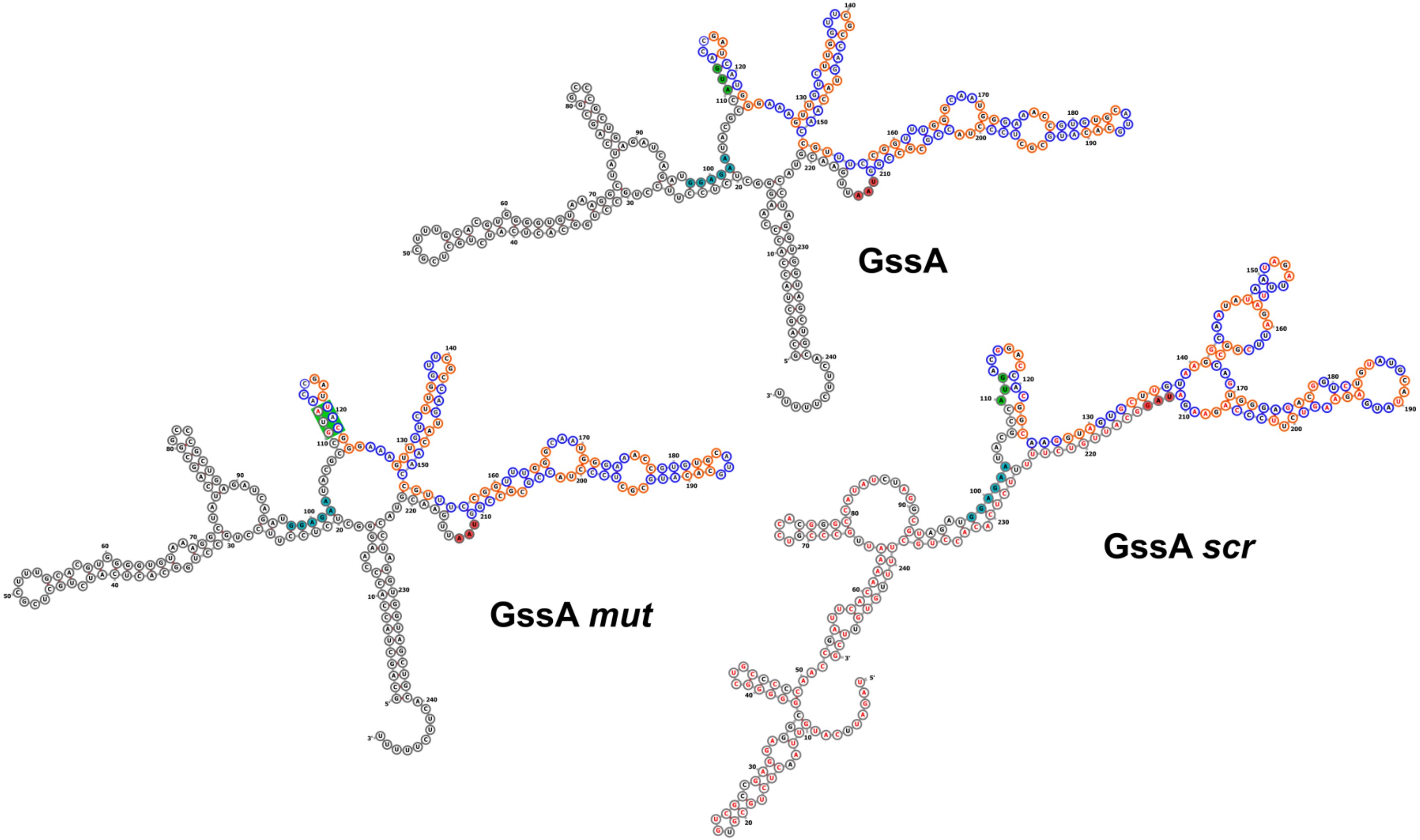


**Fig. S5 | Predicted secondary structures of GssA, GssA *mut*, and GssA *scr*.** Side-by-side comparison of the predicted secondary structures of GssA (Fig. 1A) and the corresponding GssA *mut* and GssA *scr* variants. The Shine-Dalgarno sequence (light blue), ATG start codon (green), and TAA stop codon (red) are highlighted. Nucleotides corresponding to the GssP coding sequence are grouped into codons and represented as triplets of blue and orange circles, whereas nucleotides within the 5′ and 3′ untranslated regions (UTRs) are shown in grey circles. Nucleotides altered in GssA *scr* relative to GssA are shown in red. The stem region encompassing the ATG start codon and mutated to generate GssA *mut* is highlighted in green.

**Table S2. Strains and plasmids**

| **Strains** | **Genotype/Description** | **Purpose in this study** | **Source** |
| --- | --- | --- | --- |
| *Escherichia coli* | | | |
| DH5α | $F^-$ ϕ80d*lacZ* ΔM15 Δ(*lacZYA-argF*)U169 *endA*1 *recA*1 *hsdR*17($rK^-$ $mK^+$) *glnV*44(*supE*44) $\lambda^-$ *thi*-1 *gyrA*96(NalR) *relA*1 *phoA* *deoR* *nupG* *purB*20 | Routine cloning procedures and triparental mating | (1) |
| TOP10 | $F^-$ *mcrA* Δ(*mrr-hsdRMS-mcrBC*) ϕ80*lacZ* ΔM15 Δ*lacX*74 *nupG* *recA*1 *araD*139 Δ(*ara-leu*)7697 *galE*15(*GalS*) *galK*16 *rpsL*(StrR) *endA*1 $\lambda^-$ | Routine cloning procedures | Invitrogen; ThermoFisher Scientific |
| CC118 λpir | Δ(*ara-leu*) *araD* Δ*lacX*74 *galE* *galK* *phoA*20 *thi*-1 *rpsE* *rpoB* *argE*(Am) *recA1* λpir lysogen | Propagation of pSEVA-derived suicide vectors and allelic exchange | (2) |
| *Pseudomonas aeruginosa* | | | |
| PA14 | UCBPP-PA14, wild type | Reference strain | (3) |
| PA14 Δ*gssA* | PA14 Δ*gssA*, markerless | Functional analysis of GssA | (4) |
| PA14 *gssA mut* | PA14 *gssA mut* (ATG→GTA; CAT→TAC), markerless | Chromosomal start-codon mutant (ATG→GTA) abolishing GssP translation; analysis of GssP-independent GssA functions | This study |
| PA14 *gssA scr* | PA14 *gssA scr* (scrambled sequence), markerless | Synonymous recoded allele preserving GssP sequence while disrupting GssA RNA sequence; dissection of RNA vs peptide functions | This study |
| PA14 Δ*hfq* | PA14 Δ*hfq*, markerless | Analysis of Hfq-dependent regulation | (5) |
| PAO1 Δ*pel* Δ*psl* (Δ*pp)* | PAO1 Δ*pelABCD* Δ*pslABCD*, markerless | Physiological c-di-GMP strain; biofilm matrix-deficient background | (6) |
| PAO1 Δ*pp* $yfiN^{ind}$ | PAO1 Δ*pelABCD* Δ*pslABCD::* $P_{BAD}$-$yfiN^{ind}$ (single copy chromosomal integration), $Tc^R$ | Elevated intracellular c-di-GMP levels; used to assess c-di-GMP-dependent GssP expression | (6) |
| PAO1 Δ*pp* $PA2133^{ind}$ | PAO1 Δ*pelABCD* Δ*pslABCD::* $P_{BAD}$- $PA2133^{ind}$ (single-copy chromosomal integration), $Tc^R$ | Reduced intracellular c-di-GMP levels; used to assess c-di-GMP-dependent GssP expression | (6) |
| **Plasmids** | **Relevant characteristics** | **Purpose in this study** | **Source** |
| pSEVA612S | I-SceI-compatible suicide vector, $Ap^R$ | Allelic exchange vector backbone | (7) |
| pSEVA-gssAmut | pSEVA612S derivative; carrying *gssA mut* allele, $Ap^R$ | Construction of PA14 *gssA mut* | This study |
| pSEVA-gssAscrambled | pSEVA612S derivative; carrying *gssA scr* allele, $Ap^R$ | Construction of PA14 *gssA scr* | This study |
| pSW-1 | oriRK2, *xylS*; Pm→I-SceI, $Gm^R$ | I-SceI-mediated counterselection during allelic exchange | (8) |
| pGM931 | Broad-host-range expression vector, pHERD20T derivative; *araC*/$P_{BAD}$ - tΩ, $Ap^R$ | Expression of GssA/GssP derivatives | (9 and 10) |
| pGM-gssA | pGM931 derivative; *gssA* under $P_{BAD}$, $Ap^R$ | Complementation and expression studies | This study |
| pGM-*gssA mut* | pGM931 derivative; *gssA mut* allele under $P_{BAD}$, $Ap^R$ | Expression of non-translatable allele | This study |
| pGM-*gssA scr* | pGM931 derivative; *gssA scr* allele under $P_{BAD}$, $Ap^R$ | Expression of recoded allele | This study |
| GssA::*HiBiT* | pGM931 derivative; *gssA-HiBiT* translational fusion under $P_{BAD}$, expressing HiBiT-tagged GssP; $Ap^R$ | Detection of GssP translation | This study |
| GssA *mut::HiBiT* | pGM931 derivative; *gssA mut-HiBiT* translational fusion under $P_{BAD}$, expressing non-translatable *gssA* allele; no GssP-HiBiT production, $Ap^R$ | Assessment of GssP-dependent HiBiT signal; GssP translation specificity | This study |

| | | | |
|---|---|---|---|
| pXG10-SF | sfGFP reporter plasmid; *lacZ*::sfGFP under $P_{LtetO-1}$, $Cm^R$ | Construction of translational reporter fusions | (11) |
| pXG10-GssA 15nt IF*::sfGFP* | pXG10-SF derivative; in-frame GssP–sfGFP translational fusion starting 15 nt upstream of the GssP start codon and containing the first 20 GssP codons, $P_{LtetO-1}$, $Cm^R$ | Construction of the in-frame GssP–sfGFP translational reporter | This study |
| pXG10-GssA 15nt OF*::sfGFP* | pXG10-SF derivative; out-of-frame GssP::sfGFP translational reporter including 15 nt upstream of the GssP start codon and 59 nt of the GssP coding sequence (corresponding to 19 codons plus 2 nt), $P_{LtetO-1}$, $Cm^R$ | Construction of the out-of-frame GssP::sfGFP translational reporter | This study |
| pXG10-*GssA::sfGFP* | pXG10-SF derivative; in-frame *GssA::sfGFP* translational fusion encompassing the full-length GssA 5'-UTR and the first 20 codons of GssP; $P_{LtetO-1}$, $Cm^R$ | Construction of the in-frame GssA::sfGFP translational reporter for the analysis of GssP translation mediated by the GssA 5' region | This study |
| pXG10-*ptxR::sfGFP* | pXG10-SF derivative; $P_{LtetO-1}$ →ptxR::sfGFP translational fusion, $Cm^R$ | Construction of the *ptxR::sfGFP* translational reporter | This study |
| pXG10-*pprB::sfGFP* | pXG10-SF derivative; $P_{LtetO-1}$ →*pprB::sfGFP* translational fusion, $Cm^R$ | Construction of the *pprB::sfGFP* translational reporter | This study |
| pBBR1-MCS5 | Broad-host-range shuttle vector, low-copy; REP, *lacZ* α, $Gm^R$ | Expression of reporter cassettes in *P. aeruginosa* | (12) |
| pBBR1-GssA 15nt IF*::sfGFP* | pBBR1-MCS5 and pXG10-GssA 15nt IF*::sfGFP* derivative; in-frame GssP–sfGFP translational fusion starting 15 nt upstream of the GssP start codon, $P_{LtetO-1}$ →GssA 15nt IF*::sfGFP,* $Gm^R$ | GFP assays in *P. aeruginosa;* measurement of GssP translation | This study |
| pBBR1-GssA 15nt OF*::sfGFP* | pBBR1-MCS5 and pXG10-GssA 15nt OF*::sfGFP* derivative; out-of-frame GssP::sfGFP translational reporter starting 15 nt upstream of the GssP start codon, $P_{LtetO-1}$ →GssA 15nt OF*::sfGFP,* $Gm^R$ | GFP assays in *P. aeruginosa;* out-of-frame reporter; translation specificity control | This study |
| pBBR1-*GssA::sfGFP* | pBBR1-MCS5 and pXG10-GssA::sfGFP derivative; in-frame translational fusion encompassing the full-length GssA 5'-UTR and the first 20 codons of GssP, $P_{LtetO-1}$ →GssA*::sfGFP,* $Gm^R$ | GFP assays in *P. aeruginosa;* analysis of translational regulation | This study |
| pBBR1-*ptxR::sfGFP* | pBBR1-MCS5 and pXG10-*ptxR::sfGFP* derivative; $P_{LtetO-1}$ →*ptxR::sfGFP* translational fusion, $Gm^R$ | Analysis of GssA-mediated regulation of PtxR and vice versa | This study |
| pBBR1-*pprB::sfGFP* | pBBR1-MCS5 and pXG10-*pprB::sfGFP* derivative; $P_{LtetO-1}$ →*pprB::sfGFP* translational fusion, $Gm^R$ | Analysis of GssA-mediated regulation of PprB and vice versa | This study |

**Table S3. Oligonucleotides**

| Oligo # | Oligo Name | Sequence (5' → 3') [a] | Utilization |
| --- | --- | --- | --- |
| 1 | TS1-gssA forward SacI for | CATgagctcAAATCCTTGGCAATGTTCCG | Amplification of the TS1 fragment for *gssA mut* construction |
| 2 | TS1-gssAmut_GTA-TAC_rev | CTTTCCCGTAATCGGTTACGGCGTA | Introduction of the GTA/TAC substitutions in *gssA* |
| 3 | TS2-gssAmut_GTA-TAC_for | TACGCCGTAACCGATTACGGGAAAG | Introduction of the GTA/TAC substitutions in *gssA* |
| 4 | TS2.3-gssA_rev(BamHI) | GTTTggatccACACTCAAGCCGCAGCTATT | Amplification of the TS2 fragment and SOE-PCR product for *gssA mut* and *scrambled* construction |
| 5 | TS1_SacI_gssAscrambled_for | ATATAGAGCTCCGGTTTAAGGATGTGTTCATC | Amplification of the TS1 fragment for *gssA scrambled* construction |
| 6 | TS1_gssAscrambled_rev | CGAAAGGAACGCTGATTATGGATCTAAGCGTGCTTG | Introduction of the scrambled *gssA* sequence |
| 7 | TS2_gssAscrambled_for | TAATCAGCGTTCCTTTCGATTTGCTTCCAACGCGCT | Introduction of the scrambled *gssA* sequence |
| 8 | NcoI_5'GssA_for | GAccatggGCAGCTACCACCCAAGG | Amplification and cloning of gssA-derived alleles into pGM931 |
| 9 | PstI_GssA 3'_rev | GAActgcagGGTAGCGAAGAAGGTCTAGAA | Amplification and cloning of gssA-derived alleles into pGM931 |
| 10 | gssAS_NcoI_for | TAGAccatggTAGATTCATGTTAACTCTGCGTGTC | Amplification of the *gssA-scrambled* sequence for cloning into pGM931 |
| 11 | gssAS_PstI_rev | ATGAActgcagTGGATCTAAGCGTGCTTGCC | Amplification of the *gssA-scrambled* sequence for cloning into pGM931 |
| 12 | ptxR_T1_-356ATG_NsiI_for | GTTTTatgcatTATTAATGTCGAATGGAATGAATGTGCCG | Amplification of the *ptxR* translational region for construction of the *ptxR::sfGFP* fusion |
| 13 | ptxR_+63ATG_NheI_rev | GTTTTgctagcGGCGACGAAGGCATACAAG | Amplification of the *ptxR* translational region for construction of the *ptxR::sfGFP* fusion |
| 14 | PLtetO1_ClaI_new_for | GTTTTatcgatCGTCTTCACCTCGAGTC | Amplification of the reporter cassette for transfer to pBBR1-MCS5 |
| 15 | sfGFP_TAA_XbaI_rev | TAGATGCCtctagaTTATTTGTAGAGCTC | Amplification of the reporter cassette for transfer to pBBR1-MCS5 |
| 16 | gssA_300UP_for | TCAGAACGCTAAGTGAGGG | Colony PCR and *gssA* locus verification |
| 17 | gssA_300DOWN_rev | CGAGATCAGCCTGAAGAACAG | Colony PCR and *gssA* locus verification |
| 18 | 15nt_SDspa12_NsiI_for | GTTTTargcatCCGCTGAGATCAGATGGAG | Construction of the 15-nt GssA*::sfGFP* translational reporters |
| 19 | IF_gfpSPA12_NheI_rev | GTTTtgctagcTTGCCCAAACCGGAAACGGT | Construction of the in-frame GssA*::sfGFP* translational fusion |
| 20 | OF_gfpSPA12_NheI_rev | GTTTtgctagcTGCCCAAACCGGAAACGGT | Construction of the out-of-frame GssA*::sfGFP* fusion |
| 21 | 5'SPA12_NsiI_for | GTTTTatgcatGCAGCTACCACCCAAGGGCT | Construction of the full-length 5'-UTR GssA*::sfGFP* translational reporters |
| 22 | -75ATG_pprB_NsiI_for | GTTTTatgcatAATACCATTCGGTATGGCTGC | Amplification of the *pprB* translational region for construction of the *pprB::sfGFP* fusion |
| 23 | +108ATG_pprB_NheI_rev | GTTTTgctagcTACGCAACGGTAGCCACT | Amplification of the *pprB* translational region for construction of the *pprB::sfGFP* fusion |

| | | | |
| --- | --- | --- | --- |
| 24 | qSpa12_for | CGTGGGGTGTAAAGGCTATCA | RT-qPCR quantification of *gssA* |
| 25 | qSpa12_rev | TTTCCCATTGCCCAAACCGG | RT-qPCR quantification of *gssA* |
| 26 | qHfq_for | AATACCCTGCGGAAAGAACG | RT-qPCR quantification of hfq |
| 27 | qHfq_rev | CGCGTGCTTGTAAACCATCT | RT-qPCR quantification of *hfq* |
| 28 | q16S_for | TGTCGTCAGCTCGTGTCGTGA | RT-qPCR amplification of 16S rRNA for normalization |
| 29 | q16S_rev | ATCCCCACCTTCCTCCGGT | RT-qPCR amplification of 16S rRNA for normalization |
| 30 | pHERD_f | ATCGCAACTCTCTACTGTTTCT | Amplification of the pHERD20T-derived backbone for plasmid sequencing |
| 31 | pHERD_r | TGCAAGGCGATTAAGTTGGGT | Amplification of the pHERD20T-derived backbone for plasmid sequencing |
| 32 | GssP-HiBit-for | GCTGGCGGCTGTTCAAGAAGATTAGCTAATTGAACGTACCTAGGTGGTAG | Construction of the GssP–HiBiT translational fusion |
| 33 | GssP-HiBit-rev | TTCTTGAACAGCCGCCAGCCGCTCACCCGGCGCGGTAGGGAGCG | Construction of the GssP–HiBiT translational fusion |
| 34 | 5'BIOTIN-SPA0012 | [BIO]CAATTACCGGCGCGGTAGG | Biotin-labelled probe for Northern blot detection of GssA |
| 35 | 5'BIOTIN-PA5SRNA01 | [BIO]GAGCTTGACGATGACCTACTCTCACATG | Biotin-labelled probe for Northern blot detection of 5S rRNA |

[a] Lowercase: sites for restriction enzymes
